# Exploiting Triazoles as Amide Mimetics to Improve VHL Engagement of Small-Molecule Ligands and PROTACs

**DOI:** 10.64898/2026.12.16.774631

**Authors:** Alex J. Hallatt, Judith Matute, Simon Krols, Alessandra Salerno, Aina Urbina, Michael Krummhaar, Rubén Prieto-Díaz, Xingui Liu, Gloria Shi, Nicole Mutter, Kevin D. Read, Dario Alessi, Alessio Ciulli

## Abstract

Von Hippel-Lindau (VHL) is an E3 ubiquitin ligase that regulates hypoxic signalling, through degradation of its native hypoxia-inducible factor (HIF) substrates. VHL is widely co-opted in targeted protein degradation, but existing peptidomimetic VHL ligands carry polar amide backbones that limit membrane permeability. We reasoned that incorporating 1,2,3-triazoles as *trans*-amide bioisosteres could circumvent these liabilities. We systematically designed, synthesised and evaluated a series of VHL ligands where a triazole moiety acts as a bioisostere for the N-terminal *tert-*leucine amide group. Triazole-containing compounds showed improved binding affinity and cellular target engagement, enhanced induction of HIF-1α transcriptional activity, and more favourable physicochemical properties than the benchmark ligand VH298. Co-crystal structures of seven triazole analogues confirmed that the VHL binding mode is conserved. We then incorporated the new triazole-containing VHL ligand into a LRRK2-directed PROTAC, rescuing the poor intracellular VHL engagement of the LRRK2 degrader XL01126, leading to potent and complete target degradation. Triazole incorporation in VHL ligands is synthetically facile, improves target engagement and is complementary to established VHL structure-activity relationships.

## Introduction

The von Hippel-Lindau protein (VHL) is a substrate recognition subunit of the multicomponent Cullin RING E3 ubiquitin ligase complex (CRL2^VHL^), in addition to the adaptor proteins Elongin B (EloB) and Elongin C (EloC), and RING-box protein 1 (Rbx1).^1,2^

VHL plays a key role in oxygen sensing and hypoxic response, where its most characterised substrates are the hypoxia-inducible factors (HIFs).^3^ HIFs are a class of transcription factors that induce the expression of genes only under low-oxygen (hypoxic) conditions (**Figure 1**). Of the HIF isoforms, HIF-1α is the most implicated in the acute hypoxic response and activates the expression of genes associated with anaerobic metabolism, glycolytic storage and tumour angiogenesis.^4,5^ Under normoxic conditions, HIF-1α is hydroxylated by iron-dependent prolyl hydroxylase domain (PHD) enzymes at specific proline residues (Pro402 and Pro564).^6,7^ Although HIFs are constitutively expressed, the hydroxylated forms are rapidly ubiquitinated by VHL and cleared by the proteasome so that the hypoxic response is suppressed under aerobic conditions.

**Figure 1:**
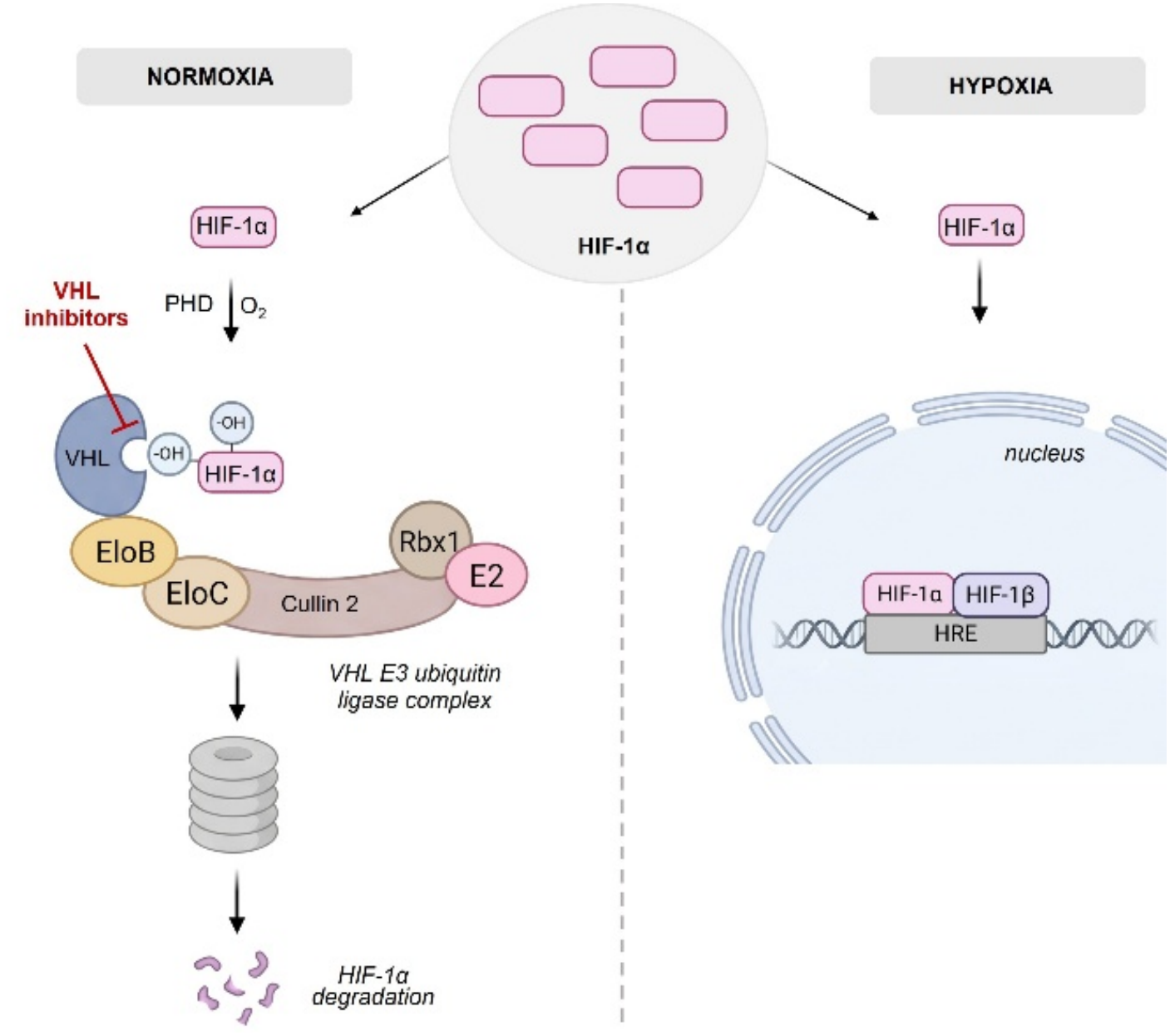
VHL is a master regulator of oxygen-sensing. HIF-1α is constitutively expressed, but under normoxic conditions is hydroxylated by PHDs and rapidly ubiquitinated by the CRL2^VHL^ complex which signals for its proteasomal degradation. Under hypoxic conditions, HIF-1α forms a complex with HIF-1β and leads to transcription of Hypoxic Response Elements (HREs). Created with Biorender.

The oxygen sensing mechanism requires VHL to distinguish between the hydroxylated and non-hydroxylated forms of HIF-1α, hence the VHL-HIF binding interface is centred on the hydroxyproline motif through a networking of hydrogen-bonding between VHL (Ser111 and His115) and the hydroxyl of HIF-1α (Hyp564).^8,9^ This naturally evolved recognition motif in VHL has resulted in a highly specific interaction that greatly favours the (*4R*)-hydroxyproline over the (*4S*)-epimer and non-hydroxylated forms.

The knowledge of this tightly controlled binding interface inspired the discovery of the first small-molecule ligands for VHL through a peptidomimetic approach.^10^ Various campaigns were undertaken to establish structure-activity relationships (SAR) around the Hyp core and to improve the potency of small-molecule ligands for VHL, which led to the discovery of **VH032** (**Figure 2A**), one of the archetypical VHL ligands.^11^

**Figure 2.**
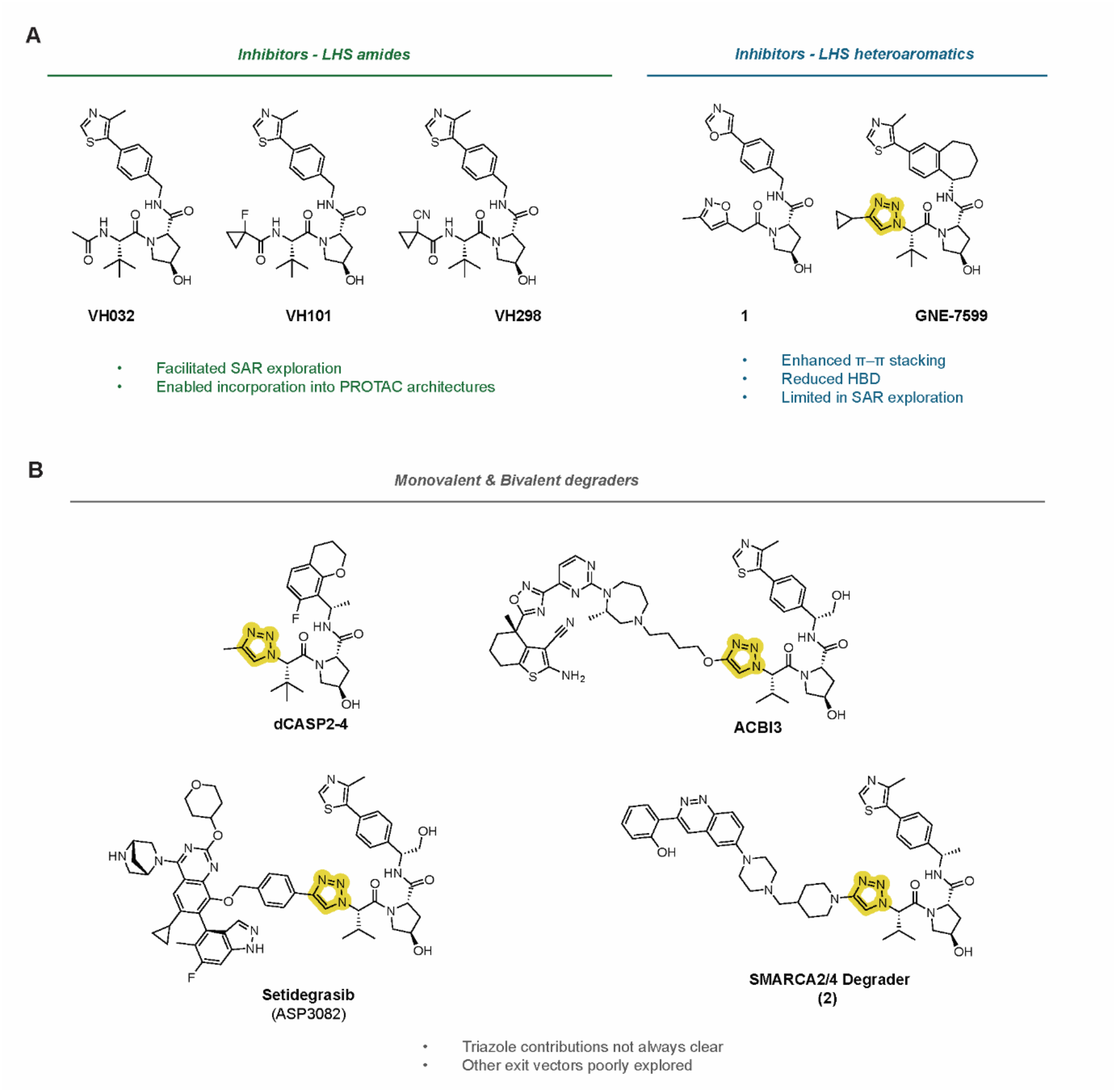
Existing VHL ligands, PROTACs and glue degraders. a) Chemical structures of established VHL inhibitors. b) Chemical structure of the triazole-containing VHL ligands leveraged as monovalent and bivalent degraders. The triazole moiety highlighted in yellow.

The left-hand side (LHS) capping amide group, also known as the *N*-terminal amide due to the peptidic nature of the ligands, is one of the key regions explored for structure optimisation. The acetamide group of **VH032** was subject to an extensive SAR campaign with various amide derivatives.^12^ The inclusion of constrained cyclopropyl amides in this position offered significant improvements to the cellular potency, further enhanced by the addition of electron-withdrawing groups at the α-position (**Figure 2A**). The compound bearing an α-fluoro substituent on the cyclopropyl amide, **VH101**, was the most potent of the series (K_D, ITC_ = 44 nM), followed by the α-cyano analogue, **VH298** (K_D, ITC_ = 90 nM) that was qualified as a *bona fide* cellular tool compound and chemical probe.^13^

Despite extensive optimisation, VHL ligands bearing an *N*-terminal amide have limitations due to its high desolvation penalty and adding an extra hydrogen-bond donor (HBD), which can limit permeability and oral bioavailability, and a high polar surface area that can limit blood-brain barrier (BBB) penetration.^14^

Five-membered heteroaromatics, such as isoxazoles and triazoles, are often employed as bioisosteres of amides in medicinal chemistry campaigns due to their similar shape and polarity yet markedly different physicochemical properties, such as reduced HBDs and higher metabolic stability.^15–18^ Indeed, the first reported small-molecule VHL inhibitor **1 (Figure 2A)** contained an isoxazole motif as a mimetic of the canonical Ala-Leu peptidic bond of HIF substrates.^10^ Initial analysis suggested that the isoxazole motif maintained the hydrogen bonding network around the Hyp core while also forming an additional π-stacking interaction with **Tyr112**. Subsequent work explored other electron-deficient aromatic rings at this position to try and strengthen the π-π interaction and increase compound lipophilicity. Despite these earlier efforts to incorporate heteroaromatics at the LHS position, the amide functionality has been widely adopted due to greater synthetic accessibility for SAR generation and PROTAC-like conjugation.

In recent years, heterocycles and 1,2,3-triazoles in particular, have reemerged in SAR campaigns and employed as isosteres of the LHS amide in VHL ligands.^19^ Between 2022 and 2023, Genentech filed several patents exploring a wide range of modifications around the VHL scaffold in conjunction with the triazole motif.^20–22^ This culminated in the discovery of **GNE7599 (Figure 2A)**, the most potent VHL binder to date.^23^

Despite the biological relevance as inhibitors, VHL ligands have been mainly coopted for targeted protein degradation (TPD) applications,^19,24,25^ with a more historical bias towards heterobifunctional degraders (PROTACs), and very recent efforts towards VHL-recruiting molecular glue degraders, including the caspase-2 degrader **dCASP2-4**.^26–28^ Additionally, several VHL-based PROTACs have been developed that contain 1,2,3-triazole motifs in the LHS position (**Figure 2B**), such as the pan-mutant KRAS degrader **ACBI3**,^29^ and the G12D-selective degrader **Setidegrasib** (ASP3082).^30^ Beyond KRAS, numerous triazole-containing compounds, such as **2**, were reported as dual SMARCA2/4 degraders in a patent by Foghorn Therapeutics.^31^

To date, VHL compounds bearing triazoles at the LHS are known to be potent degraders or inhibitors, but the vast majority of them come from patent literature and so their biological characterisation is often incomplete or undisclosed, and uses heterogeneous methods so direct comparison between sources is not possible. Even in the case of published SAR during the discovery of **GNE7599**,^23^ a disconnect remains between the ligands’ binding affinity, cellular target engagement, physicochemical properties, and downstream effects on innate VHL biology.

From a synthetic standpoint, the copper(I)-mediated alkyne-azide cycloaddition (CuAAC) reaction represents a widely used and versatile approach to 1,2,3-triazole synthesis. However, it relies on the availability of an azide coupling partner and requires transition-metal catalysis. These requirements can limit its synthetic applicability and compatibility, particularly in late-stage functionalisation and biologically relevant settings. Consequently, alternative approaches that bypass azide intermediates and employ readily available primary amines building blocks as coupling partners should be of considerable interest.

Herein, we report our efforts to bridge this knowledge gap by systematically exploring the incorporation of the 1,2,3-triazole motif as an amide isostere across a series of VHL ligands using late-stage triazole synthesis methodology alternative to CuAAC chemistry. We have synthesised and characterised ligand binding kinetics and pose, cellular potency, physicochemical properties and explored their incorporation into heterobifunctional PROTAC degraders.

## Results and Discussion

### Ligand design and synthesis

To systematically investigate triazole incorporation as isosteres of the LHS amide, we designed and synthesised a series of compounds bearing commonly reported substituents of known VHL ligands, alongside truncated representatives of common exit vectors in VHL-based PROTACs (**Figure 3**). The selection of these substituents was guided by the numerous cocrystal structures of ligand-bound VHL, as illustrated by the structure of **VH298** bound to the VHL:EloC:EloB (VCB) complex (**Figure 3A**, PDB: 5LLI).

**Figure 3.**
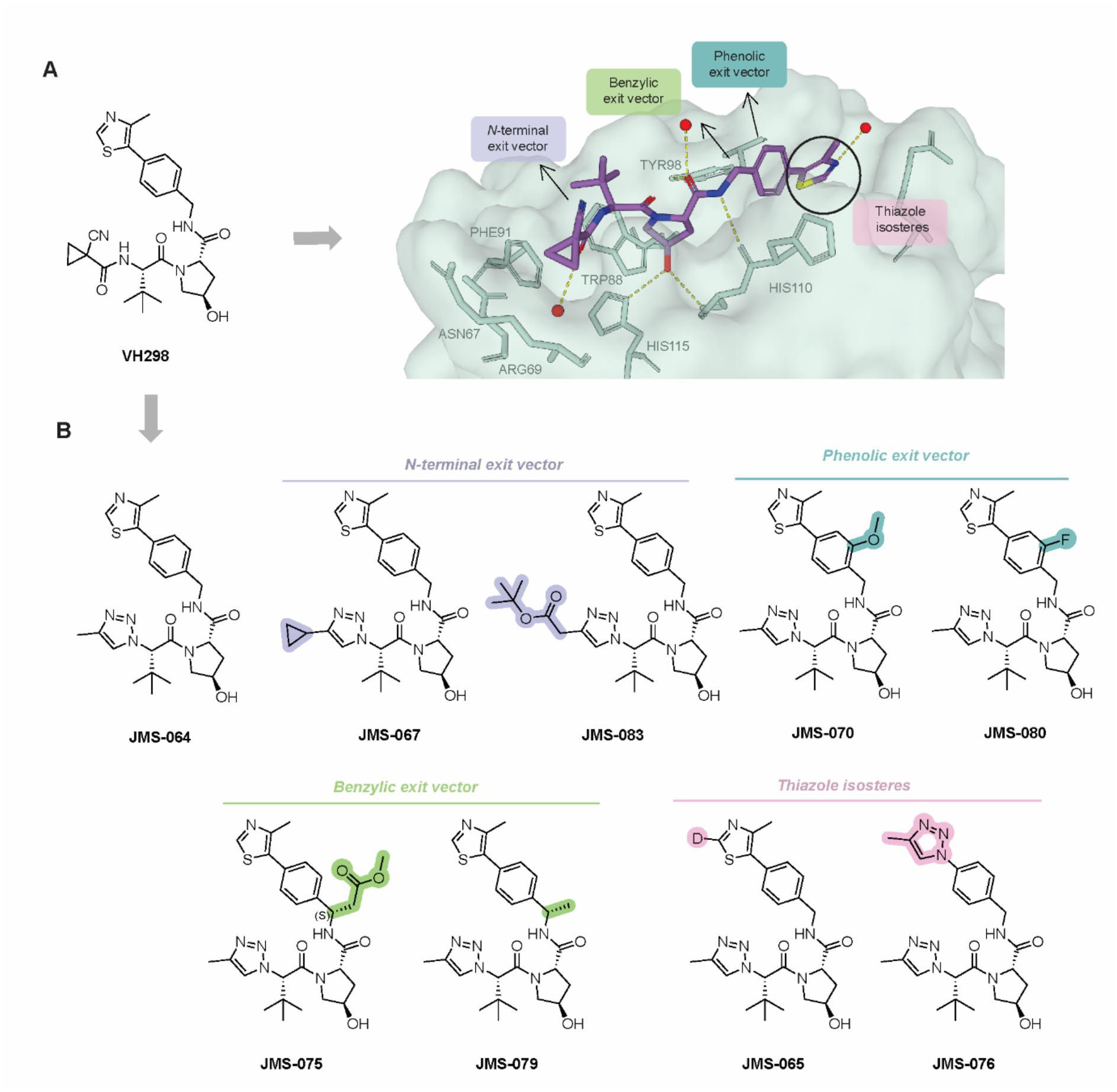
Rational design of triazole-containing VHL ligands. a) Chemical structure and binding mode of VH298 (PDB: 5LLI). b) Design strategies and chemical structures of triazole-containing VHL ligands incorporating different solvent-exposed exit vectors.

For the majority of the compounds, we chose to use the 4-methyl-1,2,3-triazole as a model system to compare against the corresponding amide **VH298**. We also included larger groups at the 4-position of the triazole such as cyclopropyl (**JMS-067**) and a methylene bearing a pendant *tert*-butyl ester (**JMS-083**), as a mimic of the *N*-terminal exit vector and to assess the feasibility of subsequent expansion (**Figure 3B**).

We considered if the orientation of the RHS phenyl ring would change upon triazole incorporation, so we designed two ortho-substituted compounds **JMS-080** and **JMS-070** (**Figure 3B**). Both the 2-fluoro and 2-methoxy substitutions are known to be well-tolerated modifications, with the second acting as a truncated mimic of the 2-phenolic exit vector used in VHL PROTACs.^32,33^

To investigate effects on the benzylic position, we envisioned compounds bearing a methyl group (**JMS-079**) and a methoxycarbonylmethyl (**JMS-075**) (**Figure 3B**). The benzylic methyl substituent is a modification widely utilised for its ability to enhance VHL binding,^34–36^ and the pendant methyl ester is typically an intermediate in the synthesis of the benzylic exit used in VHL PROTACs.^37–39^ The (*S*)-enantiomer is generally favoured at this position and so we retained and explored only one stereocentre for these compounds.

Lastly, as the RHS thiazole of **VH298** has been previously identified as a potential metabolic hotspot via aldehyde oxidase enzymes *in vivo*,^40,41^ we also explored isosteric replacement by deuteration of the 2-position (**JMS-065**) and a di-triazole compound (**JMS-076**) to potentially circumvent this metabolic liability (**Figure 3B**).

To deliver the series of triazole compounds, we envisaged a modular synthetic approach to enable late stage triazole installation onto preexisting VHL scaffolds. We adapted the original protocol by Clark *et al*.,^42^ and exploited a scalable metal-free and azide-free alternative to CuAAC. This generates 4-substituted 1,2,3-triazoles via 3-component coupling of α-ketoacetals (**3**) and tosyl hydrazide, involving the *in situ* formation of an α,α-dimethoxyhydrazone (**4**), followed by reaction with primary amines (**5**) (**Scheme 1**).^39^ Although the mechanism of the reaction is still not fully elucidated, the *in situ* formation of the α,α-dimethoxyhydrazone is critical for the reaction to occur – making it analogous to the Sakai method of triazole formation, which requires the formation of a reactive α,α-dichlorohydrazone intermediate.^43,44^ The use of α-ketoacetals in place of the α,α-dichloroketone is advantageous as it does not require isolation of the hydrazone intermediate and so is amenable to late-stage, one-pot installation of triazoles (**6**).

**Scheme 1:**
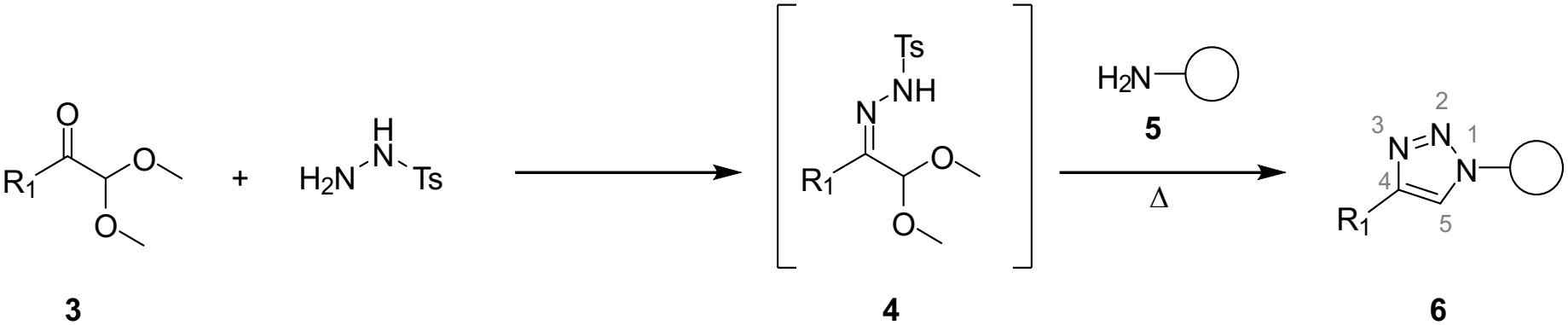
General synthetic route to 4-substituted 1,2,3-triazoles via direct synthesis of *N*-alkylated triazoles from primary amines, as published by Clark *et al*.^42^

By using this non-CuAAC method for triazole formation, we bypass the need for an alkyne and azide coupling partner, benefiting from a more streamlined one-step protocol that allowed us to transform the VHL primary amine (**7**) directly into the corresponding triazole ligands (**JMS-064 – JMS-083**). In addition to late-stage triazole incorporation, we were able to install the triazole motif on the Tle-Hyp dipeptide (**8**) to obtain (**9**), which was then amenable to amide coupling with benzylamine derivatives (**10**) to enable rapid exploration of the R-groups at the RHS region (R_2_, R_3_, R_4_) *via* a more convergent route.

**Scheme 2:**
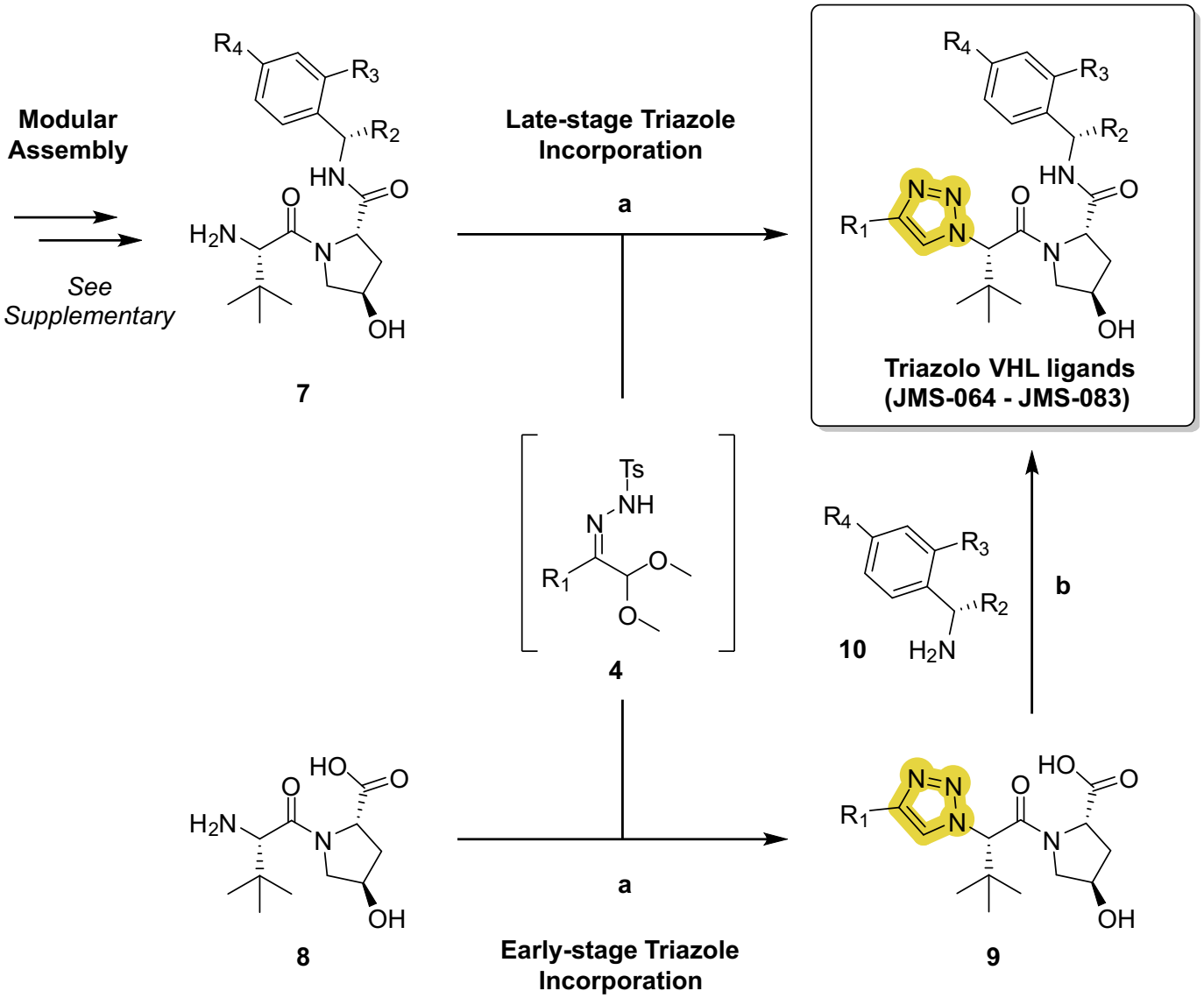
Synthesis of triazole VHL ligands. Reagents and conditions: a) α-ketoacetal (**3**), tosyl hydrazide, DCM, 5 min, r.t. *then* VHL amine (**7** or **8**), NEt_3_, DCM, 50°C, 16 h; c) benzylamine derivative (**10**), HATU, NEt_3_, DMF, r.t., 4 h.

### Ligand profiling using biophysical assays

To assess the binding affinities of the newly synthesised triazole VHL ligands (**JMS-064 – 083**), we employed two orthogonal techniques: competitive fluorescence polarisation (FP) and surface plasmon resonance (SPR) assays (**Table 1**). The former is a solution-based technique in which the binding of a ligand to the canonical HIF-1α binding site of VHL displaces a FAM-labelled HIF-1α peptide (‘JC9’) and leads to reduction in fluorescence polarisation.^13,45^ Pleasingly, we found that all triazole derivatives showed improved binding affinities compared to the benchmark VHL ligand, **VH298** (K_D_ = 93 nM). All compounds showed more than a 10-fold improvement in K_D_ value, with several compounds (**JMS-064**, **JMS-065** and **JMS-079**) exhibiting greater than a 50-fold improvement, except for the bis-triazole compound **JMS-076** (**Figure 4A**). We rationalised the loss of affinity of the latter due to the change in the positioning of the heteroatoms and methyl substituent in the RHS triazole compared to the original 4-methylthiazole in **VH298** and the rest of the **JMS** series. We envisage that to prevent a steric clash between the methyl substituent and Arg107, the triazole must orientate itself such that nitrogen atoms in the ring are not positioned to be hydrogen bond acceptors to Arg107. Notably, despite this unfavourable positioning of heteroatoms, **JMS-076** still has greater affinity for VHL than **VH298**, showing the magnitude of benefit of triazole incorporation at the LHS.

**Figure 4.**
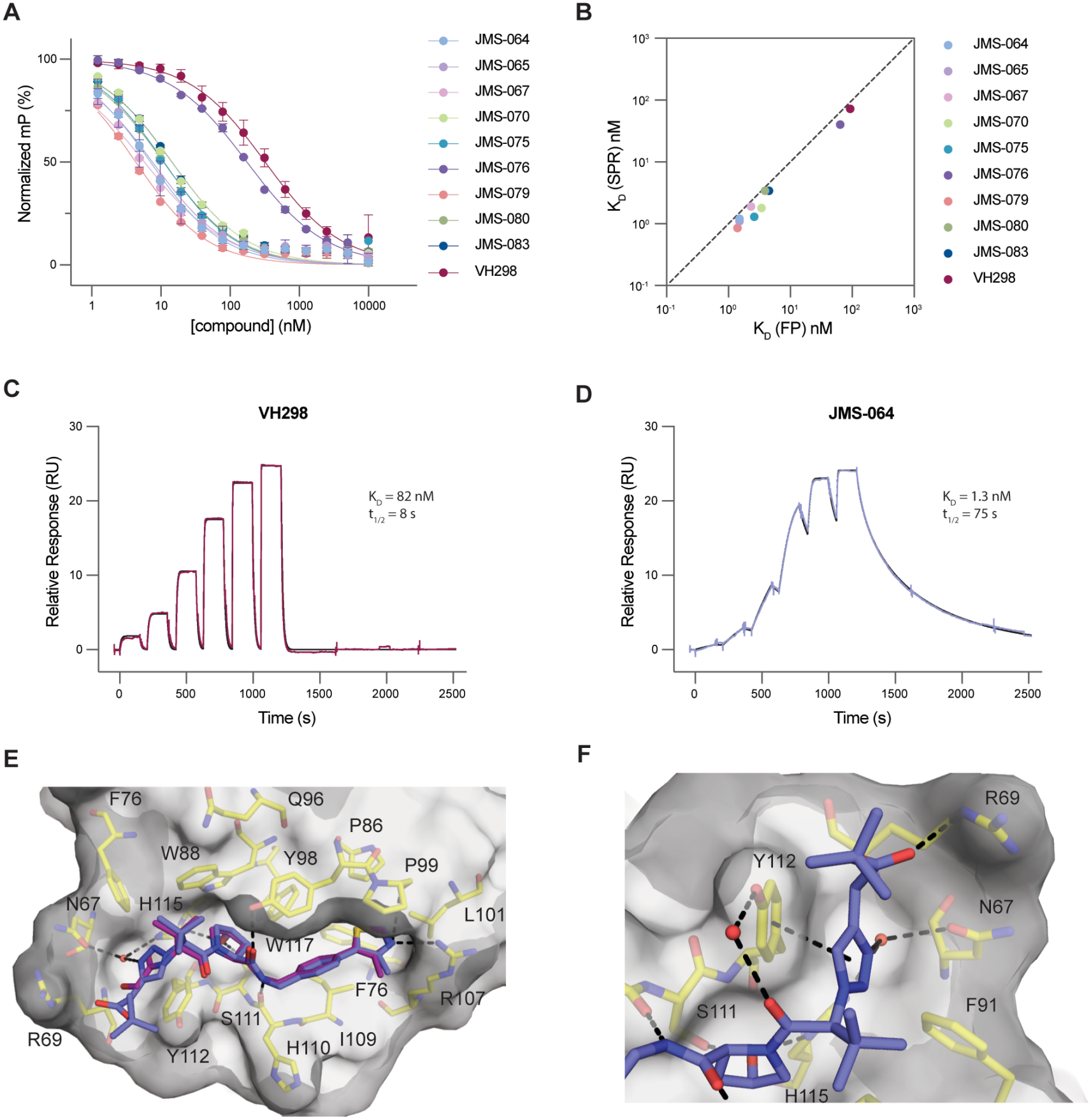
Triazole incorporation into VHL ligands yields potent binders while preserving the native binding mode. A) Fluorescence polarisation (FP) competitive-binding assays assessing the displacement of FAM-labelled HIF-derived peptide (‘JC9’) from VCB by increasing concentrations of the indicated compounds, with VH298 as a reference VCB ligand. Normalised mP (%) was plotted against ligand concentration (nM) and curves were fitted by non-linear regression to determine IC_50_ values. Data are presented as mean ± s.d. (n = 4 independent experiments). B) Correlation analysis of K_D_ values determined using orthogonal biophysical techniques. (C–D) Representative surface plasmon resonance (SPR) sensorgrams for the reference compound **VH298** and the **JMS-064** compound. E) Crystallographic structure of **JMS-083 (PDB: 51ZY)** bound to VHL and superposed **to VH298** (PDB: 5LLI), illustrating the conserved binding pose of the ligand. F) Alternative viewing angle of bound **JMS-083**, showing the key interactions involving the triazole motif at the LHS.

**Table 1.** K_D_ values determined by FP and SPR and binary complex half-life t_1/2_.

|  |  |  |  |  | **FP** | **SPR** |  |
| **Cpd** | **R<sub>1</sub>** | **R<sub>2</sub>** | **R<sub>3</sub>** | **R<sub>4</sub>** | **K<sub>D</sub> (nM)** | **K<sub>D</sub> (nM)** | **t<sub>1/2</sub> (s)** |
|---|---|---|---|---|---|---|---|
| **VH298** | - | - | - | - | 93 ± 14 | 72.1 ± 1.1 | 8.3 ± 1.1 |
| **JMS-064** | Me | H | H |  | 1.5 ± 0.6 | 1.2 ± 1.3 | 87.4 ± 1.2 |
| **JMS-065** | H | H | H |  | 1.5 ± 0.6 | 1.1 ± 1.1 | 79.0 ± 1.4 |
| **JMS-067** |  | H | H |  | 2.3 ± 0.8 | 1.9 ± 1.1 | 64.6 ± 1.2 |
| **JMS-070** | H | H | OMe |  | 3.4 ± 0.9 | 1.8 ± 1.0 | 53.8 ± 1.2 |
| **JMS-075** | H |  | H |  | 2.6 ± 0.4 | 1.3 ± 1.1 | 102.1 ± 1.2 |
| **JMS-076** | H | H | H |  | 64 ± 12 | 40.0 ± 1.1 | 13.8 ± 1.1 |
| **JMS-079** | H | Me | H |  | 1.4 ± 0.2 | 0.82 ± 1.36 | 180.5 ± 1.2 |
| **JMS-080** | H | H | F |  | 3.9 ± 1.1 | 3.4 ± 1.2 | 40.0 ± 1.3 |
| **JMS-083** |  | H | H |  | 4.5 ± 1.0 | 3.4 ± 1.1 | 49.7 ± 1.2 |

For the SPR assay, biotinylated VCB was immobilised onto a chip pre-coated with streptavidin. Solutions of VHL ligands were then eluted over the chip surface and binding leads to an increase in response units (RU) relative to the degree of occupancy. In addition to the binding affinity, SPR allows calculation of the rates of association (k_a_) and dissociation (k_d_), providing a deeper insight into the kinetics of ligand binding (**See Supplementary Table 3 and Figure S13**).^13,46^ K_D_ values calculated by SPR resulted in agreement with the values generated from the FP assay as shown by the correlation plot of dissociation constants (**Figure 4B**). Consistently, **JMS-064** (**Figure 4C**), **JMS-065** and **JMS-079** were the best-performing compounds (K_D_ = 1.2 nM, 1.1 nM and 0.82 nM, respectively) closely followed by the compound bearing a methyl ester at the benzylic position, **JMS-075** (K_D_ = 1.3 nM).

In terms of the protein-ligand complex half-life (t_1/2_) all compounds showed a substantial improvement (≥5-fold) in comparison to **VH298** (**Figure 4D**), apart from **JMS-076** that only showed a minor increase in t_1/2_ in agreement with its modest improvement in K_D_ value. Strikingly, and notwithstanding similar K_D_ values, **JMS-079** exhibited a significantly higher t_1/2_ (181 s) than other compounds such as **JMS-064** (t_1/2_ = 88 s) and **JMS-075** (t_1/2_ = 102 s).

Overall, triazole incorporation was consistently beneficial for improving binding affinity across a range of modifications to the VHL scaffold, including those substrates mimicking common exit vectors such as the aryl methoxy **JMS-070**, benzylic ester **JMS-075** and the *N*-terminal *tert*-butyl ester **JMS-083**.

To further rationalise the observed SAR structurally and to elucidate the binding mode of the triazole motif, we determined the crystal structures of seven of our best triazole ligands bound to VHL by co-soaking. Structures of **JMS-064**, **JMS-067**, **JMS-070**, **JMS-075**, **JMS-079**, **JMS-080**, and **JMS-083** were solved to 2.20-2.95 Å range of resolution (**Figure 4E** and **Figure S6 – S12**; data collection and refinement statistics in **Supplementary Table S2**). In each case, unbiased *F*o–*F*c omit electron density unambiguously identified the ligand bound at the canonical HIF-1α binding site on VHL (**Figure S6 – S12**).

All triazole ligands adopted the expected binding mode, and superposition of the structures revealed a strictly conserved pose across the series, with all core atoms superposing very well (**Figure 4E-F** for **JMS-083** as a representative one superposed over **VH298**). The hallmark hydrogen-bonding network at the Hyp core was fully preserved, and the side-chain hydroxyl of Tyr98 donating a hydrogen bond to the carbonyl of the RHS amide. Consistent with this, superposition with the amide matched pair **VH298** (PDB: 5LLI) showed that amide-to-triazole replacement caused no significant displacement of the Hyp core and of the RHS benzyl–methyl thiazole arm, confirming that the isosteric substitution is accommodated without perturbing the recognition motif (**Figure 4E**).

The key structural consequence of triazole incorporation was localised to the LHS. The 1,2,3-triazole ring of all ligands stacked against the phenol ring of Tyr112 in a parallel π–π arrangement, with a range of centroid–centroid distances of 3.8 – 4.1 Å across all seven bound structures (average of 3.9 Å), consistent with optimal aromatic stacking interaction geometry. This interaction is not available to the parent acetamide/cyclopropylamide series, in which the corresponding LHS capping group is non-aromatic, and the Tyr112 side chain does not substantially move between the two bound moieties. This provides a structural rationale for the uniform gain in affinity observed across the triazole series (**Table 1**). In addition, the triazole nitrogen atoms point towards the conserved water bound at the LHS, acting as an ideal bioisostere of the amide bond in that position. Therefore, the triazole achieves the same interactions at this LHS pocket while removing the hydrogen-bond donor of the *N*-terminal amide, with reduced desolvation cost, in agreement with the TPSA and the improved LLE values as described later (**Table 3**). We further identify appreciable variability for the side chain of Arg69 at the far LHS pocket, as documented previously,^12,13^ which adopted a range of conformations between bent and extended.

Beyond the LHS, changes across the whole binding interface were minimal, and all the key VHL side chains engaging with the ligand (Trp88, Tyr98, Pro99, Arg107, Trp117 and His115) were essentially superimposable in all structures, forming the known key interactions with the VHL ligands. This gives us confidence that triazole incorporation at the LHS will be complementary to previously established SAR around the rest of VHL ligand scaffold and that existing PROTAC conjugation vectors will remain compatible. Taken together, the structural data demonstrate that the 1,2,3-triazole is an excellent bioisostere of the *N*-terminal amide in this scaffold, preserving the entire recognition network while adding a favourable aromatic interaction with Tyr112.

### Triazole-containing VHL ligands show improved cell activity

To investigate whether the improved binding affinity would translate into a cellular context, we profiled the triazole ligands *via* a NanoBRET VHL target engagement assay in HEK293 cells in live-cell (**Figure 5A**) and permeabilised mode (**Figure S2A**).^47^

**Figure 5.**
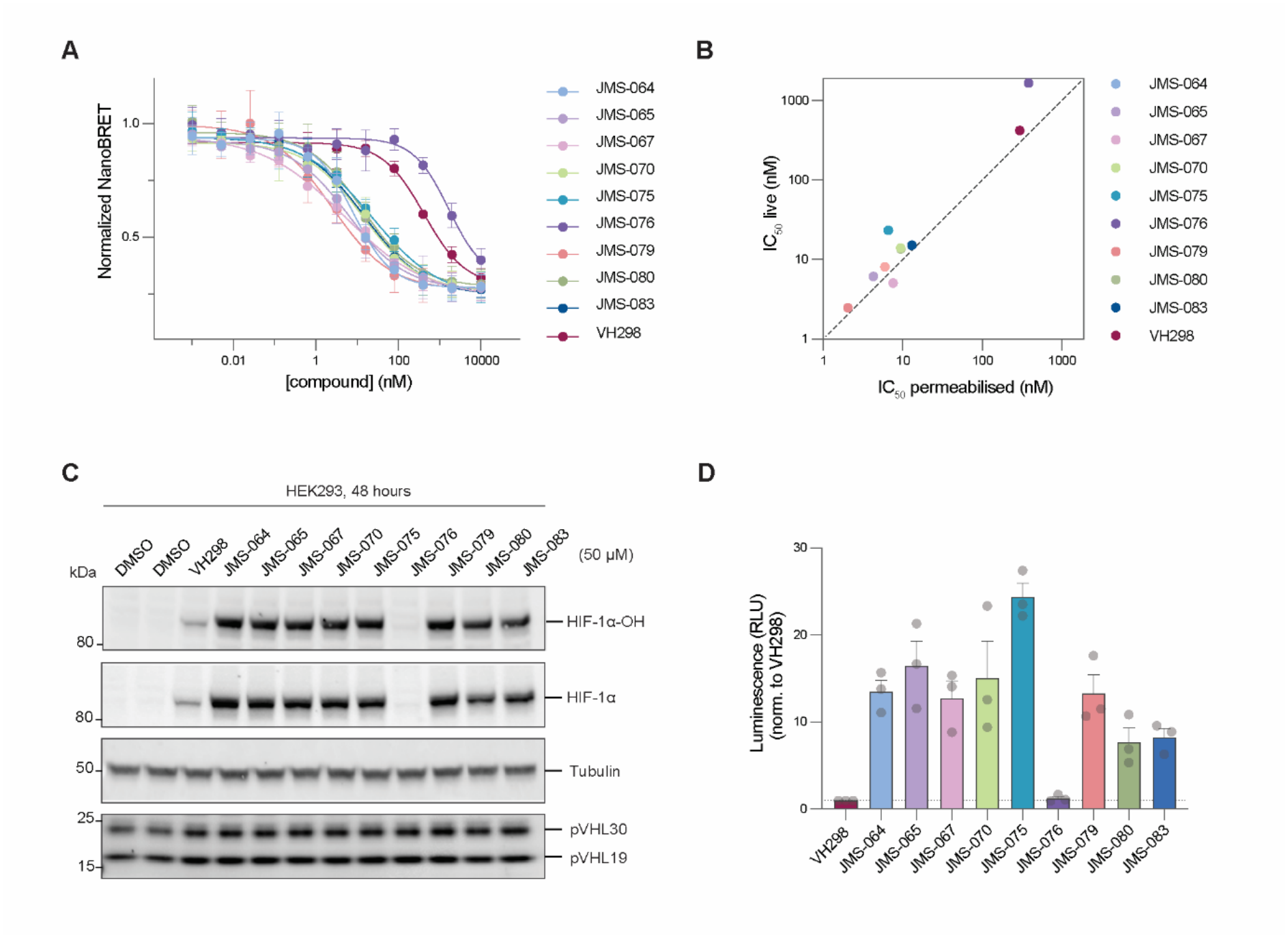
Triazole-containing VHL ligands exhibit potent inhibitory activity, enhanced cellular target engagement and promote HIF-α stabilisation and transcriptional activity compared with VH298. A) NanoBRET-based target engagement assay in live HEK293 cells transfected with VHL–NanoLuc. Cells were treated with increasing concentrations of the indicated compounds in the presence of VHL tracers (0.5 μM for permeabilised-cell assays and 1 μM for live-cell assays). Tracer fractional occupancy was plotted against compound concentration and fitted to determine inhibitory potency. Data are presented as mean ± SEM from three independent experiments. B) Comparison of IC₅₀ values obtained in live-cell and permeabilised-cell assays, expressed as the live-cell/permeabilised-cell IC₅₀ ratio. The diagonal line indicates RBA=1. C) Representative immunoblots showing HIF-1α stabilisation in HEK293 cells treated with 50 μM of the indicated VHL inhibitors for 2 h. D) HIF-responsive element (HRE)-luciferase reporter assay in HeLa cells stably expressing an HRE-luciferase reporter construct. Cells were treated with 50 μM of the indicated VHL inhibitors for 48 h to assess HIF-dependent transcriptional activity. Data are presented as mean ± SEM from three biological replicates.

The assay enables the ranking of compounds based on their intracellular availability through competitive probe displacement, providing a straightforward approach for prioritising compounds with favourable target engagement. In live-cell mode, the assay measures apparent cellular affinity in the presence of an intact plasma membrane, which can restrict compound access to its intracellular target. In contrast, permeabilised-cell mode removes this barrier, allowing the measurement of intrinsic target affinity. Highly permeable compounds should display similar potencies in both modes. The ratio of potencies between live-cell and permeabilised-cell modes can be defined as relative-binding affinity (RBA) value, which is normalised to the control **VH298** to give the availability index (AI). An AI value close to 1 indicates similar potency in both assay conditions, suggesting high intracellular availability similar and efficient cellular penetration.

In NanoBRET VHL target engagement assay, we were pleased to observe that all triazole compounds showed significant improvements (> 20-fold) in the cellular IC_50_ in both live and permeabilised cells, with the exception of **JMS-076,** which showed worse engagement in live cells than **VH298** (**Table 2**), in line with its reduced binding affinity. Similarly, **JMS-075** also had an availability index significantly greater than 1 (AI = 2.49), indicating reduced permeability likely due to the increased polar surface area associated with the pendant methyl ester group. The rest of the triazole VHL ligands had an availability index between 0.47 – 1.05 (**Figure 5B**), which resulted in a trend of cellular potencies reflective of the binding affinities as previously determined.

**Table 2:** Cellular VHL engagement and HIF stabilisation.

|  |  |  |  |  | **VHL<br>Target Engagement<sup>*a*</sup>** |  |  | **HIF-1α** |  |
| **Cpd** | **R<sub>1</sub>** | **R<sub>2</sub>** | **R<sub>3</sub>** | **R<sub>4</sub>** | **IC<sub>50</sub> Live (nM)** | **IC<sub>50</sub> Perm. (nM)** | **AI** | **Protein stabilisation<sup>*b*</sup>** | **Transcriptional activity<sup>*c*</sup>** |
|---|---|---|---|---|---|---|---|---|---|
| **VH298** | - | - | - | - | 423 ± 110 | 299 ± 210 | 1.00 | 1.00 | 1.00 |
| **JMS-064** | Me | H | H |  | 8.1 ± 1.7 | 6.0 ± 2.3 | 0.96 | 5.17 | 13.5 |
| **JMS-065** | H | H | H |  | 6.2 ± 1.77 | 4.3 ± 1.9 | 1.02 | 4.08 | 16.5 |
| **JMS-067** |  | H | H |  | 5.1 ± 1.3 | 7.6 ± 2.9 | 0.47 | 4.52 | 12.8 |
| **JMS-070** | H | H | OMe |  | 14.0 ± 4.3 | 9.4 ± 2.8 | 1.05 | 4.75 | 15.1 |
| **JMS-075** | H |  | H |  | 23.4 ± 8.7 | 6.6 ± 3.2 | 2.49 | 4.24 | 24.4 |
| **JMS-076** | H | H | H |  | 1670 ± 844 | 386 ± 175 | 3.06 | 0.12 | 1.2 |
| **JMS-079** | H | Me | H |  | 2.5 ± 0.89 | 2.0 ± 1.0 | 0.86 | 5.14 | 13.3 |
| **JMS-080** | H | H | F |  | 13.6 ± 4.6 | 9.5 ± 4.3 | 1.01 | 4.25 | 7.7 |
| **JMS-083** |  | H | H |  | 15.2 ± 2.5 | 13.1 ± 5.4 | 0.81 | 3.89 | 8.3 |

a) Tabulated data of IC<sub>50</sub> (live and permeabilised), and availability index (AI, calculated as AI = RBA<sub>ligands</sub> ÷ RBA<sub>VH298</sub>) b) HIF-1α stabilization levels were detected by western blotting after 2-hour treatment with 50 µM VHL inhibitors. Protein stabilisation is presented as HIF-1α/tubulin protein ratios, normalised to the levels observed with VH298 (=1). Values represent the mean of two biologically independent experiments. c) Transcriptional activity was assessed by measuring luminescence using an HRE-luciferase reporter assay following 48-hour treatment with 50 µM VHL inhibitors. Values were normalised to those obtained with VH298 (= 1). Values represent the mean of three biologically independent experiments

To see whether increased occupancy of VHL would lead to greater inhibition of activity and therefore greater stabilisation of HIF-1α, we performed immunoblotting in HEK293 cells after compound treatment (**Figure 5C** and **Table 2**). As anticipated, all mono-triazole ligands showed marked stabilisation of HIF-1α and its hydroxylated form, HIF-1α-OH. Seven out of the nine ligands stabilised HIF-1α levels by greater than 4-fold that of **VH298 (Figure S2)**, showing that the improved binding affinity of the triazoles has translated into greater functional inhibition of VHL. Notably, the immunoblots also revealed subtle increases in VHL levels following treatment, reflecting the well-documented ligand-mediated VHL stabilisation,^48^ so providing an additional indication of cellular target engagement.

As the stabilisation of HIF-1α is expected to promote its nuclear translocation, leading to the transcriptional activation of downstream target genes, we assessed the ability of the compounds to induce HIF-1α transcriptional activity using a luciferase reporter assay (**Figure 5D** and **Table 2**). The assay was performed in HeLa cells stably expressing a hypoxia response elements (HRE)-driven luciferase reporter.^13,49^ Quantification of HIF-1α transcriptional activity showed that treatment with compounds at 50 μM for 48 hours, with the exception of **JMS-076,** induced a 10- to 20-fold increase in luminescence, indicative of hypoxic induction by HRE-dependent luciferase activity. **JMS-075** displayed the strongest induction of HRE and was amongst the top stabilisers of HIF-1α protein levels, despite its decreased cellular availability in the VHL target engagement assay.

To exclude cytotoxicity as a potential confounding factor and given previous reports of cytotoxic effects associated with VHL ligands such as **VH101**,^12^ we also assessed cell viability following 48-hour compound treatment across a range of compound concentrations. No substantial reduction in cell viability was observed **(Figure S3**).

Overall, triazole incorporation delivered substantial improvements in cellular potency compared to **VH298**, without compromising membrane permeability or bearing undesirable cytotoxicity. This suggests that these newly developed VHL ligands may be more potent and valuable tool compounds for the investigation of VHL inhibition and its downstream functional effects.

### Ligand physicochemical properties and *in vitro* DMPK profiling

Next, we sought to investigate how triazole incorporation affects the drug-like properties of the molecules. To do this, we used a combination of 2D descriptors (such as hydrogen-bond acceptors (HBA) and donors (HBD)), *in silico* calculated properties (such as topological polar surface area, TPSA) as well as experimentally determined properties such as the chromLogD, microsomal clearance and membrane permeability (**Table 3**).

**Table 3:** Physicochemical and DMPK properties.

| **Cpd** | **HBA** | **HBD** | **TPSA (Å²)<sup>*a*</sup>** | **chromLogD<sub>7.4</sub>** | **LLE (SPR)** | **MLM Cl<sub>int</sub><br>(mL/min/g liver)<sup>*b*</sup>** | **MDCK P<sub>app</sub> (nm/s)<br>[%recovery]<sup>*c*</sup>** |
|---|---|---|---|---|---|---|---|
| **VH298** | 6 | 3 | 164 | 2.7 | 4.4 | 1.4 | 3.9 [66] |
| **JMS-064** | 6 | 2 | 142 | 2.4 | 6.5 | 3.5 | 4.7 [86] |
| **JMS-065** | 6 | 2 | 142 | 2.5 | 6.5 | 3.5 | 7.4 [86] |
| **JMS-067** | 6 | 2 | 141 | 2.7 | 6.0 | 13.9 | 4.6 [77] |
| **JMS-070** | 7 | 2 | 151 | 2.7 | 6.0 | 8.1 | 3.5 [78] |
| **JMS-075** | 8 | 2 | 168 | 2.7 | 6.2 | 1.8 | 4.5 [85] |
| **JMS-076** | 7 | 2 | 131 | 2.7 | 4.7 | 0.6 | 7.0 [81] |
| **JMS-079** | 6 | 2 | 141 | 2.8 | 6.3 | 1.9 | 6.4 [80] |
| **JMS-080** | 7 | 2 | 141 | 2.7 | 5.8 | 4.5 | 5.0 [78] |
| **JMS-083** | 8 | 2 | 168 | 3.3 | 5.2 | 48 | 4.3 [84] |

<sup>*a*</sup> calculated using StarDrop. <sup>*b*</sup> MLM = mouse liver microsomes. Initial scaling used microsomal protein yield of 48 mg/g liver. <sup>*c*</sup> MDCK = Madin-Darby canine kidney cell-line.

As designed, **JMS-064** and the entire series of compounds contain the same number of HBA as **VH298**, but one fewer HBD due to amide-to-triazole bioisosteric replacement, a modification that we reasoned would be beneficial for membrane permeability and other DMPK properties.^36^ The following discussion will primarily focus on the matched pair **VH298** and **JMS-064** to ensure a more reliable comparison, while the observations and conclusions are considered in the broader context of the entire compound series.

Relative to **VH298**, **JMS-064** exhibited a 20 Å² lower TPSA and decreased lipophilicity as represented by the 0.3 units decrease in chromLogD_7.4_. The reduced lipophilicity combined with an improved binary affinity results in a substantially higher lipophilic ligand efficiency^50^ (LLE, defined here as pK_D (SPR)_ – chromLogD_7.4_) for **JMS-064** compared to **VH298** (LLE = 6.5 and 4.4, respectively). Overall, the LLE values for all triazole compounds are higher than that of **VH298**, with analogues **JMS-064** and **JMS-065** showing the greatest improvement. Additional analogues (i.e., **JMS-067**, **JMS-083**) incorporating modifications directed towards the solvent-exposed region of the binding pocket were designed to facilitate further structural expansion. Accordingly, these modifications were not anticipated to introduce additional interactions with VHL residues and therefore exhibit a lower LLE.

Metabolic stability of the triazole compounds was evaluated by clearance in mouse liver microsomes (MLM). For the matched pair, clearance was roughly twice as high for **JMS-064** (3.5 mL/min/g liver) as observed for **VH298** (1.4 mL/min/g liver). Similarly, compounds bearing substitution on the phenyl ring (**JMS-070**, **JMS-080**) showed slightly increased clearance. Incorporation of the 4-cyclopropyl motif on the triazole (**JMS-067**) led to 4-fold increased clearance relative to the 4-methyl matched pair (**JMS-064**), and the pendant *tert*-butyl ester compound (**JMS-083**) exhibited >10-fold increased clearance in MLM. Conversely, compounds bearing benzylic substituents (**JMS-075**, **JMS-079**) showed decreased MLM clearance in support of previous studies which identified the benzylamide as a metabolic hotspot.^40,41^ We conclude that the incorporation of the triazole motif could generally decrease metabolic stability, while recognising that the contribution of individual substituents should be evaluated on a case-by-case basis. Across the series of compounds, MDCK membrane permeability appeared relatively unchanged (range: 3.5 – 7.4 nm/s) in agreement with the subtle changes in relative AI from the NanoBRET target engagement assay.

Overall, the use of 1,2,3-triazoles as bioisosteres of the *N*-terminal amide in VHL ligands leads to significantly improved binding affinity and cellular potency, without a severe compromise in the physicochemical properties of the ligands. Triazole incorporation reduced HBD and TPSA, maintained cellular permeability, with only slight increases in microsomal clearance.

### Exemplification of triazole incorporation in PROTAC design

VHL ligands are widely used in bifunctional degraders (PROTACs), we therefore next aimed to assess whether the triazole VHL ligands could lead to enhanced targeted protein degradation when incorporated into PROTACs. To this end, we synthesised an amide-to-triazole PROTAC matched pair of our previously disclosed degrader **XL01126**, enabling direct evaluation of the impact of triazole incorporation on degradation performance.

**XL01126** is a VHL-based PROTAC degrader of Leucine-Rich Repeat Kinase 2 (LRRK2), reported by Liu *et al.* in 2022 (**Figure 6A**).^51^ Despite being an effective degrader of LRRK2 (DC_50_ = 25 nM), **XL01126** was reported to have compromised binary affinity to VHL (K_D_ >2.3 µM) in part due to the modification of *tert*-leucine to penicillamine as the selected exit vector for the linker. Therefore, we reasoned that **XL01126** could offer an excellent case study to evaluate the effectiveness of triazole incorporation as a method to recoup VHL binding affinity and improve degradation potency.

**Figure 6:**
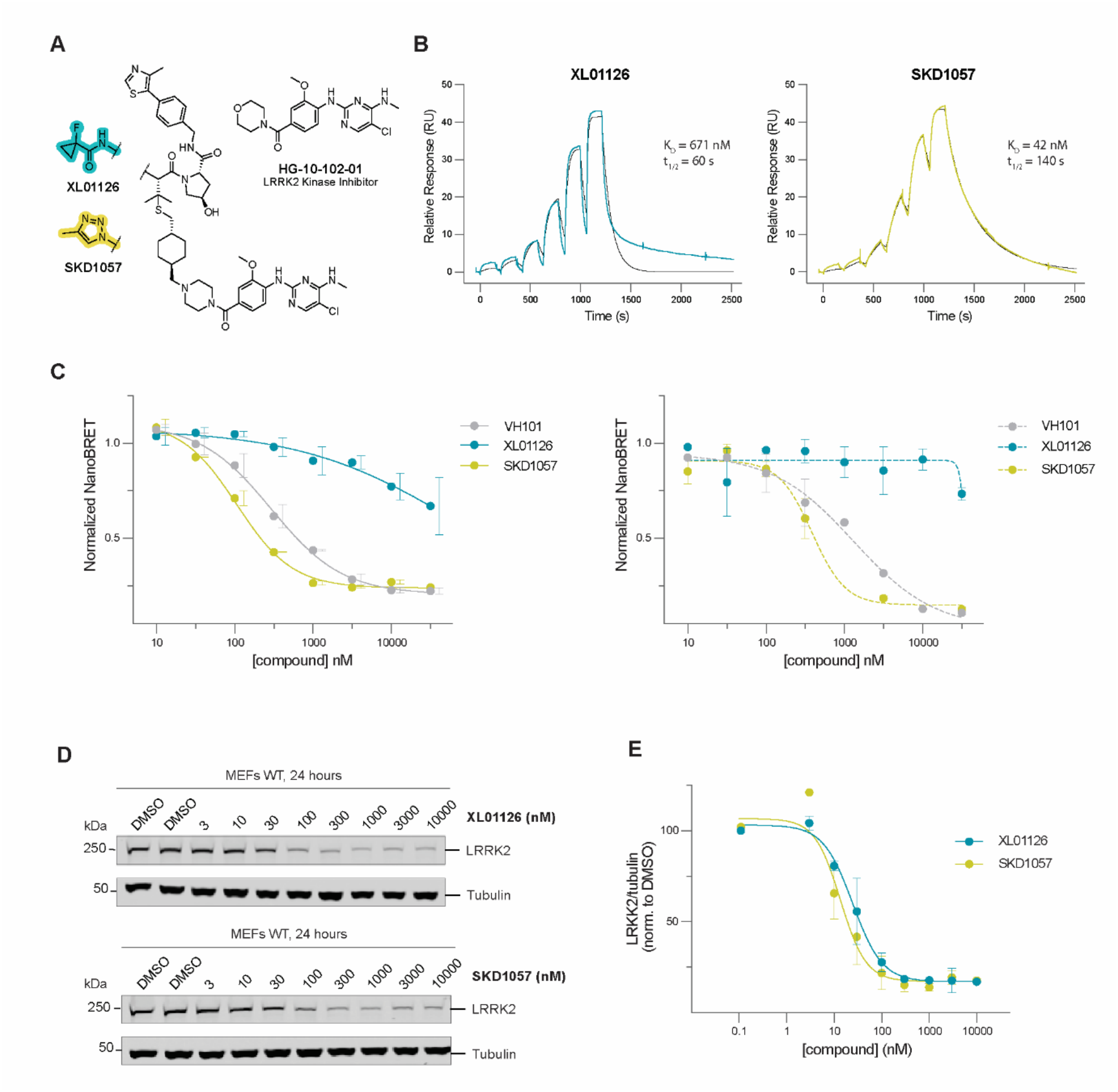
Triazole incorporation rescues the poor VHL engagement of the LRRK2 degrader, XL01126. A) Chemical structures of the established LRRK2 degrader **XL01126**, its triazole matched pair **SKD1057**, and the reference LRRK2 inhibitor **HG-10-102-01**. B) Representative surface plasmon resonance (SPR) sensorgrams for **XL01126** and **SKD1057**, with associated K_D_ and t_1/2_ values. C) NanoBRET-based target engagement assay in HEK293 cells transfected with VHL–NanoLuc in live (*left*) and permeabilized (*right*) mode. Cells were treated with increasing concentrations of the indicated compounds in the presence of VHL tracers (0.5 μM for permeabilised-cell assays and 1 μM for live-cell assays). Tracer fractional occupancy was plotted against compound concentration and fitted to determine inhibitory potency. Data are presented as mean ± SEM from two independent experiments. D) Representative Western blots showing dose-dependent degradation of LRRK2 by XL01126 (top) and SKD1057 (bottom) in wild type (WT) MEFs after 24h compound treatment. E) Quantification of total LRRK2 levels shown in panel D. The relative LRRK2 levels were obtained by quantifying the ratio of total LRRK2/tubulin, and were normalised to the DMSO-treated samples. Data were obtained from two biological independent experiments.

To assess this hypothesis, we synthesised **SKD1057,** an analogue bearing a 4-methyltriazole moiety instead of the fluorocyclopropyl in the LHS. To synthesise **SKD1057** we used a modified version of the synthetic route developed in the original **XL01126** publication (**Scheme 3**).^51^ Modular assembly of the *S*-Trityl penicillamine building block (**11**) was followed by triazole formation using our generalised one-step conditions (step a) to afford the 4-methyl triazole derivative (**12**). The increased steric bulk of the *S*-trityl group led to lower conversion to the corresponding triazole and a decreased isolated yield (33%). Changing the solvent to MeOH and increasing the reaction temperature to 140 °C (step b) led to an improved yield of (**12**) (71%). Subsequent trityl deprotection (step c) and thiol alkylation (step d) with the LRRK2 binder-linker conjugate (**13**) afforded **SKD1057**. This route provided further exemplification of the utility of this hydrazone-based triazole formation methodology, as previous attempts within our group to install triazoles at this position from the corresponding azide using CuAAC had proved unsuccessful.

With both **XL01126** and **SKD1057** in hand, we profiled the amide-to-triazole matched pairs through a series of orthogonal assays, monitoring affinity, target engagement and degradation. We first evaluated the VHL binary affinity of **XL01126** and **SKD1057** by SPR (**Figure 6B**) and FP (**Figure S4**). As expected, we observed that triazole incorporation had greatly improved VHL affinity as **SKD1057** showed a >10-fold improvement in K_D_ by SPR (**SKD1057**: 34.2 nM, **XL01126**: 562 nM). Similarly, the binary complex half-life (t_1/2_) had almost doubled from 75.4s for **XL01126** to 138.5s for **SKD1057**.

**Scheme 3.**
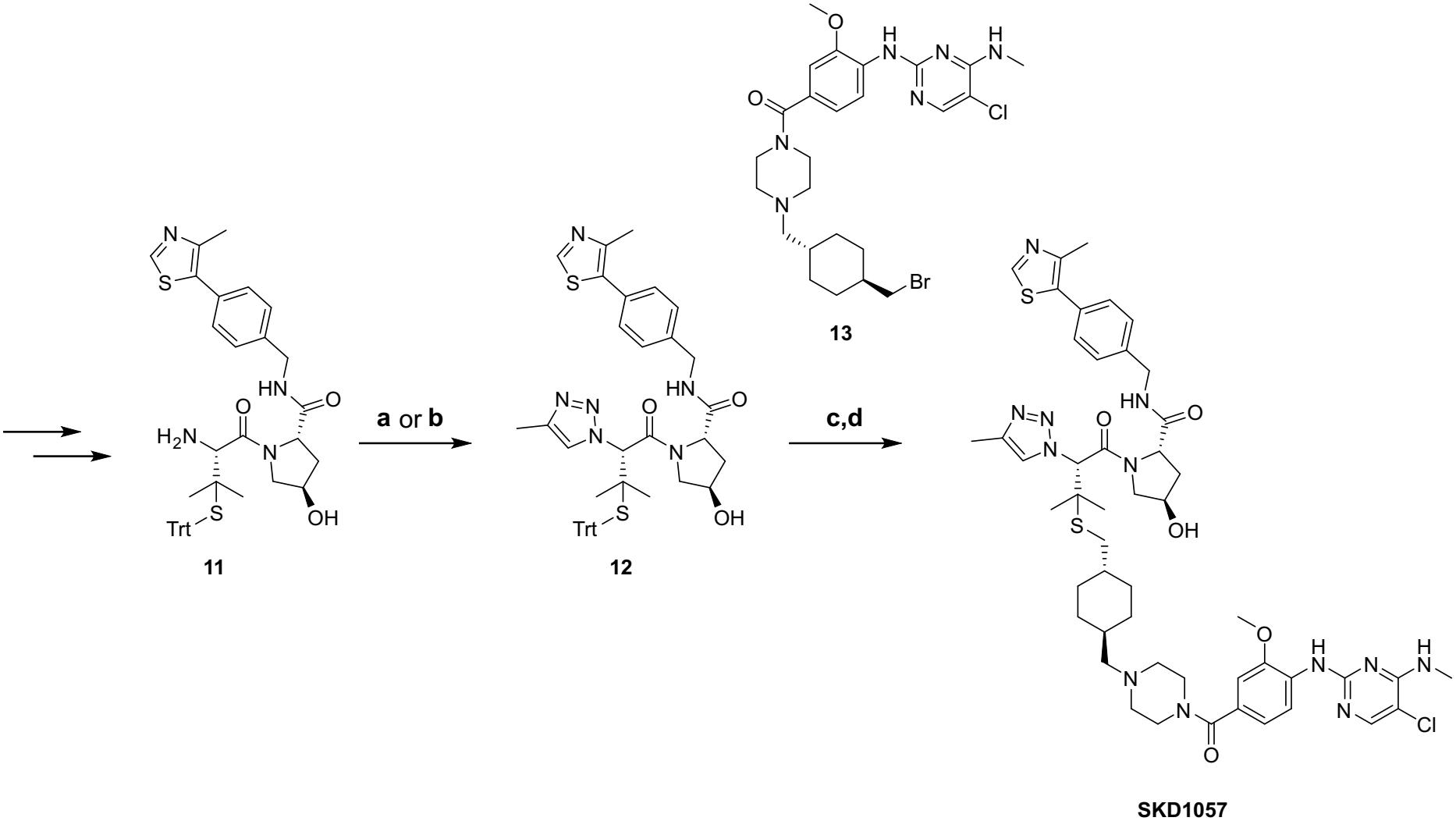
Synthesis of the triazole-containing PROTAC, SKD1057. Reagents and conditions: a) 1,1-dimethoxypropan-2-one, p-toluenesulfonyl hydrazide, TEA, DCM, 50 °C, 16 h, 33%; b) 1,1-dimethoxypropan-2-one, p-toluenesulfonyl hydrazide, TEA, MeOH, 140 °C, 7 min, 71%; c) Triisopropylsilane, TFA, DCM, r.t., 2 h, 67%; d) **13**, DBU, THF, 0 °C to r.t., 4 h, 23%.

Both compounds were then profiled by NanoBRET cellular target engagement looking at VHL and LRRK2 engagement in HEK293 cells (**Figure 6C** and **Figure S5**, respectively). **SKD1057** significantly outperformed **XL01126** in terms of VHL engagement in both live mode (IC_50_ = 106.5 nM vs >5000 nM, respectively) and permeabilised mode (IC_50_ = 387.5 nM vs >5000 nM, respectively). Despite the increased molecular weight associated with the bifunctional design, **SKD1057** outperformed the VHL ligand **VH101** by roughly 3-fold in both assay modes, while maintaining a similar availability index. This suggests that triazole incorporation substantially improved VHL engagement, with **SKD1057** retaining permeability comparable to the parent ligand. The permeability of **SKD1057** was also reflected in a cellular LRRK2 NanoBRET assay (**Figure S5**), where it showed improved cellular availability (AI = 0.3) compared to the parent LRRK2 inhibitor (AI = 1). **SKD1057** also displayed a 2-fold lower IC_50_ value in both live-cell and permeabilised modes relative to **XL01126** despite both compounds sharing the same linker and LRRK2 binder.

**Table 4:** Cellular VHL engagement and LRRK2 degradation.

|  | **VHL NanoBRET** |  |  | **LRRK2 Degradation<sup>*a*</sup>** |  |
| Cpd | IC<sub>50</sub> Live (nM) | IC<sub>50</sub> Perm. (nM) | AI | DC<sub>50</sub> (nM) | D<sub>max</sub> (%) |
|---|---|---|---|---|---|
| **VH101** | 292.5 ± 111.2 | 1315 ± 669 | 1 | - | - |
| **XL01126** | >5,000 | >5,000 | N/A | 24.5 ± 3.4 | 82.9 |
| **SKD1057** | 106.5 ± 29.4 | 387.5 ± 127 | 1.24 | 13.5 ± 2.5 | 82.8 |

<sup>a</sup> Degradation of total LRRK2 in WT MEFs after 24h compound treatment as determined by Western blot (see **Figure 6D-E**).

In summary, the poor VHL engagement of **XL01126** in cells, primarily reflecting poor binary binding affinity, can be successfully rescued with greater effect by triazole incorporation as evidenced by **SKD1057**. Additionally, we assessed that incorporation of the 4-methyltriazole motif led to no substantial changes in PROTAC physicochemical or DMPK properties, such as experimentally determined polar surface area (EPSA), aqueous solubility and clearance in hepatocytes (**Supplementary Table 1**).

We next wanted to see if the greatly improved affinity and cellular target engagement of the triazole would translate into more effective LRRK2 degradation. We thus performed a titration of **SKD1057** and **XL01126** in mouse embryonic fibroblasts (MEFs)^51^ and measured the total LRRK2 levels by Western blot (**Figure 6D** and **6E**). We observed about a 2-fold improvement in degradation potency for **SKD1057** compared to **XL01126** (DC_50_ = 13.5 nM and 24.5 nM, respectively). Considering that **SKD1057** had shown a >10-fold improvement in VHL engagement and a 2-fold improvement in LRRK2 engagement, the degradation potency of **SKD1057** improved by less than what would be expected based on the improvement in VHL engagement, suggesting other factors at play in the LRRK2 degradation mechanism. It is noteworthy that the binary affinity to VHL was significantly improved without the emergence of the Hook effect, where binary complexes become dominant at high compound concentrations, which had been reported as a problem for this series of compounds previously.^52^

Overall, we have shown that triazole incorporation can dramatically improve the binding affinity of VHL ligands at a monovalent ligand and heterobifunctional PROTAC levels. Although triazole-mediated improved binary binding affinity alone does not necessarily translate into enhanced proximity-induced pharmacology, it consistently contributes to improved cellular VHL engagement. Nevertheless, it is a valuable approach to optimising VHL ligand performance and provides a promising foundation for further investigation *in vivo*.

## Conclusions

We have systematically designed, synthesised and evaluated a new series of VHL ligands bearing 1,2,3-triazole motifs as isosteres of the canonical *N*-terminal amide. To do so, we had to develop an optimised non-CuAAC methodology for compound synthesis, to facilitate late-stage triazole incorporation on a variety of existing VHL scaffolds.

All but one of these triazole VHL ligands show >10-fold improvement in binding affinity to VHL, with three compounds (**JMS-064, JMS-065 and JMS-079**) clearly standing out. Structural elucidation confirmed the binding modes and that the newly installed triazole enhances protein binding by additional π-stacking interactions with Tyr112, while showing minimal overall changes within the VHL binding site. This suggests that triazole incorporation is complementary to any other previously known VHL ligand SAR.

The increased binding affinity translates into significant improvements in cellular target engagement, yielding potent VHL inhibitors and stabilisers of HIF-1α levels. Physicochemical properties were also assessed, with the triazoles displaying reduced lipophilicity and polar surface area compared to the amide, albeit with a slight increase in microsomal clearance. When incorporated in heterobifunctional architectures, triazole VHL ligands were also able to rescue poor VHL binding affinity and cellular engagement of the LRRK2 PROTAC, **XL01126**, leading to an improved degrader molecule.

Taken together, the installation of triazoles at the LHS position of the VHL scaffold offers the best combination of improved VHL engagement with the synthetic accessibility that other heterocycles at this position, such as isoxazole, cannot offer. Importantly, the ability of triazole incorporation to compensate for unfavourable modifications elsewhere within the VHL ligand provides new opportunities for ligand truncation and structural optimisation. This could enable the fine-tuning of DMPK properties while retaining strong VHL binding and effective cellular engagement, offering a promising strategy for the further development of optimised VHL ligands and PROTACs. As such, we propose triazole-based VHL ligands, such as **JMS-064**, as promising next-generation benchmark VHL ligands, offering substantial improvements over previously reported compounds.

## Experimental Section

### Chemistry

#### General Information

Reagents and starting materials that are commercially available were purchased from Apollo Scientific, Sigma Aldrich, Fluorochem, TCI and Enamine at reagent grade and were used as received. The reference compounds **VH298** and **IOX4** were purchased from MedChemExpress and had purity >99%. Anhydrous DCM, DMF, dioxane, MeOH, THF and toluene purchased from Thermo Scientific, were used for synthesis. Solvents for work-up, purification and preparative HPLC were HPLC grade. Thin layer chromatography (TLC) was performed on pre-coated alumina plates (Silica gel 60 F254, Merck) and visualised *via* UV light (UV 254 and/or 365 nm). Flash column chromatography was performed using a Teledyne Isco Combiflash Rf with prepacked Redisep Rf Normal phase disposable columns (230 – 400 mesh, 40 – 63 mm: SiliCycle) or RediSep Rf Reversed Phase C18 Columns. High-resolution mass spectrometry (HR-MS) was performed on a Bruker MicroTOF II focus ESI mass spectrometer connected in parallel to a Dionex Ultimate 3000 RSLC system with a diode array detector and a Waters XBridge C18 column (50 mm × 2.1 mm, 3.5 μm particle size). Samples were eluted with a 6 min gradient of 5–95% acetonitrile: water containing 0.1% formic acid at a flow rate of 0.6 mL/min. Liquid chromatography−mass spectrometry (LC-MS) was carried out on a Shimadzu HPLC/MS 2020 or LCMS 2050 UHPLC connected to a Shimadzu SPD-M40 photodiode array detector equipped with a Thermo Scientific Hypersil GOLD (50 mm x 2.1 mm, 1.9 μM particle size) column for acidic elutions and a Shim-Pack Scepter C18-120 (50 mm x 2.1 mm, 1.9 μM particle size) column for basic elutions. Samples were eluted with either a 3- or 5-min gradient of 5–95% acetonitrile: water containing 0.1% formic acid or 0.1% ammonium carbonate at a flow rate of 0.7 ml. Compound characterization using NMR was performed on a Bruker 500 Ultrashield spectrometer. The ^1^H NMR, ^13^C NMR, and ^19^F NMR reference solvents used are CDCl_3_-*d_1_* (δH = 7.26 ppm / δC = 77.16 ppm), CD_3_OD-*d_4_* (δH = 3.31 ppm / δC = 49.00 ppm), or DMSO-*d_6_* (δH = 2.50ppm / δC = 39.52 ppm). Signal patterns are described as singlet (s), doublet (d), triplet (t), quartet (q), quintet (quint.), multiplet (m), broad (br), or a combination of the listed splitting patterns. The coupling constants (*J*) are measured in hertz (Hz).

### General Procedures

#### General Procedure A – HATU-Promoted Amide Coupling

To a round bottom flask was added a carboxylic acid derivative (1 eq) and HATU (1.4 eq) and TEA (2.5 eq) stirred for 15 minutes at room temperature in MeCN (0.2 M). To the solution was added a primary amine derivative (1 eq) and TEA (2.5 eq). The reaction mixture was left stirring for 2-16 hr, until the reaction was complete by either TLC or LC-MS. The mixture was concentrated *in vacuo* and then resuspended in EtOAc and washed sequentially with citric acid, sat. aqueous NaHCO_3_, and water. The organic layer was passed through an Isolute^®^ phase separator and concentrated *in vacuo* to afford the crude product.

#### General Procedure B – Boc Deprotection

To a round bottom flask containing the Boc-protected amine (1 eq) in DCM (0.3 M) was added HCl (4 M in dioxane, 20 eq). The reaction was left stirring at room temperature for 2-5 hours. The reaction mixture was concentrated *in vacuo* and the crude product was resuspended in toluene (2 mL) and concentrated *in vacuo* once more to afford the desired product as a hydrochloride salt.

#### General Procedure C – Heck Coupling

To a round bottom flask was added aryl bromide derivative (1 eq), KOAc (2 eq), Pd(OAc)₂ (10 mol %), 4-methylthiazole (2 eq) in DMF (0.18 M). The reaction mixture was degassed by bubbling through N_2_ for 5 min and then the vessel was sealed, evacuated and purged with N_2_ three times. The mixture was heated at 90 ℃ for 4-6 hours under nitrogen conditions. The reaction mixture was diluted with EtOAc and filtered through Celite. The filtrate was washed with water and the organic layer was washed with a saturated aqueous solution of LiCl three times and concentrated *in vacuo* to afford the crude product.

#### General Procedure D – Triazole Formation

To a ketone derivative (1.2 eq) in a 2-5 mL microwave vial was added 4-methylbenzenesulfonohydrazide (1.2 eq) in DCM (0.14 M) and the mixture was stirred for 15 minutes at room temperature. To the colourless solution of the crude hydrazone intermediate was added the primary amine (1 eq) and TEA (1 eq), the vessel sealed and heated at 50 ℃ overnight. The crude mixture was concentrated *in vacuo* to afford the crude product.

### Compound Characterisation

#### Methyl (2*S*,4*R*)-1-((*S*)-2-((*tert*-butoxycarbonyl)amino)-3,3-dimethylbutanoyl)-4-hydroxypyrrolidine-2-carboxylate (14)

Compound **14** was synthesised according to General procedure A from (S)-2-((*tert*-butoxycarbonyl)amino)-3,3-dimethylbutanoic acid (64 mg, 0.275 mmol) and methyl (2*S*,4*R*)-4-hydroxypyrrolidine-2-carboxylate, hydrochloride (50 mg, 0.275 mmol). The crude product was purified by normal phase flash chromatography (silica, 0-100% EtOAc/Heptane) to afford the titled compound as a white solid (80 mg, 81%); R_f_ 0.25 (50% EtOAc/Heptane, KMnO4 stain); ^1^H NMR (500 MHz, CDCl_3_) δ 5.28 (d, *J* = 9.5 Hz, 1H), 4.67 (t, *J* = 8.6 Hz, 1H), 4.50 (d, *J* = 4.2 Hz, 1H), 4.18 (d, *J* = 9.5 Hz, 1H), 4.04 – 3.98 (m, 1H), 3.72 (s, 3H), 3.69 (dd, *J* = 11.3, 3.9 Hz, 2H), 2.38 – 2.30 (m, 1H), 2.06 – 1.93 (m, 2H), 1.40 (s, 9H), 1.02 (s, 9H); ^13^C NMR (126 MHz, CDCl_3_) δ 172.8, 171.3, 156.4, 80.1, 70.3, 58.8, 57.7, 56.4, 52.3, 37.7, 35.5, 28.5, 26.4; LC-MS (ES^+^) *m/z* [M+H] ^+^ 359.48.

#### (2S,4R)-1-((S)-2-((tert-butoxycarbonyl)amino)-3,3-dimethylbutanoyl)-4-hydroxypyrrolidine-2-carboxylic acid (15)

To a round bottom flask containing compound **14** (80 mg 0.223 mmol) in THF (1 mL) was added a solution of LiOH (28 mg, 0.667 mmol) in H_2_O (0.5 mL). The reaction was left stirring at room temperature for one hour. The reaction mixture was partitioned between Et_2_O and water. The aqueous layer was acidified to pH = 2 using 1M HCl_(aq)_ and extracted with EtOAc twice. The organic layer was dried over MgSO_4_ and concentrated *in vacuo* to afford the titled compound as a white solid (70 mg, 91%); R_f_ 0.2 – 0.3 (20% MeOH/DCM, KMnO4 stain); ^1^H NMR (500 MHz, *d_6_*-DMSO) δ 12.37 (br.s, 1H), 6.47 (d, *J* = 9.5 Hz, 1H), 5.18 (s, 1H), 4.32 (s, 1H), 4.26 (t, *J* = 8.4 Hz, 1H), 4.15 (d, *J* = 9.5 Hz, 1H), 3.64 (dd, *J* = 10.8, 4.2 Hz, 1H), 3.59 (d, *J* = 10.8 Hz, 1H), 2.14 – 2.06 (m, 1H), 1.88 (ddd, *J* = 13.2, 8.4, 4.2 Hz, 1H), 1.38 (s, 9H), 0.93 (s, 9H); LC-MS (ES^+^) *m/z* [M+H] ^+^ 345.0.

#### *tert*-butyl (4-(4-methylthiazol-5-yl) benzyl)carbamate (16)

Compound **16** was synthesised according to General procedure C, from tert-butyl (4-bromobenzyl)carbamate and 4-methylthiazole. The crude mixture was purified by normal phase flash chromatography (silica, 0-100% EtOAc/Heptane). The title compound was obtained as a yellow solid (90 mg, 85%); R_f_ 0.38 (5% MeOH/DCM); ^1^H NMR (500 MHz, CDCl_3_) δ 8.67 (s, 1H), 7.43 – 7.37 (m, 2H), 7.34 (d, *J* = 7.9 Hz, 2H), 4.93 (br s, 1H), 4.36 (d, *J* = 6.1 Hz, 2H), 2.52 (s, 3H), 1.47 (s, 9H). LC-MS (ES^+^) *m/z* [M+H] ^+^ 305.1.

#### (4-(4-methylthiazol-5-yl)phenyl)methanamine, hydrochloride salt (17)

Compound **17** was synthesised according to General procedure B from compound **16**. The crude product (90 mg, quant.) was used immediately in subsequent chemistries without further characterisation; R_f_ 0.3 (20% MeOH/DCM); LC-MS (ES^+^) *m/z* [M+H-NH_3_]^+^ 188.0.

#### *tert*-butyl((*S*)-1-((2*S*,4*R*)-4-hydroxy-2-((4-(4-methylthiazol-5-yl)benzyl)carbamoyl)pyrrolidin-1-yl)-3,3-dimethyl-1-oxobutan-2-yl)carbamate

**(18).** Compound **18** was prepared from compound **17** and compound **15** according to General procedure A. The crude product was purified by reverse phase flash chromatography (C18 silica, 10-100% MeCN/H_2_O + 0.1% ammonia) to afford the title compound as a white solid (29 mg, 94%); R_f_ 0.25 (5% MeOH/DCM); ^1^H NMR (500 MHz, CDCl_3_) δ 8.70 (s, 1H), 7.44 (t, *J* = 6.4 Hz, 1H), 7.37 – 7.29 (m, 4H), 5.23 (d, *J* = 9.1 Hz, 1H), 4.74 (t, *J* = 7.9 Hz, 1H), 4.55 (dd, *J* = 15.0, 6.4 Hz, 1H), 4.51 (s, 1H), 4.30 (dd, *J* = 15.0, 5.2 Hz, 1H), 4.16 (d, *J* = 9.1 Hz, 1H), 4.05 (d, *J* = 11.5 Hz, 1H), 3.59 (dd, *J* = 11.5, 3.7 Hz, 1H), 2.55 – 2.47 (m, 1H), 2.50 (s, 3H), 2.11 (dd, *J* = 13.4, 8.5 Hz, 1H), 1.39 (s, 9H), 0.91 (s, 9H); LC-MS (ES^+^) *m/z* [M+H] ^+^ 531.4.

#### (2*S*,4*R*)-1-((*S*)-2-amino-3,3-dimethylbutanoyl)-4-hydroxy-*N*-(4-(4-methylthiazol-5-yl)benzyl)pyrrolidine-2-carboxamide, hydrochloride salt (19)

Compound **19** was synthesised according to General procedure B from compound **18**. The crude product (30 mg, quant.) was used immediately in subsequent chemistries without further characterisation; R_f_ 0.16 – 0.30 (20% MeOH/DCM); ^1^H NMR (500 MHz, MeOD) δ 8.92 (s, 1H), 8.78 (t, *J* = 6.1 Hz, 1H), 7.50 – 7.39 (m, 4H), 4.67 (dd, *J* = 9.5, 7.5 Hz, 1H), 4.59 – 4.51 (m, 2H), 4.36 (dd, *J* = 15.5, 5.1 Hz, 1H), 4.06 (s, 1H), 3.82 (d, *J* = 11.2 Hz, 1H), 3.72 (dd, *J* = 11.2, 3.5 Hz, 1H’), 2.48 (s, 3H, 2.30 (ddt, *J* = 13.3, 7.6, 1.8 Hz, 1H’), 2.10 (ddd, *J* = 13.3, 9.5, 4.1 Hz, 1H), 1.13 (s, 9H); ^13^C NMR (126 MHz, MeOD) δ 174.0, 168.5, 153.0, 148.8, 140.3, 133.5, 131.4, 130.4, 128.9, 71.2, 61.0, 60.4, 58.0, 43.7, 39.1, 35.8, 26.6, 15.7; LC-MS (ES^+^) *m/z* [M+H] ^+^ 431.2.

#### (2S,4R)-1-((S)-3,3-dimethyl-2-(4-methyl-1H-1,2,3-triazol-1-yl)butanoyl)-4-hydroxy-N-(4-(4-methylthiazol-5-yl)benzyl)pyrrolidine-2-carboxamide (JMS-064)

Compound **JMS-064** was synthesised according to General procedure D from compound **19**. The crude product was purified by reverse phase flash chromatography (C18 silica, 10-100% MeCN/H_2_O + 0.1% ammonia). The product was re-purified by normal phase flash chromatography (silica, 0-10% MeOH/DCM) to afford a colourless oil. The compound was resuspended in a water/MeCN mixture and lyophilised overnight to afford the title compound as a white solid (16 mg, 40%); R_f_ 0.15 (10% MeOH/DCM); ^1^H NMR (500 MHz, CDCl_3_) δ 8.68 (s, 1H, 7.90 (s, 1H), 7.43 – 7.35 (m, 4H), 6.96 (t, *J* = 6.1 Hz, 1H), 5.49 (s, 1H), 4.62 – 4.54 (m, 3H), 4.44 (dd, *J* = 15.0, 5.6 Hz, 1H), 4.21 – 4.13 (m, 1H), 4.07 (d, *J* = 10.9 Hz, 1H), 3.77 (dd, *J* = 10.9, 3.9 Hz, 1H), 2.52 (s, 3H), 2.43 (ddd, *J* = 13.0, 7.8, 4.9 Hz, 1H), 2.29 (s, 3H), 2.13 (ddt, *J* = 13.0, 8.1, 2.0 Hz, 1H), 1.01 (s, 9H); ^13^C NMR (126 MHz, CDCl_3_) δ 171.0, 167.6, 150.5, 148.7, 142.7, 138.1, 131.7, 131.2, 129.7, 128.2, 122.5, 70.0, 68.6, 59.6, 57.2, 43.5, 36.9, 36.6, 26.9, 16.2, 10.9; LC-MS (ES^+^) *m/z* [M+H]^+^ 497.3; HRMS (*m/z*): [M+H]^+^ calculated for C_25_H_33_N_6_O_3_S^+^, 497.2329; Found: 497.2339.

#### (2S,4R)-1-((S)-3,3-dimethyl-2-(4-methyl-1H-1,2,3-triazol-1-yl)butanoyl)-4-hydroxy-N-(4-(4-methylthiazol-5-yl-2-d)benzyl)pyrrolidine-2-carboxamide (JMS-065). JMS-065

was synthesised according to General procedure D from compound **19** in deuterated methanol (0.5 mL). The crude mixture was purified by reverse phase flash chromatography (C18 silica, 10-100% MeCN/H_2_O + 0.1% ammonia). The product was re-purified by normal phase flash chromatography (silica, 0-10% MeOH/DCM) to afford a colourless oil. The compound was resuspended in a water/MeCN mixture and lyophilised overnight to afford the title compound as a white solid (9 mg, 26%); R_f_ 0.15 (10% MeOH/DCM); ^1^H NMR (500 MHz, CDCl_3_) δ 7.90 (d, *J* = 0.8 Hz, 1H), 7.43 – 7.34 (m, 4H), 6.91 (t, *J* = 6.0 Hz, 1H), 5.48 (s, 1H), 4.63 – 4.54 (m, 3H), 4.44 (dd, *J* = 15.0, 5.6 Hz, 1H), 4.04 (dt, *J* = 11.1, 1.9 Hz, 1H), 3.83 (s, 1H), 3.78 (dd, *J* = 10.8, 4.0 Hz, 1H), 2.53 (s, 3H), 2.45 (ddd, *J* = 12.9, 7.8, 4.8 Hz, 1H), 2.30 (d, *J* = 0.8 Hz, 3H), 2.18 – 2.08 (m, 1H), 1.01 (s, 9H); ^13^C NMR (126 MHz, CDCl_3_) δ 171.0, 167.6, 148.7, 142.8, 138.1, 131.6, 131.3, 129.7, 128.2, 122.5, 70.1, 68.6, 59.6, 57.2, 43.5, 36.9, 36.6, 26.9, 16.2, 10.9, ^13^C-^2^H not observed due to broadening effect of deuterium; LC-MS (ES^+^) *m/z* [M+H] ^+^498.3; HRMS (*m/z*): [M+H] ^+^ calculated for C_25_H_32_DN_6_O_3_S^+^, 498.2392; Found: 498.2402.

#### 2,2-diethoxy-N-methoxy-N-methylacetamide (20)

To a solution of ethyl diethoxyacetate (10.0 mL, 57.8 mmol) in ethanol (50 mL) was added a solution of sodium hydroxide (4.62 g, 116 mmol) in water (115 mL) and the reaction mixture stirred for 2 h. The reaction mixture was concentrated to dryness *in vacuo*, resuspended in MeCN (20 mL) and then filtered. The filtrate was concentrated *in vacuo* to afford the crude carboxylate product as a sodium salt (9.8 g, quant.). To a solution of the crude sodium carboxylate (9.8 g, 57.6 mmol) in MeCN (20mL) and water (40 mL) was added was added *N*-methoxymethanamine hydrochloride (5.73 g, 57.6 mmol), EDC·HCl (11.0 g, 57.6 mmol), 4-methylmorpholine (7.0 mL, 63.4 mmol) and the mixture stirred at r.t. for 1 h. The reaction mixture was diluted with EtOAc (200 mL) and washed with water (200 mL). The aqueous layer was extracted two times with EtOAc (100 mL) and the combined organic layers were dried over MgSO_4_ and concentrated *in vacuo*. The product was purified by normal phase flash chromatography (silica, 50% EtOAc/Heptane) to afford the title compound as a colourless oil (5.00 g, 45% over two steps); R_f_ 0.35 (50% EtOAc/Heptane, KMnO_4_ stain); ^1^H NMR (500 MHz, CDCl_3_) δ 5.33 (s, 1H), 3.74 (s, 3H), 3.78 – 3.67 (m, 2H), 3.68 – 3.62 (m, 2H), 3.20 (s, 3H), 1.24 (t, *J* = 7.1 Hz, 6H); ^13^C NMR (126 MHz, CDCl_3_) δ 168.3, 95.1, 62.0, 61.8, 32.3, 15.3.

#### 1-cyclopropyl-2,2-diethoxyethan-1-one (21)

To a solution of compound **20** (696 mg, 3.64 mmol) in THF (10 mL) was cooled to -78 °C under a nitrogen atmosphere. A solution of cyclopropylmagnesium bromide (0.5M in THF, 10 mL, 5.10 mmol) was added over 5 min and the mixture stirred at -78 °C for 3 hours. The reaction was quenched by the addition of sat. aq. NH_4_Cl solution (100 mL) and extracted with EtOAc (3 x 50 mL). The combined organic layers were washed with brine (30 mL), dried over MgSO_4_, and concentrated *in vacuo* to afford the title compound as a straw-coloured liquid (615 mg, quant.); R_f_ 0.80 (50% EtOAc/Heptane); ^1^H NMR (500 MHz, CDCl_3_) δ 4.71 (s, 1H), 3.70 (dq, *J* = 9.6, 7.1 Hz, 2H), 3.60 (dq, *J* = 9.6, 7.1 Hz, 2H), 2.37 (tt, *J* = 8.0, 4.6 Hz, 1H), 1.26 (t, *J* = 7.1 Hz, 6H), 1.07 (dt, *J* = 4.6, 3.4 Hz, 2H), 0.97 (dt, *J* = 8.0, 3.4 Hz, 2H and’); ^13^C NMR (126 MHz, CDCl_3_) δ 206.4, 102.5, 63.0, 16.4, 15.3, 12.0.

#### (2S,4R)-1-((S)-2-(4-cyclopropyl-1H-1,2,3-triazol-1-yl)-3,3-dimethylbutanoyl)-4-hydroxy-N-(4-(4-methylthiazol-5-yl)benzyl)pyrrolidine-2-carboxamide (JMS-067). JMS-067

was synthesised according to a modified General procedure D. To a microwave vial was added 1-cyclopropyl-2,2-diethoxy-ethanone (24.6 µL, 0.139 mmol), 4-methylbenzenesulfonohydrazide (25.95 mg, 0.139 mmol) and anhydrous MgSO_4_ (10 eq) in DCM (1 mL) and the mixture was stirred at room temperature overnight. The reaction mixture was filtered, concentrated *in vacuo* and the resultant hydrazone was resuspended in MeOH (0.5 mL) and transferred to a fresh microwave vial. To this vial was added **19** (30 mg, 0.0697 mmol) and triethylamine (9.7 µL, 0.0697 mmol), and the reaction was stirred at 75 ℃ for 48 hours. The crude product was purified by reverse phase flash chromatography (C18 silica, 10-100% MeCN/H_2_O + 0.1% ammonia). The compound was concentrated *in vacuo* to afford the title compound as a pale-yellow oil, which was resuspended in a MeCN/H_2_O mixture and lyophilised to afford a white solid (18 mg, 49%); R_f_ 0.3-0.6 (10% DCM/MeOH); ^1^H NMR (500 MHz, CDCl_3_) δ 8.67 (s, 1H), 7.87 (s, 1H), 7.42 – 7.35 (m, 4H), 6.99 (t, *J* = 6.0 Hz, 1H), 5.49 (s, 1H), 4.63 – 4.55 (m, 1H), 4.57 – 4.51 (m, 2H), 4.45 (dd, *J* = 15.0, 5.7 Hz, 1H), 4.09 (d, *J* = 11.0 Hz, 1H), 3.74 (dd, *J* = 10.9, 3.8 Hz, 1H), 2.52 (s, 3H), 2.40 (ddd, *J* = 12.2, 7.6, 4.6 Hz, 1H), 2.13 (ddt, *J* = 13.3, 7.9, 1.9 Hz, 1H), 1.88 (tt, *J* = 8.7, 5.0 Hz, 1H), 1.01 (s, 9H), 0.95 – 0.86 (m, 2H), 0.83 – 0.73 (m, 2H); ^13^C NMR (126 MHz, CDCl_3_) δ 171.2, 167.5, 150.5, 149.6, 148.6, 138.1, 131.7, 131.2, 129.7, 128.2, 121.2, 70.0, 68.6, 59.7, 57.3, 43.4, 36.9, 36.6, 26.9, 16.2, 7.8, 6.8; LC-MS (ES^+^) *m/z* [M+H] ^+^ 523.1; HRMS (*m/z*): [M+H] ^+^ calculated for C_27_H_35_N_6_O_3_S^+^, 523.2486; Found: 523.2499.

#### *tert*-butyl (4-bromo-2-methoxybenzyl)carbamate (22)

To a round bottom flask was added *tert*-butyl carbamate (3.49 g, 29.8 mmol) and 4-bromo-2-methoxy-benzaldehyde (2.00 g, 9.30 mmol) in DCM (16 mL) and MeCN (48 mL), was added triethylsilane (3.46 g, 29.8 mmol) and TFA (1.57 ml, 20.5 mmol). The reaction mixture was left stirring overnight at room temperature. The crude mixture was quenched with sat. aq. NaHCO_3_ and extracted three times with DCM. The combined organic layers were concentrated *in vacuo*. The crude product was purified by normal phase flash chromatography (silica, 0-10% MeOH/DCM) to afford **22** as a white solid (2.54 g, 86%); R_f_ 0.2 (10% MeOH/DCM); ^1^H NMR (500 MHz, CDCl_3_) δ 7.10 (d, *J* = 8.1 Hz, 1H), 7.01 (dd, *J* = 8.0, 1.8 Hz, 1H), 6.94 (d, *J* = 1.9 Hz, 1H), 5.05 (d, *J* = 6.7 Hz, 1H), 4.20 (d, *J* = 6.3 Hz, 2H), 3.79 (s, 3H), 1.41 (s, 9H).; ^13^C NMR (126 MHz, CDCl_3_) δ 158.0, 155.9, 130.3, 126.3, 123.5, 121.7, 113.9, 79.3, 55.6, 39.9, 28.5; LC-MS (ES^+^) *m/z* [M(^79^Br)+H-NH_3_-Boc]^+^ 199.02; [M(^81^Br)+H-NH_3_-Boc]^+^ 201.02; [M(^79^Br)+H-*tert*-butyl]^+^ 259.02; [M(^81^Br)+H-*tert*-butyl]^+^ 261.9.

#### *tert*-butyl (2-methoxy-4-(4-methylthiazol-5-yl)benzyl)carbamate (23)

Compound **23** was synthesised according to General Procedure C, from compound **22** (2 g, 6.33 mmol) and 4-methylthiazole (1.25 g, 12.7 mmol). The crude mixture was purified by normal phase flash chromatography (silica, 0-100% EtOAc/Heptane) to afford title compound (554 mg, 26%); R_f_ 0.25 (50% EtOAc/Heptane); ^1^H NMR (500 MHz, *d_6_*-DMSO) δ 8.99 (d, *J* = 2.1 Hz, 1H), 7.27 – 7.19 (m, 2H), 7.06 – 6.99 (m, 2H), 4.13 (d, *J* = 6.2 Hz, 3H), 3.84 (d, *J* = 2.1 Hz, 4H), 2.47 (d, *J* = 2.1 Hz, 3H), 1.40 (s, 9H); ^13^C NMR (126 MHz, *d_6_*-DMSO) δ 156.5, 155.8, 151.5, 147.9, 131.3, 131.0, 127.6, 127.4, 120.9, 111.0, 77.8, 55.5, 38.2, 28.3, 16.0; LC-MS (ES^+^) *m/z* [M+H+MeCN]^+^ 375.9.

#### (2-methoxy-4-(4-methylthiazol-5-yl)phenyl)methanamine, hydrochloride salt (24)

Compound **24** (463 mg, quant.) was synthesised according to General Procedure B from compound **23** (554 mg, 1.65 mmol). The crude product was used immediately in subsequent chemistries without further characterisation; R_f_ 0.65 (10% MeOH/DCM); LC-MS (ES^+^) *m/z* [M+H]^+^ 234.1

#### *tert*-butyl((*S*)-1-((2*S*,4*R*)-4-hydroxy-2-((2-methoxy-4-(4-methylthiazol-5-yl)benzyl)carbamoyl)pyrrolidin-1-yl)-3,3-dimethyl-1-oxobutan-2-yl)carbamate

**(25).** Compound **25** was prepared from compound **15** and compound **24** according to General Procedure A. The crude mixture was purified by normal phase flash chromatography (silica, 0-20% MeOH/DCM) to afford title compound (625 mg, 67%) as a white solid; R_f_ 0.2 (10% MeOH/DCM); ^1^H NMR (500 MHz, CDCl_3_) δ 8.68 (s, 1H), 7.38 (t, *J* = 6.1 Hz, 1H), 7.31 (dd, *J* = 7.7, 3.9 Hz, 1H), 6.95 (dd, *J* = 7.6, 1.7 Hz, 1H), 6.87 (d, *J* = 1.6 Hz, 1H), 5.16 (d, *J* = 9.1 Hz, 1H), 4.77 (t, *J* = 7.8 Hz, 1H), 4.54 – 4.46 (m, 2H), 4.42 – 4.33 (m, 1H), 4.13 (d, *J* = 9.2 Hz, 1H), 4.09 (d, *J* = 11.5 Hz, 1H), 3.87 (s, 3H), 3.54 (dd, *J* = 11.4, 3.7 Hz, 1H), 2.61 (ddd, *J* = 13.3, 7.3, 4.6 Hz, 1H), 2.53 (s, 3H), 2.12 – 2.04 (m, 1H), 1.40 (d, *J* = 15.7 Hz, 1H), 0.88 (s, 9H); LC-MS (ES^+^) *m/z* [M+H] ^+^ 561.1.

#### (2S,4R)-1-((S)-2-amino-3,3-dimethylbutanoyl)-4-hydroxy-N-(2-methoxy-4-(4-methylthiazol-5-yl)benzyl)pyrrolidine-2-carboxamide, hydrochloride salt (26)

Compound **26** (82 mg, quant.) was synthesised according to General Procedure B from compound **25**. The crude product was used immediately in subsequent chemistries without further characterisation; LC-MS (ES^+^) *m/z* [M+H] ^+^461.2.

#### (2S,4R)-1-((S)-3,3-dimethyl-2-(4-methyl-1H-1,2,3-triazol-1-yl)butanoyl)-4-hydroxy-N-(2-methoxy-4-(4-methylthiazol-5-yl)benzyl)pyrrolidine-2-carboxamide (JMS-070). JMS-070

was synthesised according to General procedure D from compound **26** (40 mg, 0.080 mmol). The crude mixture was purified by reverse phase flash chromatography (C18 silica, 10-100% MeCN/H_2_O + 0.1% HCOOH). The product was re-purified by normal phase flash chromatography (silica, 0-10% MeOH/DCM) to afford a colourless oil. The compound was resuspended in a water/MeCN mixture and lyophilised overnight to afford the title compound as a white solid (3 mg, 7%); R_f_ 0.75 (20% MeOH/DCM); ^1^H NMR (500 MHz, CDCl_3_) δ 8.68 (s, 1H), 7.91 (s, 1H), 7.37 (d, *J* = 7.7 Hz, 1H), 6.99 (dd, *J* = 7.6, 1.6 Hz, 1H), 6.94 – 6.88 (m, 2H), 5.46 (s, 1H), 4.63 – 4.56 (m, 2H), 4.50 (d, *J* = 6.0 Hz, 2H), 4.01 (dt, *J* = 11.0, 1.9 Hz, 1H), 3.90 (s, 3H), 3.80 – 3.72 (m, 2H), 2.54 (s, 3H), 2.44 (ddd, *J* = 12.7, 7.4, 5.0 Hz, 1H), 2.30 (s, 3H), 2.13 – 2.04 (m, 1H), 0.99 (s, 9H); ^13^C NMR (126 MHz, CDCl_3_) δ 170.6, 167.5, 157.6, 150.5, 148.7, 142.7, 132.6, 131.9, 129.8, 126.2, 122.4, 121.8, 111.5, 70.1, 68.6, 59.5, 57.0, 55.7, 39.2, 36.8, 36.55, 26.8, 16.3, 11.0; LC-MS (ES^+^) *m/z* [M+H] ^+^527.2; HRMS (*m/z*): [M+H] ^+^ calculated for C_26_H_35_N_6_O_4_S^+^, 527.2435; Found: 527.2445.

#### (*S*)-3-((*tert*-butoxycarbonyl)amino)-3-(4-(4-methylthiazol-5-yl)phenyl)propanoic acid (27)

Compound **27** was synthesised according to General procedure C, from (3S)-3-(4-bromophenyl)-3-(*tert*-butoxycarbonylamino)propanoic acid (3.77 g, 10.9 mmol) and 4-methylthiazole (2.17 g, 21.9 mmol). The crude mixture was purified using normal phase flash chromatography (silica, 0-100% EtOAc/Heptane). The product was concentrated *in vacuo* to afford the title compound as a pale-yellow solid (2.95 g, 74%); R_f_ 0.2 (50% EtOAc/Heptane); ^1^H NMR (500 MHz, *d_6_*-DMSO) δ 12.24 (s, 1H), 8.98 (d, *J* = 2.2 Hz, 1H), 7.51 (d, *J* = 8.8 Hz, 1H), 7.47 – 7.37 (m, 4H), 4.93 (q, *J* = 8.1 Hz, 1H), 2.66 (qd, *J* = 16.1, 7.9 Hz, 2H), 2.45 (d, *J* = 2.1 Hz, 3H), 1.36 (s, 9H); ^13^C NMR (126 MHz, *d_6_*-DMSO) δ 171.7, 151.5, 147.8, 137.2, 131.0, 130.1, 128.8, 127.0, 77.9, 50.8, 41.1, 28.2, 16.0; LC-MS (ES^+^) *m/z* [M+H] ^+^ 363.0.

#### Methyl 3-amino-3-(4-(4-methylthiazol-5-yl)phenyl)propanoate, hydrochloride salt (28)

To a solution of **27** (2.57 g, 7.09 mmol) in MeOH (60 mL) was added thionyl chloride (2.6 mL, 35.5 mmol) and stirred at room temperature overnight. The crude product was concentrated *in vacuo* to afford the compound **28** as a yellow solid (2.61 g, quant.) which was used immediately without further characterisation; LC-MS (ES^+^) *m/z* [M+H] ^+^ 277.0.

#### Methyl 3-((2*S*,4*R*)-1-((*S*)-2-((*tert*-butoxycarbonyl)amino)-3,3-dimethylbutanoyl)-4-hydroxypyrrolidine-2-carboxamido)-3-(4-(4-methylthiazol-5-yl)phenyl)propanoate (29)

Compound **29** was prepared from compound **15** and compound **28** according to General procedure A. The crude mixture was purified by reverse phase flash chromatography (C18 silica, 10-100% MeCN/H_2_O + 0.1% HCOOH). The product was re-purified by normal phase flash chromatography (silica, 0-10% MeOH/DCM) to afford a colourless oil. The compound was resuspended in a water/MeCN mixture and lyophilised overnight to afford the title compound as a white solid (16 mg, 40%); R_f_ 0.55 (20% MeOH/DCM); ^1^H NMR (500 MHz, CDCl_3_) δ 8.65 (s, 1H), 7.82 (d, *J* = 8.2 Hz, 1H), 7.36 (s, 4H), 4.20 (d, *J* = 9.3 Hz, 1H), 3.95 (d, *J* = 11.4 Hz, 1H), 3.67 – 3.55 (m, 2H), 3.58 (s, 3H), 2.94 (dd, *J* = 15.8, 6.0 Hz, 1H), 2.81 (dd, *J* = 15.9, 7.0 Hz, 1H), 1.37 (s, 9H), 0.99 (s, 12H); ^13^C NMR (126 MHz, CDCl_3_) δ 172.8, 171.0, 170.2, 156.5, 150.5, 148.7, 140.4, 131.5, 131.4, 129.7, 127.0, 80.5, 70.2, 59.0, 58.7, 56.6, 52.0, 49.9, 40.1, 36.1, 35.0, 28.4, 26.5, 16.2; LC-MS (ES^+^) *m/z* [M+H] ^+^ 603.3.

#### Methyl3-((2*S*,4*R*)-1-((*S*)-2-amino-3,3-dimethylbutanoyl)-4-hydroxypyrrolidine-2-carboxamido)-3-(4-(4-methylthiazol-5-yl)phenyl)propanoate, hydrochloride salt **(30).**

Compound **30** was synthesised according to General procedure B from compound **29** (81 mg, 0.134 mmol). The crude product (92 mg, quant.) was used immediately in subsequent chemistries without further characterisation; R_f_ 0.20 (10% MeOH/DCM); LC-MS (ES^+^) *m/z* [M+H] ^+^ 503.0.

#### Methyl 3-((2*S*,4*R*)-1-((*S*)-3,3-dimethyl-2-(4-methyl-1*H*-1,2,3-triazol-1-yl)butanoyl)-4-hydroxypyrrolidine-2-carboxamido)-3-(4-(4-methylthiazol-5-yl)phenyl)propanoate (JMS-075)

Following General procedure D from **30** (30 mg, 0.0556 mmol), crude product was obtained as a yellow oil. The crude mixture was purified by reverse phase flash chromatography (C18 silica, 10-100% MeCN/H_2_O + 0.1% HCOOH) and then normal phase flash chromatography (silica, 0-10% MeOH/DCM) to afford a colourless oil. The compound was resuspended in a water/MeCN mixture and lyophilised overnight to afford the title compound as a white solid (6 mg, 19%); R_f_ 0.3 (10% MeOH/DCM); ^1^H NMR (500 MHz, CDCl_3_) δ 8.68 (s, 1H), 7.90 (d, *J* = 0.9 Hz, 1H), 7.45 – 7.35 (m, 5H), 5.48 (s, 1H), 5.44 (dt, *J* = 8.1, 6.1 Hz, 1H), 4.60 – 4.52 (m, 2H), 4.02 – 3.97 (m, 1H), 3.78 (dd, *J* = 10.9, 4.0 Hz, 1H), 3.65 (s, 3H), 3.02 (dd, *J* = 16.1, 5.5 Hz, 1H), 2.93 (dd, *J* = 16.0, 6.6 Hz, 1H), 2.53 (s, 3H), 2.31 (s, 3H), 2.34 – 2.25 (m, 1H), 2.11 (dddd, *J* = 11.4, 9.1, 4.6, 2.0 Hz, 1H), 1.08 (s, 9H); ^13^C NMR (126 MHz, CDCl_3_) δ 171.4, 170.5, 167.5, 150.6, 148.8, 142.8, 140.3, 131.6, 129.8, 126.9, 122.5, 70.0, 68.6, 59.8, 57.2, 52.1, 49.9, 39.8, 36.9, 26.9, 16.3, 11.0; LC-MS (ES^+^) *m/z* [M+H]^+^ 569.0; HRMS (*m/z*): [M+H]^+^ calculated for C_28_H_37_N_6_O_5_S^+^, 569.2541; Found: 569.2553.

#### *tert*-butyl (4-(((2*S*,4*R*)-1-((*S*)-2-((*tert*-butoxycarbonyl)amino)-3,3-dimethylbutanoyl)-4-hydroxypyrrolidine-2-carboxamido)methyl)phenyl)carbamate (31)

Compound **31** was prepared from compound **15** and *tert*-butyl (4-(aminomethyl)phenyl)carbamate according to General procedure A. The crude mixture was purified by reverse phase flash chromatography (C18 silica, 10-100% MeCN/H_2_O + 0.1% HCOOH). The product was re-purified by normal phase flash chromatography (silica, 0-10% MeOH/DCM) to afford a colourless oil as the title compound (163 mg, 51%); R_f_ 0.5 (20% MeOH/DCM); ^1^H NMR (500 MHz, CDCl_3_) δ 7.29 (t, *J* = 5.8 Hz, 1H), 7.24 (d, *J* = 8.3 Hz, 2H), 7.11 (d, *J* = 8.3 Hz, 2H), 6.84 (s, 1H), 5.30 (d, *J* = 9.3 Hz, 1H), 4.58 (t, *J* = 7.8 Hz, 1H), 4.43 (dq, *J* = 6.5, 3.0 Hz, 1H), 4.36 (dd, *J* = 14.8, 6.2 Hz, 1H), 4.26 – 4.14 (m, 1H), 4.15 (d, *J* = 9.4 Hz, 1H), 3.82 (d, *J* = 11.2 Hz, 1H), 3.56 (dd, *J* = 11.2, 4.1 Hz, 1H), 2.32 (ddd, *J* = 12.7, 7.7, 4.7 Hz, 1H), 2.05 – 1.98 (m, 1H), 1.47 (s, 9H), 1.37 (s, 9H), 0.89 (s, 9H); LC-MS (ES^+^) *m/z* [M+H+NH_4_]^+^ 566.3.

#### (2*S*,4*R*)-1-((*S*)-2-amino-3,3-dimethylbutanoyl)-*N*-(4-aminobenzyl)-4-hydroxypyrrolidine-2-carboxamide, dihydrochloride salt (32)

Compound **32** was synthesised according to General procedure B from compound **31** (111 mg, 0.202 mmol). The crude product (91 mg, quant.) was used immediately in subsequent chemistries without further characterisation; LC-MS (ES^+^) *m/z* [M+H] ^+^ 349.0.

#### (2*S*,4*R*)-1-((*S*)-3,3-dimethyl-2-(4-methyl-1*H*-1,2,3-triazol-1-yl)butanoyl)-4-hydroxy-*N*-(4-(4-methyl-1*H*-1,2,3-triazol-1-yl)benzyl)pyrrolidine-2-carboxamide (JMS-076). JMS-076

was synthesised from compound **32** according to a modified General procedure D. After the reaction was heated for 16 h and LC-MS had confirmed mono-triazole formation, AcOH (1 mL) was added and the mixture heated at 50 °C for further 16h. LC-MS confirmed formation of the desired di-triazole species. The crude reaction mixture was partitioned between DCM/H_2_O and the aqueous layer was extracted twice with EtOAc. The crude product was purified by normal phase flash chromatography (silica, 0-20% MeOH/DCM) to afford a light brown oil. The compound was resuspended in a water/MeCN mixture and lyophilised overnight to afford the title compound as a white solid (6 mg, 18%); R_f_ 0.15 (10% MeOH/DCM); ^1^H NMR (500 MHz, CDCl_3_) δ 7.87 (s, 1H), 7.70 (d, *J* = 0.9 Hz, 1H), 7.69 – 7.64 (m, 2H), 7.47 (d, *J* = 8.3 Hz, 2H), 6.92 (d, *J* = 6.0 Hz, 1H), 5.44 (s, 1H), 4.68 – 4.56 (m, 3H), 4.42 (dd, *J* = 15.2, 5.4 Hz, 1H), 3.95 (d, *J* = 10.9 Hz, 1H), 3.80 (dd, *J* = 10.9, 4.0 Hz, 1H), 2.49 – 2.39 (m, 4H), 2.32 (s, 3H), 2.16 – 2.09 (m, 1H), 1.02 (s, 9H); ^13^C NMR (126 MHz, CDCl_3_) δ 171.0, 167.8, 144.3, 143.0, 138.8, 136.6, 129.1, 122.3, 120.7, 119.5, 70.2, 68.6, 59.6, 57.1, 43.24, 36.8, 36.6, 26.8, 11.0; LC-MS (ES^+^) *m/z* [M+H]^+^ 481.3; HRMS (*m/z*): [M+H] ^+^ calculated for C_24_H_33_N_8_O_3_^+^, 481.2670; Found: 481.2676.

#### (2*S*,4*R*)-1-((*S*)-2-amino-3,3-dimethylbutanoyl)-4-hydroxypyrrolidine-2-carboxylic acid, hydrochloride salt (33)

Compound **33** was synthesised according to General procedure B from compound **15** (225 mg, 0.653 mmol). The crude product (183 mg, quant.) was used immediately in subsequent chemistries without further characterisation; LC-MS (ES^+^) *m/z* [M+H] ^+^ 245.2.

#### (2*S*,4*R*)-1-((*S*)-3,3-dimethyl-2-(4-methyl-1*H*-1,2,3-triazol-1-yl)butanoyl)-4-hydroxypyrrolidine-2-carboxylic acid (34)

Compound **34** was synthesised according to General procedure D from compound **33** (183 mg, 0.653 mmol). The crude mixture was partitioned in DCM/Water (50mL each) and the aqueous layer was extracted twice with DCM (50 mL). The organic layers were combined and concentrated *in vacuo* to afford a yellow oil. The crude product was purified by reverse phase flash chromatography (C18 silica, 10-100% MeCN/H_2_O + 0.1% HCOOH). The compound was concentrated *in vacuo* as a colourless oil (51 mg, 25%); R_f_ 0.1 (10% MeOH/DCM); ^1^H NMR (500 MHz, *d_6_*-DMSO) δ 12.61 (s, 1H), 7.98 (s, 1H), 5.43 (s, 1H), 4.34 (dq, *J* = 5.8, 2.6 Hz, 1H), 4.24 (t, *J* = 8.5 Hz, 1H), 3.76 (dd, *J* = 10.9, 4.0 Hz, 1H), 3.62 (d, *J* = 10.9 Hz, 1H), 2.23 (s, 3H), 2.15 – 2.07 (m, 1H), 1.91 (ddd, *J* = 13.4, 9.2, 4.4 Hz, 1H), 0.98 (s, 9H); LC-MS (ES^+^) *m/z* [M+H] ^+^ 310.9; HRMS (*m/z*): [M+H] ^+^ calculated for C_14_H_23_N_4_O_4_^+^, 311.1714; Found: 311.1718.

#### (*S*)-1-(4-(4-methylthiazol-5-yl)phenyl)ethan-1-amine hydrochloride (35)

Compound **35** was synthesised as described previously.^51^

#### (2-fluoro-4-(4-methylthiazol-5-yl)phenyl)methanamine hydrochloride (36)

Compound **36** was synthesised as described previously.^51^

#### (2*S*,4*R*)-1-((*S*)-3,3-dimethyl-2-(4-methyl-1*H*-1,2,3-triazol-1-yl)butanoyl)-4-hydroxy-*N*-((*S*)-1-(4-(4-methylthiazol-5-yl)phenyl)ethyl)pyrrolidine-2-carboxamide (JMS-079). JMS-079

was prepared from compound **34** and compound **35** according to General procedure A. The crude product was purified by reverse phase flash chromatography (C18 silica, 10-100% MeCN/H_2_O + 0.1% HCOOH). The product was re-purified by normal phase flash chromatography (silica, 0-10% MeOH/DCM) to afford a colourless oil. The compound was resuspended in a water/MeCN mixture and lyophilised overnight to afford the title compound as a white solid (7 mg, 27%); R_f_ 0.3 (10% MeOH/DCM); ^1^H NMR (500 MHz, CDCl_3_) δ 8.68 (s, 1H), 7.92 (s, 1H), 7.45 – 7.36 (m, 4H), 7.01 (d, *J* = 7.7 Hz, 1H), 5.50 (s, 1H), 5.12 (dq, *J* = 7.0, 7.1 Hz, 1H), 4.63 – 4.54 (m, 2H), 4.00 (d, *J* = 10.9 Hz, 1H), 3.76 (dd, *J* = 10.9, 4.1 Hz, 2H), 2.53 (s, 3H), 2.46 – 2.37 (m, 1H), 2.31 (s, 3H), 2.08 – 2.00 (m, 1H), 1.55 (d, *J* = 6.9 Hz, 3H), 1.09 (s, 9H); ^13^C NMR (126 MHz, CDCl_3_) δ 169.9,167.8, 150.5 148.7, 143.2, 142.8, 131.7, 131.2, 129.8, 126.6, 122.5, 70.0, 68.7, 59.5, 57.2, 49.2, 36.9, 36.2, 26.9, 22.3, 16.2, 11.0; LC-MS (ES^+^) *m/z* [M+H]^+^ 511.3; HRMS (*m/z*): [M+H]^+^ calculated for C_26_H_35_N_6_O_3_S^+^, 511.2486; Found: 511.2496.

#### (2*S*,4*R*)-1-((*S*)-3,3-dimethyl-2-(4-methyl-1*H*-1,2,3-triazol-1-yl)butanoyl)-*N*-(2-fluoro-4-(4-methylthiazol-5-yl)benzyl)-4-hydroxypyrrolidine-2-carboxamide (JMS-080). JMS-080

was prepared from compound **34** and compound **36** according to General procedure A. The reaction mixture was purified by reverse phase flash chromatography (C18 silica, 10-100% MeCN/H_2_O + 0.1% HCOOH). The product was re-purified by normal phase flash chromatography (silica, 0-10% MeOH/DCM) to afford a colourless oil. The compound was resuspended in a water/MeCN mixture and lyophilised overnight to afford the title compound as a white solid (11 mg, 41%); R_f_ 0.3 (10% MeOH/DCM); ^1^H NMR (500 MHz, CDCl_3_) δ 8.69 (s, 1H), 7.91 (s, 1H), 7.48 (t, *J* = 7.9 Hz, 1H), 7.18 (dd, *J* = 7.9, 1.7 Hz, 1H), 7.14 (dd, *J* = 10.6, 1.7 Hz, 1H), 7.03 (q, *J* = 6.3 Hz, 1H), 5.48 (d, *J* = 1.6 Hz, 1H), 4.63 – 4.54 (m, 4H), 4.51 (dd, *J* = 15.2, 5.8 Hz, 1H), 4.17 (s, 1H), 4.06 (d, *J* = 10.5 Hz, 1H), 3.75 (dd, *J* = 10.8, 3.8 Hz, 1H), 2.53 (s, 3H), 2.41 (ddd, *J* = 9.7, 8.0, 4.6 Hz, 1H), 2.28 (d, *J* = 1.7 Hz, 4H), 2.10 (ddt, *J* = 13.2, 8.1, 2.0 Hz, 1H), 1.00 (s, 9H); ^13^C NMR (126 MHz, CDCl_3_) δ 171.2, 167.6, 160.8 (d, *^1^J_C-F_* = 247.5 Hz), 150.9, 149.2, 142.7, 133.3 (d, *^2^J_C-F_* = 8.5 Hz), 130.6 (d, *^3^J_C-F_* = 5.1 Hz), 125.3 (d, *^3^J_C-F_* = 3.3 Hz), 125.0 (d, *^2^J_C-F_* = 15.1 Hz), 122.5, 116.3, 70.0, 68.6, 59.6, 57.2, 37.5 (d, *^3^J_C-F_* = 4.0 Hz), 36.9, 36.5, 26.8, 16.3, 10.9; ^19^F NMR (471 MHz, CDCl_3_) δ 117.85 (dd, *J* = 10.6, 8.0); LC-MS (ES^+^) *m/z* [M+H]^+^ 515.1; HRMS (*m/z*): [M+H]^+^ calculated for C_25_H_32_FN_6_O_3_S^+^, 515.2235; Found: 515.2247.

#### *tert*-butyl 4,4-diethoxy-3-oxobutanoate (37)

To a round bottom flask was added *tert*-butyl acetate (1.0 mL, 7.46 mmol) in THF (30 mL), the vessel was evacuated, purged with N_2_ three times and cooled down to – 78 ℃. To the reaction mixture was added lithium diisopropylamide (4.3 mL, 8.57 mmol) dropwise over 5 minutes and left stirring for 30 minutes. Ethyl diethoxyacetate (2 mL, 11.183 mmol) was added to the vessel and the reaction mixture was slowly brought to room temperature over 3 hours. The reaction mixture was quenched with sat. aq. NH_4_Cl (60 mL). The aqueous layer was extracted three times with EtOAc, and all organic layers were combined and dried over MgSO_4_. The crude mixture was concentrated *in vacuo* to afford the titled compound as a bright orange oil (1.1 g, 60%). Crude product was used in the next step without further purification; R_f_ 0.6 (50% EtOAc/Heptane); ^1^H NMR (500 MHz, CDCl_3_) δ 4.61 (s, 1H), 3.60 – 3.43 (m, 4H), 3.44 (s, 2H), 1.39 (s, 9H), 1.22 – 1.12 (m, 6H); ^13^C NMR (126 MHz, CDCl_3_) δ 199.1, 166.3, 101.8, 81.7, 63.3, 45.6, 27.9, 15.1.

#### *tert*-butyl 2-(1-((*S*)-1-((2*S*,4*R*)-4-hydroxy-2-((4-(4-methylthiazol-5-yl)benzyl)carbamoyl)pyrrolidin-1-yl)-3,3-dimethyl-1-oxobutan-2-yl)-1*H*-1,2,3-triazol-4-yl)acetate (JMS-083). JMS-083

was synthesised according to General procedure D from compound **37** (57mg, 0.232 mmol) and compound **19** (50 mg, 0.116 mmol). The crude mixture was purified by reverse phase flash chromatography (C18 silica, 10-100% MeCN/H_2_O + 0.1% HCOOH). The product was re-purified by normal phase flash chromatography (silica, 0-10% MeOH/DCM) to afford a brown oil. The compound was resuspended in a water/MeCN mixture and lyophilised overnight to afford the title compound as a white solid (36 mg, 52%); R_f_ 0.28 (10% MeOH/DCM); ^1^H NMR (500 MHz, CDCl_3_) δ 8.67 (s, 1H), 8.11 (s, 1H), 7.42 – 7.35 (m, 4H), 7.08 (t, *J* = 6.0 Hz, 1H), 5.47 (s, 1H), 4.61 (t, *J* = 7.9 Hz, 1H), 4.58 – 4.52 (m, 2H 4), 4.44 (dd, *J* = 15.1, 5.7 Hz, 1H), 3.92 (d, *J* = 10.9 Hz, 1H), 3.84 (br.s, 1H), 3.76 (dd, *J* = 10.9, 3.9 Hz), 3.71 – 3.61 (m, 2H), 2.52 (s, 3H), 2.39 (ddd, *J* = 13.2, 8.1, 4.8 Hz, 1H), 2.15 – 2.06 (m, 1H), 1.43 (s, 9H), 1.01 (s, 9H); ^13^C NMR (126 MHz, CDCl_3_) δ 171.1, 169.5, 167.4, 150.5, 148.7, 140.5, 138.1, 131.7, 131.2, 129.7, 128.2, 123.8, 81.6, 70.1, 68.7, 59.6, 57.1, 43.4, 36.9, 36.7, 33.1, 28.2, 26.8, 16.2; LC-MS (ES^+^) *m/z* [M+H] ^+^ 597.3; HRMS (*m/z*): [M+H] ^+^ calculated for C_30_H_41_N_6_O_5_S^+^, 597.2854; Found: 597.2870.

#### (2*S*,4*R*)-1-((*R*)-3-((((1r,4*R*)-4-((4-(4-((5-chloro-4-(methylamino)pyrimidin-2-yl)amino)-3-methoxybenzoyl)piperazin-1-yl)methyl)cyclohexyl)methyl)thio)-2-(1-fluorocyclopropane-1-carboxamido)-3-methylbutanoyl)-4-hydroxy-*N*-(4-(4-methylthiazol-5-yl)benzyl)pyrrolidine-2-carboxamide (XL01126). XL01126

was synthesised as described previously.^51^

#### (2*S*,4*R*)-1-((*R*)-2-amino-3-methyl-3-(tritylthio)butanoyl)-4-hydroxy-*N*-(4-(4-methylthiazol-5-yl)benzyl)pyrrolidine-2-carboxamide (11)

Compound **11** was synthesised as described previously.^51^

#### (2*S*,4*R*)-4-hydroxy-1-((*R*)-3-methyl-2-(4-methyl-1*H*-1,2,3-triazol-1-yl)-3-(tritylthio)butanoyl)-*N*-(4-(4-methylthiazol-5-yl)benzyl)pyrrolidine-2-carboxamide (12)

Compound **11** was synthesised according to General Procedure D from compound **11** (30 mg, 0.043 mmol). The crude mixture was purified by normal phase flash chromatography (silica, 0-10% MeOH/DCM) to afford an oil. The compound was resuspended in a water/MeCN mixture and lyophilised overnight to afford the title compound as a white solid (11 mg, 33%).

Alternative method: Compound **12** was synthesised from compound **11** (240 mg, 0.72 mmol) according to a modified General Procedure D, where the reaction solvent was MeOH instead of DCM and the reaction mixture was heated at 140°C in a sealed pressure vessel for 7 min. The crude mixture was purified by normal phase flash chromatography (silica, 0-10% MeOH/DCM) to afford an oil. The compound was resuspended in a water/MeCN mixture and lyophilised overnight to afford the title compound as a white solid (195 mg, 71%); ^1^H NMR (500 MHz, CDCl_3_) δ 8.69 (s, 1H), 7.76 (s, 1H), 7.42-7.47 (m, 6H), 7.32-7.36 (m, 2H), 7.14-7.36 (m, 12H), 5.50 (s, 1H), 4.67 (t, *J* = 7.7 Hz, 1H), 4.40 – 4.50 (m, 2H), 3.91 (s, 1H), 3.89 (dd, *J* = 5.1; 15.5 Hz, 1H), 3.71 (dd, *J* = 4.1; 10.9 Hz, 1H), 3.63 (d, *J* = 10.8 Hz, 1H), 2.52 (s, 3H), 2.29-2.39 (m, 1H), 2.26 (s, 3H), 2.11-2.19 (m, 1H), 1.07 (s, 3H), 1.03 (s, 3H); ^13^C NMR (126 MHz, CDCl_3_) δ 171.0, 166.6, 150.4, 148.6, 144.4, 142.8, 138.2, 131.9, 130.8, 130.2, 129.5, 128.0, 127.7, 127.1, 122.6, 69.5, 67.9, 60.0, 56.9, 54.9, 53.6, 42.7, 36.9, 26.7, 25.5, 16.2, 10.9; LC-MS (ES^-^) *m/z* [M-H]^-^ 755.16; (ES^+^) *m/z* [M+H]^+^ 757.40; HRMS (*m/z*): [M+H]^+^ calculated for C_43_H_45_N_6_O_3_^32^S_2_^+^, 757.2989; Found: 757.3009.

#### (2*S*,4*R*)-4-hydroxy-1-((*R*)-3-mercapto-3-methyl-2-(4-methyl-1*H*-1,2,3-triazol-1-yl)butanoyl)-*N*-(4-(4-methylthiazol-5-yl)benzyl)pyrrolidine-2-carboxamide (38)

To a solution of **12** (220 mg, 0.290 mmol) in DCM (5 mL) was added triisopropyl silane (0.30 mL, 1.45 mmol) and trifluoroacetic acid (0.22 mL, 2.90 mmol) at 0 °C. After stirring at 0 °C for 10 min, the mixture was concentrated *in vacuo* to give a residue which was purified by flash column chromatography (silica, 0-10% MeOH/DCM) to afford a colourless oil. The compound was resuspended in a water/MeCN mixture and lyophilised overnight to afford the title compound as a white solid (100 mg, 67 %); ^1^H NMR (500 MHz, *d_6_*-DMSO) δ 8.99 (s, 1H), 8.68 (t, *J* = 5.9 Hz, 1H), 8.11 (s, 1H), 7.38-7.47 (m, 4H), 5.72 (s, 1H), 5.18 (br s, 1H), 4.28-4.47 (m, 4H), 3.90 (dd, *J* = 3.9; 10.8 Hz), 3.52 (d, *J* = 10.9 Hz, 1H), 2.45 (s, 3H), 2.25 (s, 3H), 2.04-2.12 (m, 1H), 1.87-1.96 (m, 1H), 1.37 (s, 6H); ^13^C NMR (126 MHz, *d_6_*-DMSO) δ 171.4, 164.9, 151.5, 147.8, 141.5, 139.2, 131.1, 129.8, 128.8, 127.5, 122.4, 68.8, 67.6, 59.2, 56.8, 46.5, 41.8, 37.8, 29.0, 28.8, 15.9, 10.5; LC-MS (ES^+^) *m/z* [M+H]^+^ 515.25.

#### (4-(((1*r*,4*r*)-4-(Bromomethyl)cyclohexyl)methyl)piperazin-1-yl)(4-((5-chloro-4-(methylamino)pyrimidin-2-yl)amino)-3-methoxyphenyl)methanone (13)

Compound **13** was synthesised as described previously.^51^

#### (2*S*,4*R*)-1-((*R*)-3-((((1r,4*R*)-4-((4-(4-((5-chloro-4-(methylamino)pyrimidin-2-yl)amino)-3-methoxybenzoyl)piperazin-1-yl)methyl)cyclohexyl)methyl)thio)-3-methyl-2-(4-methyl-1*H*-1,2,3-triazol-1-yl)butanoyl)-4-hydroxy-*N*-(4-(4-methylthiazol-5-yl)benzyl)pyrrolidine-2-carboxamide (SKD1057)

To a stirring solution of compound **38** (24 mg, 0.047 mmol) and **13** (28 mg, 0.049 mmol) in THF (1 mL) at 0 °C was added 1,8-diazabicycloundec-7-ene (DBU, 42 µL, 0.282 mmol) and the reaction mixture stirred at r.t. for 16 h. The reaction mixture was concentrated *in vacuo* and the residue purified by normal phase flash chromatography (silica, 2-12% MeOH/DCM). The product was repurified by preparative HPLC (5-95% MeCN/H_2_O + 0.1% NH_3_) to afford the desired product as a white solid (11 mg, 22%); ^1^H NMR (500 MHz, *d_6_*-DMSO) δ 8.99 (s, 1H), 8.59 (t, *J* = 6.0 Hz, 1H), 8.40 (d, *J* = 8.2 Hz, 1H), 8.09 (s, 1H), 7.96 (s, 1H), 7.68 (s, 1H), 7.49 – 7.39 (m, 4H), 7.32 (q, *J* = 4.6 Hz, 1H), 7.02 (d, *J* = 1.8 Hz, 1H), 6.97 (dd, *J* = 8.3, 1.8 Hz, 1H), 5.61 (s, 1H), 5.18 (d, *J* = 3.6 Hz, 1H), 4.46 – 4.37 (m, 3H), 4.29 (dd, *J* = 15.7, 5.7 Hz, 1H), 3.90 (s, 3H), 3.82 (dd, *J* = 10.8, 4.0 Hz, 1H), 3.59 (d, *J* = 10.8 Hz, 1H), 3.55 – 3.43 (m, 4H), 2.91 (d, *J* = 4.5 Hz, 3H), 2.46 (s, 3H), 2.40 (dd, *J* = 11.6, 6.6 Hz, 1H), 2.33 – 2.22 (m, 8H), 2.08 – 2.05 (m, 3H), 1.93 (ddd, *J* = 13.0, 8.7, 4.6 Hz, 1H), 1.78 – 1.64 (m, 4H), 1.43 (s, 3H), 1.39 (s, 3H), 1.23 (s, 1H), 1.20 (s, 1H), 0.89 – 0.81 (m, 2H), 0.81 – 0.70 (m, 2H); ^13^C NMR (126 MHz, *d_6_*-DMSO) δ 171.3, 168.8, 164.8, 158.1, 157.5, 152.4, 151.5, 147.8, 147.3, 141.4, 139.3, 131.1, 130.4, 129.8, 128.8, 128.5, 127.5, 122.6, 119.7, 117.5, 109.7, 104.9, 68.8, 65.9, 64.6, 59.2, 56.7, 56.0, 54.9, 53.3, 41.7, 40.3, 38.0, 37.9, 34.5, 34.3, 31.9, 30.8, 27.8, 26.3, 24.8, 16.0, 10.6; HRMS (*m/z*): [M+H]^+^ calculated for C_49_H_64_^35^ClN_12_O_5_^32^S_2_^+^, 999.4247; Found: 999.4254.

## Determination of Physicochemical Properties

### chromLogD_7.4_ determination and lipophilic ligand efficiency (LLE) calculation

The stock solution of each test item was prepared from a 10mM stock in DMSO, which was further diluted 1:50 with DMSO to obtain a 0.2 mM solution (4 µL of the test item stock solution is diluted with 196 µL DMSO) in insert vials.

The samples were analysed on an HPLC system equipped with a HPLC-ThermoScientific Hypersil GOLD-C18 column (2.1 x 50 mm, 1.9 µm) and by MS detection using electrospray ionization (ESI) and Atmospheric Pressure Chemical Ionization (APCI) on a Shimadzu LCMS 2050. A linear 2.50 min gradient from 5 to 95% of organic phase (20 mM ammonium acetate in 95% acetonitrile pH 7.4) was applied with a flow rate of 1 mL/min and a column temperature of 40 °C. Reagents for the preparation of mobile phases were as follows: LiChropur ammonium acetate (Merck, purity grade ≥98%, product number 73594), ammonium hydroxide (Acros Organic, purity grade 28–30% in water), acetonitrile LC–MS grade, and ultrapure water prepared with Milli-Q Gradient (Q-POD – LC-Pak)

Data were analysed with Shimadzu Open Solution Data Browser to obtain the retention times (RTs) of the peak for each individual compound and standards. The RTs were next imported to establish a linear regression curve for the standards, comparing RTs with known Log*D*_7.4_ values. ChromLog*D* values for the compounds were then calculated based on the regression curve Lipophilic ligand efficiency (LLE) was calculated according to the following formula: LLE = pK_D (SPR)_ – chromLogD_7.4_

### Mouse Liver Microsome Stability

Testing compound (1.5 μL) or reference compound (500 μM in 5% DMSO and 95% acetonitrile) was mixed with 18.75 μL of 20 mg/mL liver microsome (Corning) and 479.75 μL of potassium phosphate buffer (0.1 M potassium phosphate buffer, 1 mM EDTA, pH 7.4). The reaction was started by mixing 30 μL of the above mixture (prewarmed to 37 °C) with 15 μL of 6 mM NADPH stock solution (prewarmed to 37 °C). After incubating for 5, 15, 30, or 45 min, 135 μL of acetonitrile containing internal standard was added to stop the reaction. For 0 min, the compound and microsome mixture were mixed with acetonitrile first before adding NADPH. After quenching, the reaction mixture was centrifuged, and the supernatant was taken and diluted for LC-MS analysis. Scaling factor was based on 48 mg/g of microsomes per gram of mouse liver, and a liver weight of 87.5 g/kg of body weight.

### Mouse Hepatocyte Stability

50 µL of prewarmed hepatocytes (2 × 10^6^ cells/mL) in suspension media (Krebs–Henseleit buffer (Sigma-Aldrich) containing 5.6 g/L HEPES) was mixed with 50 μL of prewarmed compound dosing solution (2 μM in Krebs–Henseleit buffer with 1% DMSO). After incubating at 37 °C for 15, 30, 60, or 120 min, 100 μL of acetonitrile containing internal standard was added to quench the reaction. For 0 min incubation, acetonitrile was mixed with hepatocytes first before adding the compound solution. After quenching, the mixture was shaken at a vibrator for 10 min (600 rpm/min) and then sonicated for 2 min before centrifugation (5594*g* for 15 min). The supernatant was taken and diluted for LC-MS analysis.

### MDCK Permeability

MDCK-MDR1 cells (Netherlands Cancer Institute) were maintained in culture (DMEM, Gibco Cat: 61965-026 supplemented with 1% penicillin/streptomycin, 10% FCS) until required. For experimentation, cells were seeded onto individual transwell ‘Thincerts’ (Greiner, Cat 662610) at a density of 35,000 cells/well. Cells were grown at 37°C, 5% CO2 for 3 days. On day 4, media was replaced with fresh media and incubated for 1 hour. Media was removed and replaced with Dulbeccos PBS (Gibco, 14287-080) and cell inserts incubated for a further 1 hour. Dosing solutions containing 3 μM Test Compound, 10 μM Lucifer Yellow (1% DMSO) were prepared. 1.2 mL of PBS (1% DMSO) was added to wells of a 24-well cell culture plate (Corning, Cat 353504). 0.35 mL of dosing solution was added in duplicate to the apical side of the transwell and transwells transferred into the receiver plate solutions. Transwell plates were then incubated for 1 hour after which inserts were removed to an empty plate to prevent any further permeation of compound. 100 mL of solution from donor, receiver wells was removed to a 96 well plate alongside 100 mL of dosing solution. 150 μL of acetonitrile containing internal standard (eg 100 ng/mL Sulfadimethoxine) is then added to all samples prior to analysis by LC-MS/MS. Bupropion (positive controls) and Atenolol (negative control) were run alongside test compounds. To confirm monolayer integrity, a further 100 μL from each compartment is added of the 96 well F-bottomed microtitre plate containing the Lucifer Yellow standard curve for fluorescence determination of Lucifer Yellow concentrations. P_app_ (apparent permeability) values were calculated using the following equation:

P_app_ (nm/sec) = (Volume receiver/ A) * (Response receiver/Response donor)

### Experimental Polar Surface Area (EPSA)

EPSA was determined chromatographically by supercritical fluid chromatography (SFC) against calibration mix of compounds with known EPSA values.^53^ Test compounds were diluted to a concentration of 1 mg/mL in DMSO and then a 1 µL injection was analysed by SFC, where the retention times were used to determine the corresponding EPSA values. SFC was performed on a Chirex (S)-VAL (R)-NEA column (4.6mm x 50mm, 5um) at a temperature of 40°C and a flowrate of 4 mL/min using a gradient of 5-60% MeOH (+ 20 mM ammonium formate) in CO_2_.

### Solubility in Phosphate Buffer and Fed State Simulated Intestinal Fluid (FeSSIF)

Eight microliters of reference or test compound stock solution (10 mM in DMSO) was added to 792 μL of 100 mM phosphate buffer (pH 7.4) or FeSSIF (pH 5.8). The resulting mixture was shaken for 1 h (1000 rpm) at room temperature and then centrifuged for 10 min (12 000 rpm) to remove the undissolved particles. The supernatant was collected and diluted 10 times and 100 times separately with 100 mM phosphate buffer or FeSSIF. Five microliters of the supernatant samples (no diluted, 10 times diluted, 100 times diluted) were mixed with 95 μL of acetonitrile (containing internal standard) separately before injecting into LC-MS/MS for analysis.

### Plasma Protein Binding

Binding of compound to plasma proteins was determined by equilibrium dialysis of 1 μM compound in plasma against PBS through an 8 kDa molecular-weight cut-off cellulose membrane (RED device, Thermo Fisher) at 37 °C for 5 hours. After incubation, aliquots from donor and acceptor compartments were precipitated using acetonitrile and the concentrations in the supernatants were determined by quantitative LC-MS/MS. Calibration and quality control samples were prepared using blank plasma and internal standard. The fraction unbound was calculated as ratio of the compound concentration in the acceptor compartment to the concentration in the donor compartment.

## Biophysical Methods

### Fluorescence polarization assay

FP competitive binding assays were performed as described previously^46,54^ with a final volume of 15 μL, with each well solution containing 5 nM VCB protein, 5 nM FAM-labeled HIF-1α peptide (FAM-DEALAHypYIPMDDDFQLRSF, ‘JC9’) and decreasing concentrations of test compound (14-point twofold serial dilution starting from 10 μM). Assays were performed in technical duplicate (n = 2) across four independent biological replicates (N = 4). Assays were prepared on 384-well plates (Corning, 4514), and all measurements were taken using a PHERAstar FS (BMG LABTECH) with fluorescence excitation and emission wavelengths of 485 and 520 nm, respectively. Components were dissolved from stock solutions using 100 mM Bis-Tris propane, 100 mM NaCl and 1 mM DTT, pH 7.0, and DMSO was added as appropriate to ensure a final concentration of 2%. Control wells containing VCB and JC9 with no compound (zero displacement) or JC9 in absence of protein (maximum displacement) were also included to allow for normalization. Normalized displacement (%) values were plotted against concentration of test compound, and curves were fitted by non-linear regression using GraphPad Prism to determine the IC_50_ values for each compound. *K_D_* values of test compounds were back calculated from the *K_D_* of JC9 (2.0 nM, determined from direct binding, **Figure S1**) and fitted IC_50_ values as described previously.^55^

### Surface Plasmon Resonance (SPR)

Surface plasmon resonance experiments were performed as described previously,^46,54^ on Biacore 8K instrument (Cytiva) at 20 °C and sensor chips pre-coated with streptavidin (Cytiva Sensor Chip SA) were used, conditioned with 50 mM NaOH and 1 M NaCl. The immobilisation of VCB protein was performed in running buffer (20 mM HEPES, 150 mM sodium chloride, 1 mM TCEP, 0.05% Tween20, pH 7.0, 2% DMSO), using 200 nM biotinylated VCB. The single-cycle kinetic experiments were performed with 150 s association and 1300 s dissociation time, and 50 µl/min flow rate. The compounds were diluted in running buffer and injected over the immobilised target protein using 6-step, 3-fold dilution series (concentration ranging from 4500 to 0.2 nM depending on KD estimation). Sensograms from reference surfaces and blank injections were subtracted from the raw data before data analysis using Biacore Insight software (5.0.18.22102). Affinity and binding kinetic parameters (See **Supplementary Table 3**) were determined by using a 1:1 interaction model, with a term for mass transport included.

## Biological Methods

### Protein production

VCB (VHL residues 54 to 213, EloB residues 1 to 104, and EloC residues 17 to 112) was expressed and purified as previously described.^10,56^ In short, single colonies of cDNA transformed into *Escherichia coli* BL21(DE3) cells were grown overnight in lysogeny broth (LB) supplemented with ampicillin (100 μg ml^−1^) and streptomycin (50 μg ml^−1^) at 37°C with shaking. The overnight culture was diluted 1:100 in LB supplemented with ampicillin (100 μg ml^−1^) and streptomycin (50 μg ml^−1^) and grown to an optical density (OD_600_) of ∼0.6. Protein expression was induced overnight at 18°C with 0.3 mM isopropyl β-d-1-thiogalactopyranoside (IPTG). The cells were harvested by centrifugation and frozen at −80°C as pellets until further purification. The bacterial pellets were resuspended in buffer and lysed by cell disruption using One Shot Cell Disruptor (Constant Systems) operating at 4°C. Cellular debris was removed by centrifugation. His_6_-tagged proteins were purified on a HisTrap FF Ni NTA affinity column (Cytiva) and eluted with an imidazole concentration gradient. The protein was dialyzed into a low-concentration imidazole buffer, incubated with Tobacco Etch Virus (TEV) protease, and flowed through a HisTrap FF Ni NTA affinity column. VCB was additionally purified by anion exchange using a HiTrap Q HP column. The protein sample was finally purified by size exclusion chromatography on a HiLoad 16/600 Superdex 75 pg column (Cytiva) in 20 mM Hepes, pH 7.5, 150 mM sodium chloride, and 0.5 mM TCEP, concentrated, flash frozen with liquid nitrogen, and stored at −80°C.

### NanoBRET Target Engagement Assay

For VHL and LRRK2 target engagement experiments in live and permeabilized cells, HEK293 cells were transfected with the VHL-NanoLuc fusion vector (Promega, N275A) or LRRK2-NanoLuc fusion vector (Promega, NV3401) following manufacturer’s protocol using Transfection Carrier DNA and FuGENE. Transfected cells were incubated for 20 hours at 37°C before being resuspended and seeded into a white 384-well plate (Corning3570) at a density of 6,000 cells/well or into a 96-well plate (Corning3574) at a density of 20,000 cell/well.

*For permeabilised cell mode*, cells were treated with a final concentration of 50 μg/mL of digitonin (Sigma-Aldrich, D141), 125 nM of VHL tracer or C LRRK2 tracer, and test compounds at decreasing concentrations. Cells were incubated for 30 minutes at 37°C. Prior to measurement, NanoBRET NanoGlo Substrate (Promega, N157C) was added in OptiMEM at the concentration recommended by the manufacturer’s protocol (1:400 dilution).

*For live cell mode*, cells were treated with test compounds at decreasing concentrations and 1 μM of VHL tracer, followed by incubation for 30 minutes at 37°C. For LRKK2 PROTACs target engagement experiments, cells were treated with 250 nM VHL tracer or 500 nM LRRK2 tracer and incubated at 37 °C for 2 h. Prior to measurement, NanoBRET Substrate (Promega, N157C) and Extracellular NanoLuc Inhibitor (Promega, N235C) were added in OptiMEM at concentrations recommended by the manufacturer (1:400 and 1:500 dilution, respectively).

The plates were mixed on an orbital shaker for 10 seconds at 500 rpm and read using PHERAstar FSC microplate reader (BMG Labtech), following a Luminescence Dual Emission measurement protocol at a donor emission wavelength of 450 nm and an acceptor emission wavelength of 610 nm. BRET values (milliBRET units) were calculated by dividing the acceptor signal at 610 nm by the donor signal at 450 nm for each tested compound, following background subtraction. The resulting BRET values were then expressed either as a percentage relative to the DMSO control or as fractional occupancy. BRET values were analysed using GraphPad Prism 11, and IC_50_ values were determined by nonlinear regression using a four-parameter variable-slope model.

### Cell Culture

HEK293 cells, purchased from ATCC, and HeLa cells stably expressing an HRE-luciferase reporter, kindly gifted from Sonia Rocha’s laboratory, were cultured in high glucose, GlutaMAX (Gibco) supplemented with 10% v/v fetal bovine serum (FBS, Thermo Fisher) and 100 μg/mL of penicillin/streptomycin (Gibco). Primary MEFs were generated as described in a previous study.^57^ MEFs were cultured in DMEM (Gibco) containing 10% (v/v) FBS, 2 mM l-glutamine, 100 μg/mL of penicillin/streptomycin with 1× nonessential amino acids and 1 mM sodium pyruvate. All cell lines were maintained in a humidified incubator at 37 °C and 5% CO_2_ for no more than 30 passages. Cells were routinely tested for mycoplasma contamination.

### Cell Treatment for Immunoblotting

HEK 293 cells or MEFs were plated in 6-well plates 24 h before compound treatment. Cells were treated in fresh medium with the indicated compound concentrations and with final DMSO concentration of a maximum 0.50% (v/v).

After compound treatment, the medium was removed, and the cells were washed with ice-cold PBS. Cells were lysed on ice with 100 µL RIPA lysis and extraction buffer (Thermo Fisher Scientific, #89900) supplemented with complete EDTA-free protease inhibitor cocktail (11873580001, Roche and incubated for 15 min on ice and then detached from the surface by scraping. After removal of the insoluble fraction by centrifugation at 15,000 g at 4 °C for 15 min, supernatants were stored at −80°C. Protein concentration was determined by BCA or Bradford assay.

### Quantitative Immunoblotting - HIF-1α and LRRK2

Cell lysates containing a quarter of a volume of 4× NuPAGE LDS sample buffer (NP0007) supplemented with 10% DTT or with 5% β-mercaptoethanol were heated at 95 °C for 5 min. Samples (15-30 µg) were loaded onto precast 4 – 12% bis–tris gels (Thermo Fisher Scientific) and resolved at 130 V for 1.5 h with NuPAGE MES or MOPS SDS running buffer (Thermo Fisher Scientific). Proteins were transferred onto nitrocellulose membranes using an iBlot3 system (Thermo Fisher Scientific) or onto a 0.45 μm nitrocellulose membrane (GE Healthcare, Amersham Protran Supported 0.45 mm NC) at 90 V for 90 min on ice in a transfer buffer (48 mM tris base and 39 mM glycine supplemented with 20% methanol).

The transferred membrane was blocked with 5% (w/v) skim milk powder dissolved in TBS-T (50 mM tris base, 150 mM sodium chloride (NaCl), 0.1% (v/v) Tween-20) at room temperature for 1 h. Membranes were washed three times with TBS-T and were incubated in primary antibody overnight at 4 °C. Prior to secondary antibody incubation, membranes were washed three times for 15 min with TBS-T. The membranes were incubated with a secondary antibody for 1 h at room temperature and protected from light. Thereafter, the membranes were washed with TBS-T three times with a 15 min incubation for each wash, and protein bands were acquired *via* a near-infrared fluorescent detection using the Odyssey CLx imaging system or ChemiDoc MP imaging system (Bio-Rad). Band quantification was performed using Image Lab software and reported as ratio of each protein band relative to the lane’s loading control.

### Antibodies

Western blot images were obtained through detection with anti-VHL (Cell Signaling Technology, #68547; 1:1000), anti-HIF-1α (BD Biosciences, #610959, clone 54, 1:1,000) and anti-hydroxy-HIF-1α (Pro564) (Cell Signaling Technology; #3434, 1:1,000). Total LRRK2 (C-terminus) was from Antibodies Inc./Neuromab (Cat# 75-253) and was diluted to 1:1000. Mouse monoclonal α-tubulin (#3873) was purchased from Cell Signaling Technology and used at 1:1000. All rabbit and mouse primary antibodies were diluted in 5% (w/v) bovine serum albumin (BSA) dissolved in TBS-T. Goat antimouse IRDye 800CW (#926-32210), goat antimouse IRDye 680LT (#926-68020), goat antirabbit IRDye 800CW (#926-32211), and goat antirabbit IRDye 680LT (#926-68021) were used as secondary antibodies, at a dilution of 1:10000.

### HRE-Luciferase Reporter Assay

HeLa cells stably expressing an HRE-luciferase reporter were seeded in 12-well plates at 2.5 × 10^5^ cells/mL 24 h prior to treatment with compounds at the indicated concentrations or with 0.5% (v/v) DMSO as a control in fresh medium for 48 h. After compound treatment, the medium was removed, and the cells were washed twice with 0.5 mL of ice-cold PBS, lysed on ice with passive lysis buffer (Promega, E1941). Luciferase assays were performed according to the manufacturer’s instructions (Promega), and activity was measured using a PHERAstar FSX (BMG LABTECH) plate reader. Results were normalized for protein concentration determined by BCA (Pierce) and reported as a means and SD from three biological replicates.

### Cell Viability Assays

HEK 293 cells were seeded in 96-well plates at a density of 20,000 cells per well and treated for 48 hours with DMSO or test compounds across eight 1/3 serially diluted concentrations, starting from 150 μM. Cell viability was measured using the CellTiter-Glo 2.0 assay (CellTiter-Glo Luminescent Cell Viability Assay, Promega G9241) following the manufacturer’s protocol. Luminescence was recorded on a PheraStar luminometer. Survival curves and EC_50_ values were generated using GraphPad Prism v.10.0.3 by fitting a nonlinear regression, with each data point normalised to the average luminescence of the corresponding control vehicle concentration.

## X-ray Crystallography

### Protein Crystallization

VCB crystals were prepared as previously described.^14^ Briefly, a solution of 8 mg/ml VCB was combined in a 1:1 with mother liquor (100 mM sodium cacodylate pH 6.5, 200 mM Mg(OAc)_2_, 16-19% PEG8k) and incubated in a hanging drop setup at 293K. Crystals typically appeared within 24 h and grew to their final size within a week. A crystal soak was performed by placing single crystals into a drop of mother liquor supplemented with 1 mM ligand (resulting in 10% DMSO concentration) and incubated for 3-5 days. For ligand JMS-083, this method resulted in the rapid disintegration of the crystals, so the VCB was supplemented with 1 mM ligand prior to crystal formation instead. Crystals were plunge frozen in liquid nitrogen without any further cryoprotection.

### Data collection

Data was collected at the Diamond Light Source beamlines i03 or i24. Typical exposures were 0.0039 s/frame for datasets collected at i03 with a wavelength of 12.7 keV, and 0.01 s/frame for datasets collected at i24 with a wavelength of 20 keV. A full 360° rotation was collected for each crystal with an oscillation of 0.1°.

### Data analysis and model building

xia2/Dials^58,59^, xia2/X3dii^60,61^ or autoPROC^62^ were used for spotfinding and scaling the data. AIMLESS^63,64^ was used for data reduction and reindexing of the space group where necessary. Staraniso (http://staraniso.globalphasing.org/cgi-bin/staraniso.cg) was used for merging and scaling of anisotropic data. MR-Phaser^65^ was used for molecular replacement using pdb_id 9OIO as search model. Ligand restraints were first generated by energy minimization in Maestro (Schrodinger Inc.) for geometry optimization, followed by restraints generation in phenix.eLBOW.^66^ Models were refined using phenix.refine^67^ and Refmac5 (as part of ccp4i2.70,71), with coot0.9^70^ for manual inspection and real-space refinement. Ligand restraints were updated using phenix.QMR.^71^ PAIREF^72^ was used to determine optimal resolution cutoffs. Final refinement was performed using phenix.refine^67^. Unbiased mFo-DFc maps were generated using phenix.polder.^73^

## ASSOCIATED CONTENT

### Supporting Information

^1^H and ^13^C NMR spectra of final compounds

HPLC traces of final compounds

Additional SPR parameters, including k_on_ and k_off_ rates

Titration of FP tracer (JC9) into VCB

Crystallographic data for co-crystal structures of VCB in complex with final compounds

### Accession Codes

Atomic coordinates have been deposited in the Protein Data Bank and will be released upon article publication. Accession codes of VCB in complex with compounds **JMS-064** (PDB: [52AW]), [2.23] Å, **JMS-067** (PDB: [52AZ]), [2.55] Å, **JMS-070** (PDB: [52BA]), [2.20] Å, **JMS-075** (PDB: [52AV]), [2.95] Å, **JMS-079** (PDB: [51ZZ]), [2.70] Å, **JMS-080** (PDB: [52AX]), [2.44] Å, **JMS-083** (PDB: [51ZY]), [2.30] Å.

## AUTHOR INFORMATION

### Notes

The authors declare the following competing financial interest(s): A.C. is a scientific founder and shareholder of Amphista Therapeutics, a company that is developing targeted protein degradation therapeutic platforms. A.C. is on the Scientific Advisory Board of ProtOS Bio and TrimTech therapeutics. The Ciulli laboratory receives or has received sponsored research support from Almirall, Amgen, Amphista Therapeutics, Boehringer Ingelheim, Eisai, GlaxoSmithKline, Merck KGaA, Nurix Therapeutics, Ono Pharmaceutical and Tocris (a Bio-Techne brand).

## ACKNOWLEDGMENTS

We acknowledge the technical and research staff of the Ciulli Laboratories at CeTPD for the set-up and upkeep of chemistry and biophysics infrastructure and tissue culture facilities. The authors thank Aitana De La Cuadra Baste and Yuting Cao (University of Dundee) for assistance with NanoBRET target engagement assays; Manon Sturbaut and Catrina Kerr (University of Dundee) for help with *in vitro* DMPK assays; and Ian Ganley and Juan Zapata Muñoz (University of Dundee) for the insightful discussions regarding HIF-1α stabilisation. We acknowledge Diamond Light Source, UK (proposal mx 41060) for provision of synchrotron radiation facilities, and we would like to thank the staff of MX beamline I03 and I24 for assistance and support with MX data collection.

## ABBREVIATIONS

AI: availability index;
BBB: blood-brain barrier;
BRET: bioluminescence resonance energy transfer;
CRL2: Cullin RING E3 ubiquitin ligase complex 2;
CuAAC: copper-mediated alkyne-azide cycloaddition;
DCM: dichloromethane;
DMF: N,N-dimethylformamide;
DMPK: drug metabolism and pharmacokinetics;
DMSO: dimethylsulfoxide;
EloB: Elongin B;
EloC: Elongin C;
EPSA: experimentally-determined polar surface area;
FAM: fluorescein amidite;
FP: fluorescence polarisation;
HATU: *O*-(7-azabenzotriazol-1-yl)-*N,N,N′,N′*-tetramethyluronium hexafluorophosphate;
HBA: hydrogen-bond acceptor;
HBD: hydrogen-bond donor;
HEK: human embryonic kidney;
HIF: hypoxia inducible factor;
HRE: hypoxic response element;
k_a_: rate of association;
k_d_: rate of dissociation;
LHS: left-hand side;
LLE: lipophilic ligand efficiency;
LRRK2: Leucine-rich repeat kinase 2;
MDCK: Madin-Darby canine kidney;
MEFs: mouse embryonic fibroblasts;
MLM: mouse liver microsomes;
PHD: prolyl hydroxylase domain;
PROTAC: proteolysis-targeting chimera;
r.t.: room temperature;
Rbx1: RING-box protein 1;
RHS: right-hand side;
RU: response units;
s.d.: standard deviation;
SAR: structure-activity relationships;
SEM: standard error of the mean;
SPR: surface plasmon resonance;
t_1/2_: protein-ligand complex half-life;
TPD: targeted protein degradation;
TPSA: topological polar surface area;
Trityl: triphenylmethyl;
VCB: VHL / Elongin C / Elongin B complex;
VHL: von Hippel-Lindau.

