## Supporting Information for "Exploiting Triazoles as Amide Mimetics to Improve VHL Engagement of Small-Molecule Ligands and PROTACs"

### Table of content



- Supplementary Figures ... 3
  - Figure S1. Direct binding of VCB to JC9. ... 3
  - Figure S2. VHL engagement and HIF-1α stabilisation following VHL inhibition. ... 4
  - Figure S3. Triazole VHL ligands do not induce significant cytotoxicity. ... 4
  - Figure S4. Fluorescence Polarisation (FP) data of LRRK2-VHL PROTACs. ... 5
  - Figure S5. Cellular LRRK2 target engagement assay of PROTACs. ... 5
  - Table S1: DMPK properties of PROTACs ... 6
  - Figure S6. Fo-Fc OMIT map of JMS-083 ... 6
  - Figure S7. Co-crystal structure & Fo-Fc OMIT map of JMS-064 ... 7
  - Figure S8. Co-crystal structure & Fo-Fc OMIT map of JMS-067 ... 7
  - Figure S9. Co-crystal structure & Fo-Fc OMIT map of JMS-070 ... 8
  - Figure S10. Co-crystal structure & Fo-Fc OMIT map of JMS-075 ... 8
  - Figure S11. Co-crystal structure & Fo-Fc OMIT map of JMS-079 ... 9
  - Figure S12. Co-crystal structure & Fo-Fc OMIT map of JMS-080 ... 9
  - Table S2: Crystallographic Data ... 10
  - Table S2 (*continued*): Crystallographic Data ... 11
  - Figure S6. Representative surface plasmon resonance (SPR) sensorgrams for the triazole-compounds ... 12
  - Table S3: SPR parameters ... 13
- Raw Data files ... 14
  - HPLC traces ... 14
  - $^{1}H$ and $^{13}C$ NMR Spectra ... 21

### Supplementary Figures

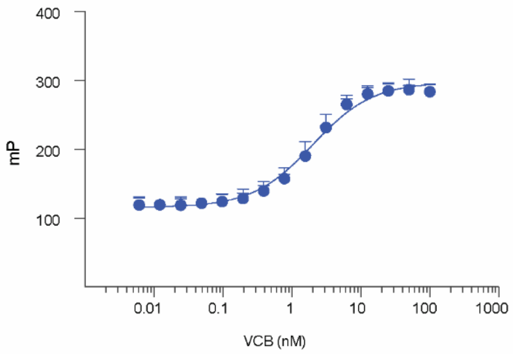


**Figure S1. Direct binding of VCB to JC9**.
Fluorescence polarization (FP) direct binding assay measuring the interaction between VCB and the fluorescently labelled probe JC9 (5 nM), monitored as a function of increasing VCB concentration (nM). The binding curve was fit to a one-site binding model, yielding a KD of 2 nM. Data are shown as mean ± SD of 2 technical replicates from a representative experiment (repeated 4 times independently).

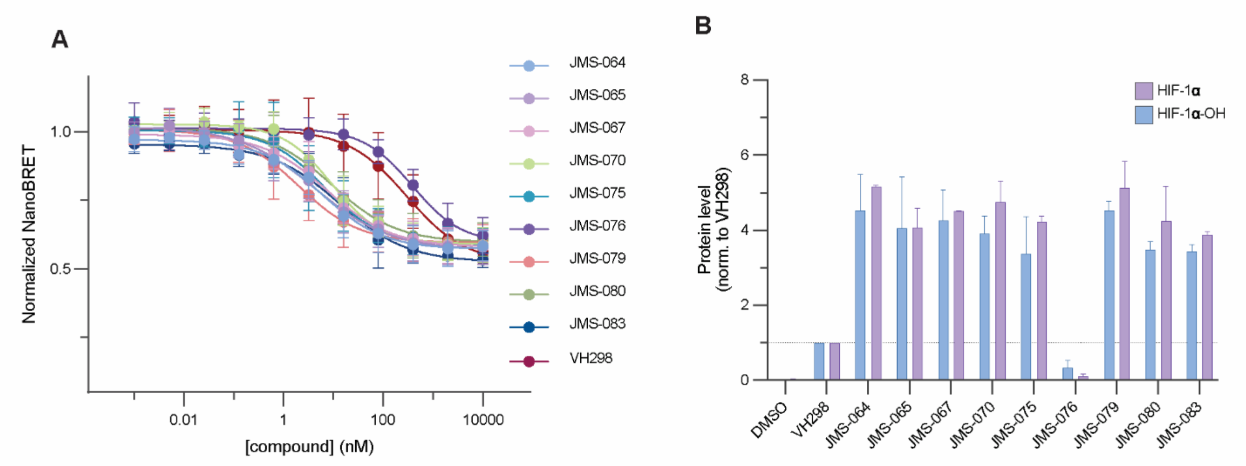


**Figure S2. VHL engagement and HIF-1α stabilisation following VHL inhibition.**
A) NanoBRET-based target engagement assay in permeabilised HEK293 cells transfected with VHL–NanoLuc. Cells were treated with increasing concentrations of the indicated compounds in the presence of VHL tracers (0.5 μM for permeabilised-cell assays). Tracer fractional occupancy was plotted against compound concentration and fitted to determine inhibitory potency. Data are presented as mean ± SEM from three independent experiments. B) HIF-1α stabilization levels were detected by western blotting after 2-hour treatment with 50 μM VHL inhibitors. Protein stabilisation is presented as HIF-1α/tubulin protein ratios, normalised to the levels observed with VH298 (=1). Values represent the mean of two biologically independent experiments.

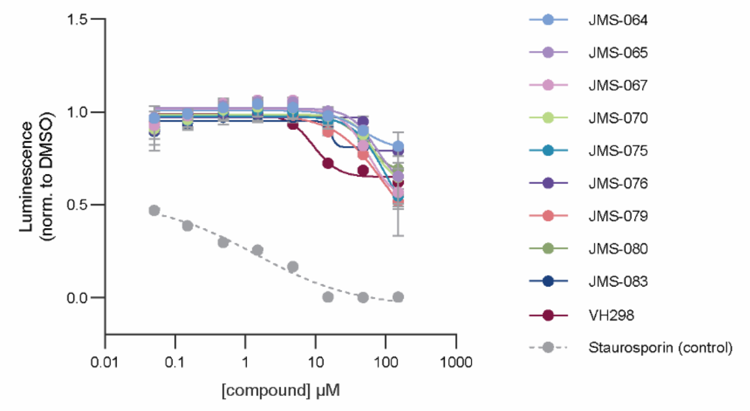


**Figure S3. Triazole VHL ligands do not induce significant cytotoxicity.**
The viability of HEK293 cells treated with increasing concentrations of the indicated compound for 48 h was determined using the CellTiter-Glo 2.0 Luminescent Cell Viability Assay kit (Promega G9241). The results of treatments with **JMS-083** at 150 μM had to be excluded due to limited solubility at this concentration. The mean values ± SD of two biological replicates are depicted.

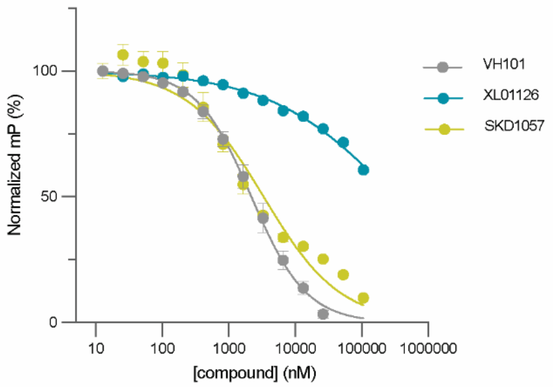


**Figure S4. Fluorescence Polarisation (FP) data of LRRK2-VHL PROTACs.**
Fluorescence polarisation competitive-binding assays assessing the displacement of JC9 (FAM-labelled HIF-derived peptide) from VCB by incrasing concentrations of the indicated compounds, with VH101 as a reference VCB ligand. Normalised mP (%) was plotted against ligand concentration (nM) and curves were fitted by non-linear regression. Data are shown as mean ± SD of 3 technical replicates

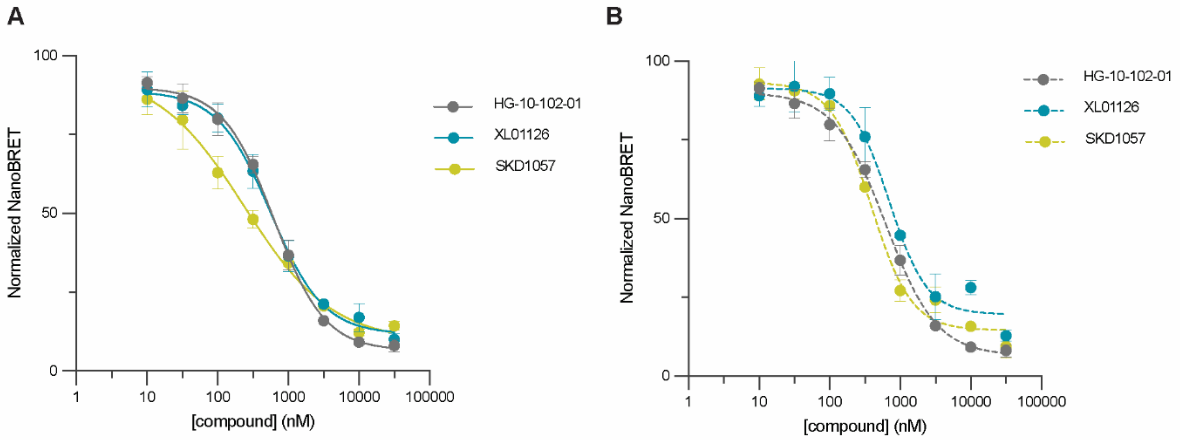


| | LRRK2 NanoBRET | | |
| --- | --- | --- | --- |
| Cpd | $IC_{50}$ Live (nM) | $IC_{50}$ Perm. (nM) | AI |
| **HG-10-102-01** | 621 ± 112.8 | 302.8 ± 107.4 | 1 |
| **XL01126** | 560.4 ± 137.4 | 699.1 ± 215 | 0.39 |
| **SKD1057** | 239.3 ± 151.2 | 388.7 ± 83.3 | 0.30 |

**Figure S5. Cellular LRRK2 target engagement assay of PROTACs.**

NanoBRET-based target engagement assay in HEK293 cells transfected with LRKK2–NanoLuc in A) live and B) permeabilized mode. Cells were treated with increasing concentrations of the indicated compounds in the presence of LRKK2 tracers (0.125 µM for permeabilised-cell assays and 0.5 µM for live-cell assays). Tracer fractional occupancy was plotted against compound concentration and fitted to determine inhibitory potency. Data are presented as mean ± SEM from two independent experiments. Tabulated data of $IC_{50}$ (live and permeabilised), and availability index (AI, calculated as $AI = RBA_{PROTAC} \div RBA_{HG\text{-}10\text{-}102\text{-}01}$)

**Table S1: DMPK properties of PROTACs**

| Cpd | TPSA ($Å^2$)[a] | EPSA ($Å^2$) | $chromLogD_{7.4}$ | Aqueous solubility (µM) pH 7.4 / 5.8 | MLM $Cl_{int}$ (mL/min/kg)[b] | Hepatocytes $Cl_{int}$ (mL/min/kg)[c] | PPB (%) |
| --- | --- | --- | --- | --- | --- | --- | --- |
| **XL01126** | 194 | 115 | 5.3 | 0.55 / 26.1 | 1494 | 26.0 | >99.9 |
| **SKD1057** | 196 | 121 | 4.9 | 0.17 / 57.9 | 304 | 40.7 | >99.9 |

[a]calculated using StarDrop. [b] MLM = mouse liver microsomes. Initial scaling used microsomal protein yield of 45 mg/g liver and a liver weight of 87.5 g/kg body weight. [c] Scaling based on a mouse liver weight of 87.5 g/kg body weight.

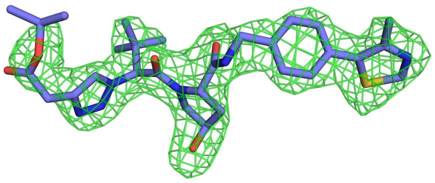

**Figure S6. Fo-Fc OMIT map of JMS-083 at 3σ.**

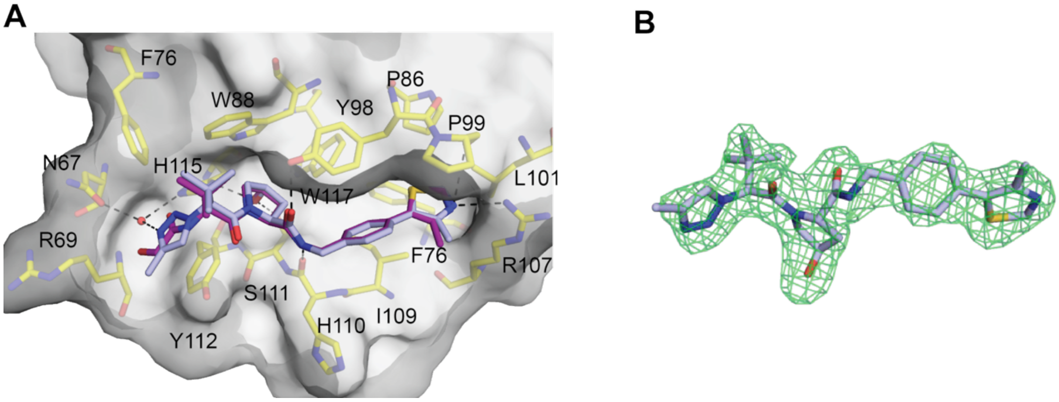


**Figure S7. A) Co-crystal structure of JMS-064 (light blue) superposed with VH298 (purple). Surrounding VHL residues are shown in yellow. B) Fo-Fc OMIT map of JMS-064 at 3σ.**

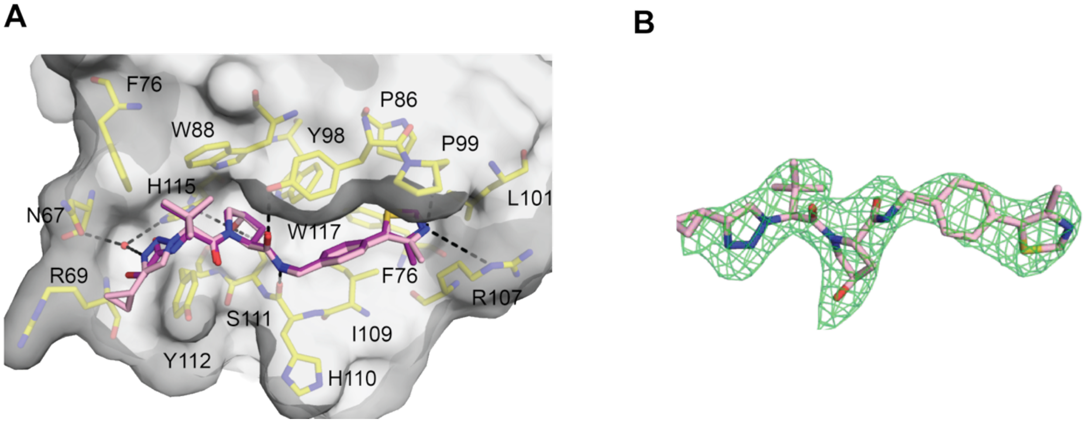


**Figure S8. A) Co-crystal structure of JMS-067 (pink) superposed with VH298 (purple). Surrounding VHL residues are shown in yellow. B) Fo-Fc OMIT map of JMS-067 at 3σ.**

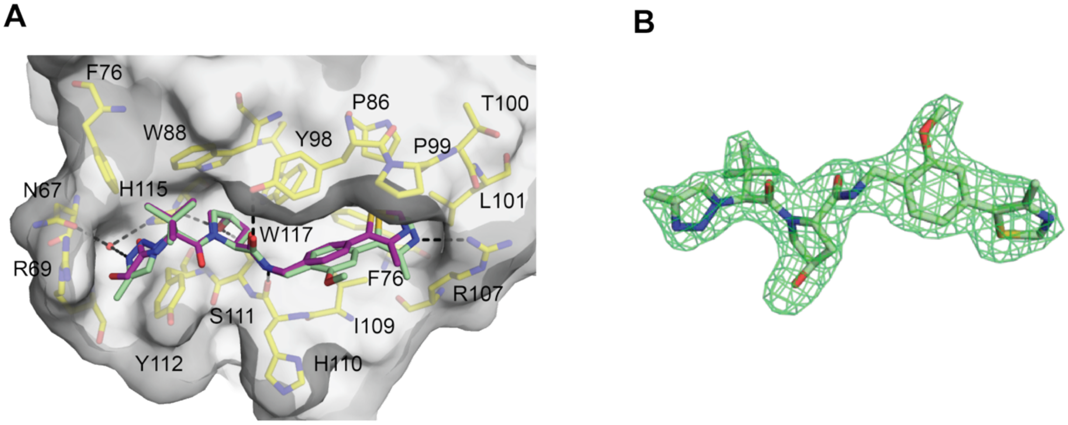


**Figure S9. A) Co-crystal structure of JMS-070 (light green) superposed with VH298 (purple). Surrounding VHL residues are shown in yellow. B) Fo-Fc OMIT map of JMS-070 at 3σ.**

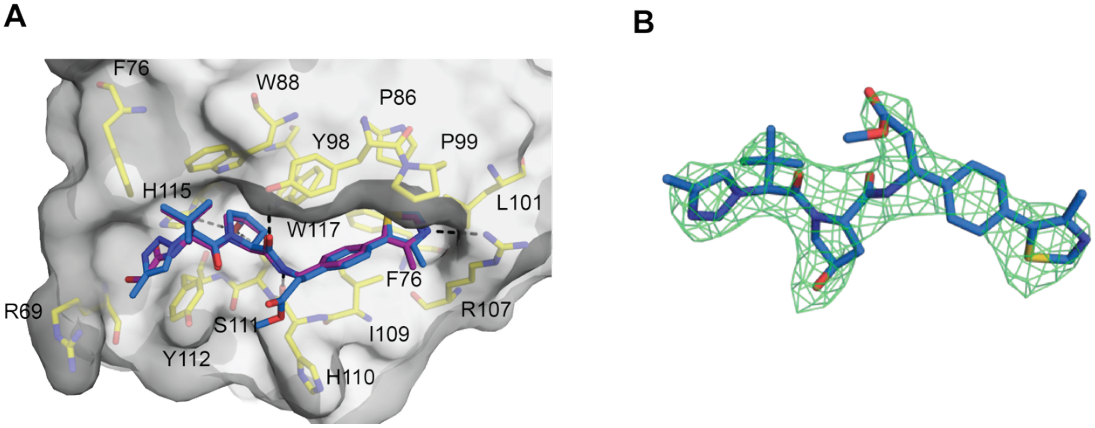


**Figure S10. A) Co-crystal structure of JMS-075 (dark blue) superposed with VH298 (purple). Surrounding VHL residues are shown in yellow. The water coordinating to the triazole was not resolved, likely owing to insufficient resolution. B) Fo-Fc OMIT map of JMS-075 at 3σ.**

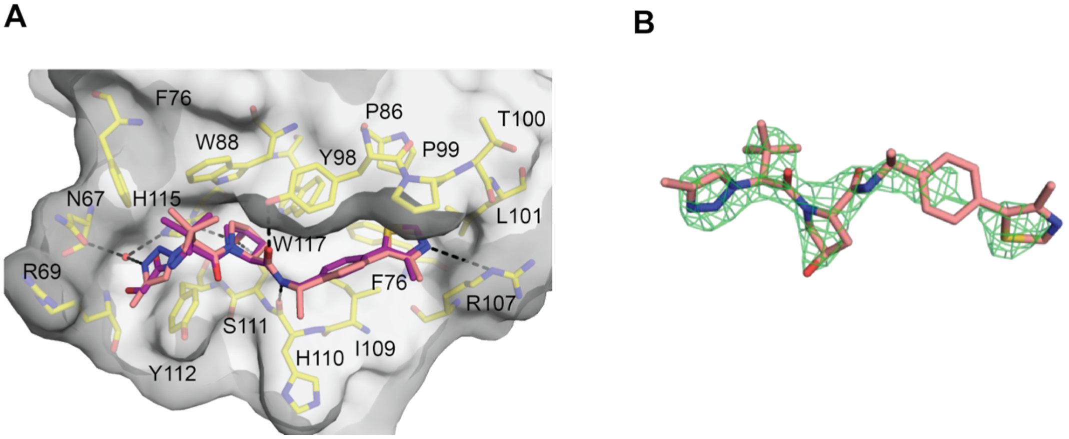


**Figure S11. A) Co-crystal structure of JMS-079 (light blue) superposed with VH298 (purple). Surrounding VHL residues are shown in yellow. B) Fo-Fc OMIT map of JMS-079 at 3σ.**

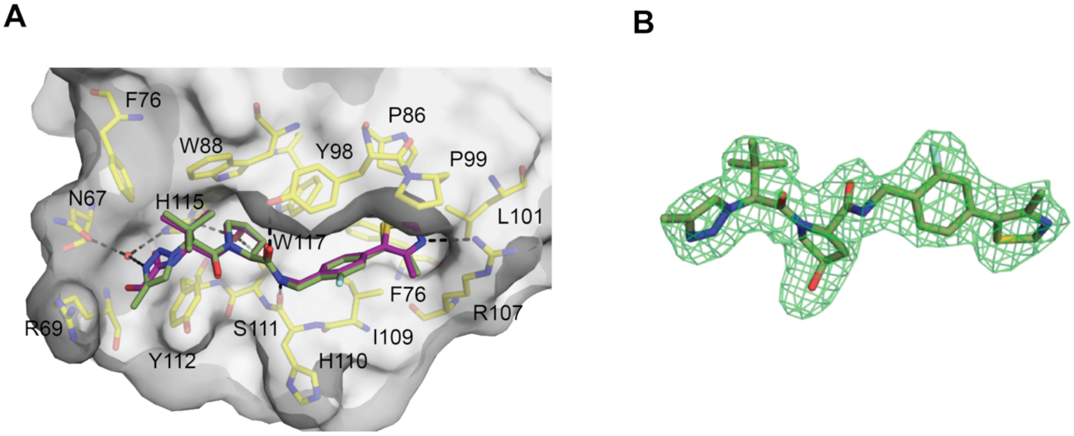


**Figure S12. A) Co-crystal structure of JMS-080 (light blue) superposed with VH298 (purple). Surrounding VHL residues are shown in yellow. B) Fo-Fc OMIT map of JMS-080 at 3σ.**

#### Table S2: Crystallographic Data

| | **VCB + JMS-064** | **VCB + JMS-067** | **VCB + JMS-070** | **VCB + JMS-075** |
|---|---|---|---|---|
| PDB | 52AW | 52AZ | 52BA | 52AV |
| **Data collection** | | | | |
| Wavelength | 0.9762 | 0.9762 | 0.6199 | 0.9762 |
| Resolution range | 93.14-1.98 (2.01-1.98) | 60.80-2.17 (2.21-2.17) | 90.07-2.10 (2.12-2.10) | 90.887-2.95 (3.23 -2.95) |
| Space group | P 41 2 2 | P 41 2 2 | P 41 21 2 | P 41 2 2 |
| Unit cell | | | | |
| a,b,c | 93.143, 93.143, 364.199 | 93.559, 93.559, 364.808 | 93.007, 93.007, 361.179 | 92.572, 92.572, 363.547 |
| α,β,γ | 90 90 90 | 90 90 90 | 90 90 90 | 90 90 90 |
| Total reflections | 3079374 (154172) | 2263528 (115235) | 2582317 (75051) | 50825 (3668) |
| Unique reflections* | 113210 (5542) | 87148 (4330) | 95446 (3046) | 27787 (1989) |
| Multiplicity | 27.2 (27.8) | 26.0 (26.6) | 27.1 (24.6) | 1.8 (1.8) |
| Completeness (%) | 99.8 (100.0) | 99.9 (99.0) | 99.89 (99.83) | 85.5 (33.0) |
| Mean I/sigma(I) | 8.9 (0.6) | 7.7 (0.5) | 6.79 (1.18) | 4.6 (1.4) |
| Wilson B-factor | 33.3 | 40.93 | 29.4 | 46.44 |
| R-merge | 0.303 (6.609) | 0.340 (7.844) | 0.467 (3.614) | 0.148 (0.517) |
| R-meas | 0.309 (6.732) | 0.347 (7.996) | 0.476 (3.690) | 0.209 (0.731) |
| R-pim | 0.059 (1.271) | 0.068 (1.541) | 0.091 (0.741) | 0.148 (0.517) |
| CC1/2 | 0.999 (0.367) | 0.999 (0.425) | 0.988 (0.357) | 0.984 (0.562) |
| **Refinement** | | | | |
| Resolution range | 57.89-2.23 | 58.11-2.55 | 90.07-2.20 | 82.49-2.95 |
| Unique reflections* | 144127 | 100626 | 153520 | 50721 |
| R-work | 0.2046 | 0.2169 | 0.217 | 0.2384 |
| R-free | 0.2424 | 0.2556 | 0.2617 | 0.277 |
| RMS (bonds) | 0.005 | 0.005 | 0.004 | 0.144 |
| RMS (angles) | 0.81 | 0.89 | 0.76 | 2.66 |
| Ramachandran plot | | | | |
| favoured | 98.14 | 97.91 | 98.15 | 97.67 |
| allowed | 1.86 | 2.09 | 1.85 | 2.33 |
| outliers | 0 | 0 | 0 | 0 |
| Rotamer outliers (%) | 1.13 | 1.39 | 1.3 | 0.9 |
| B-factor | | | | |
| average | 49.71 | 62.18 | 42.67 | 47.61 |
| proteins | 50.16 | 62.68 | 43.01 | 47.78 |
| ligands | 38 | 47.17 | 31.63 | 37.76 |
| solvent | 44.55 | 48.49 | 39.76 | 26.48 |

* Friedel pairs were merged for data processing statistics, but were kept separate for refinement

**Table S2 (*continued*): Crystallographic Data**

| PDB | VCB + JMS-079<br>51ZZ | VCB + JMS-080<br>52AX | VCB+JMS-083<br>51ZY |
| --- | --- | --- | --- |
| **Data collection** | | | |
| Wavelength | 0.9762 | 0.9762 | 0.9762 |
| Resolution range | 53.36-2.7<br>(2.73-2.7) | 48.97-1.83<br>(1.85-1.83) | 65.78-1.85<br>(1.88-1.85) |
| Space group | P 41 2 2 | P 41 2 2 | P 41 2 2 |
| Unit cell | | | |
| a,b,c | 93.064 93.064<br>364.764 | 93.35 93.35<br>365.091 | 93.028 93.028<br>365.018 |
| α,β,γ | 90 90 90 | 90 90 90 | 90 90 90 |
| Total reflections | 1032407 (35500) | 3670011 (110387) | 3573066 (118264) |
| Unique reflections* | 45335 (1491) | 141818 (6041) | 137991 (6726) |
| Multiplicity | 22.8 (23.8) | 25.9 (18.3) | 25.9 (17.6) |
| Completeness (%) | 99.61 (99.22) | 99.01 (86.1) | 100 (99.38) |
| Mean I/sigma(I) | 5.91 (1.61) | 9.4 (0.2) | 9.1 (0.2) |
| Wilson B-factor | 37.82 | 24.8 | 30.79 |
| R-merge | 1.143 (5.791) | 0.178 (5.480) | 0.191 (5.621) |
| R-meas | 1.17 (5.919) | 0.181 (5.638) | 0.195 (5.792) |
| R-pim | 0.2452 (1.215) | 0.035 (1.272) | 0.038 (1.363) |
| CC1/2 | 0.987 (0.523) | 0.999 (0.335) | 0.999 (0.226) |
| **Refinement** | | | |
| Resolution range | 53.36-2.70 | 48.97-2.44 | 53.36-2.30 |
| Unique reflections* | 83740 | 114546 | 135802 |
| R-work | 0.2405 | 0.195 | 0.2166 |
| R-free | 0.2869 | 0.2269 | 0.2532 |
| RMS(bonds) | 0.003 | 0.004 | 0.005 |
| RMS(angles) | 0.63 | 0.73 | 0.82 |
| Ramachandran plot | 0.63 | 0.73 | 0.82 |
| favoured | 98.13 | 97.53 | 96.67 |
| allowed | 1.87 | 2.47 | 3.33 |
| outliers | 0 | 0 | 0 |
| Rotamer outliers (%) | 0.9 | 1.06 | 1.37 |
| B-factor | | | |
| average | 42.34 | 47.79 | 50.46 |
| proteins | 42.57 | 48.22 | 50.69 |
| ligands | 33.8 | 36.57 | 46.83 |
| solvent | 33.85 | 43.42 | 38.63 |

*Friedel pairs were merged for data processing statistics, but were kept separate for refinement

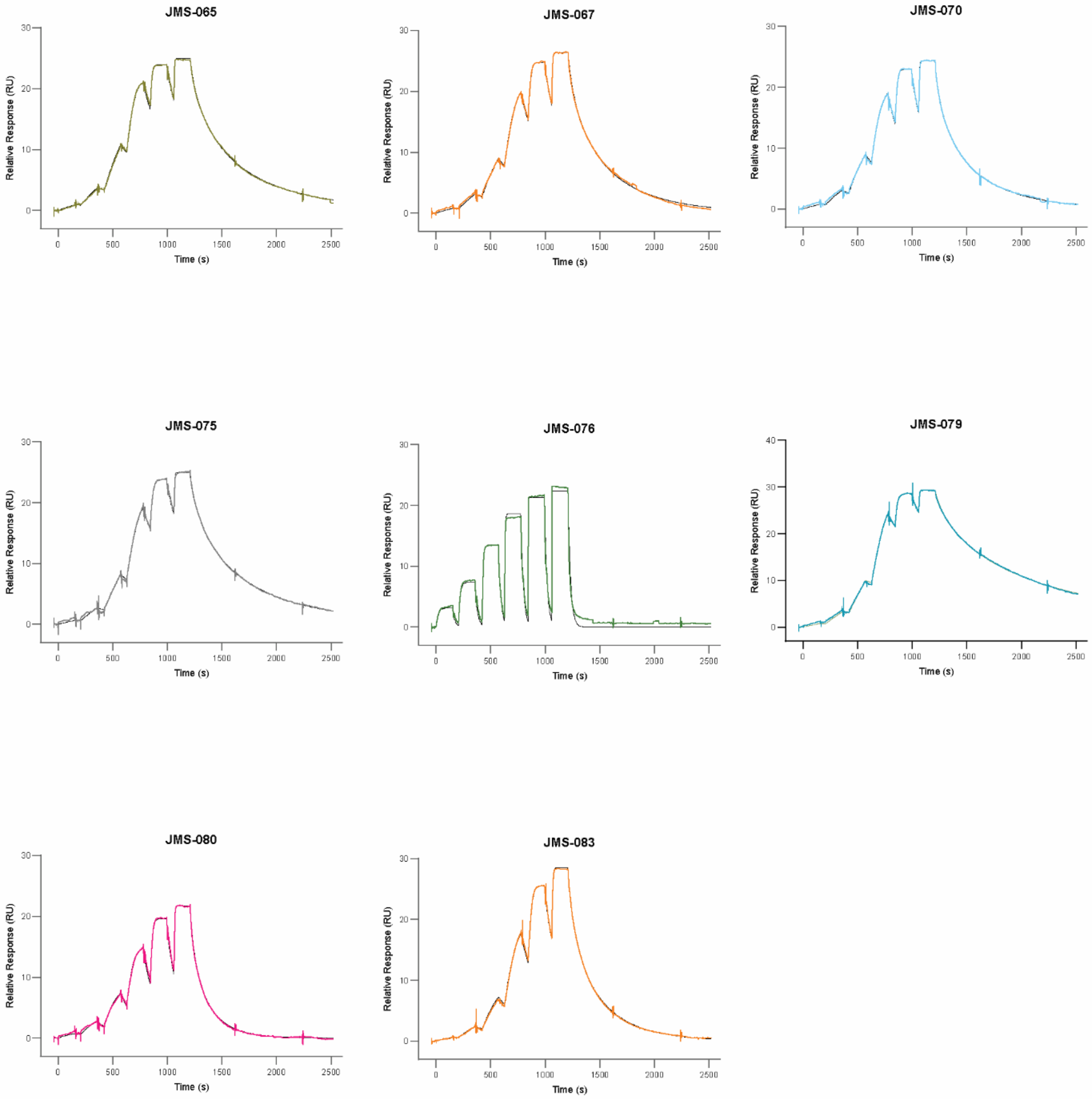


**Figure S13. Representative surface plasmon resonance (SPR) sensorgrams for the triazole-compounds**

#### Table S3: SPR parameters

Values are derived from single-cycle kinetic experiments and 1:1 binding model fitting, from repeats (N) specified in brackets. [a]Values reported as geometric mean and geometric standard deviation. [b]Rmax is reported as arithmetic mean and arithmetic standard deviation. [c]Binding capacity is calculated from the observed to calculated Rmax ratio, reported as arithmetic mean and arithmetic standard deviation. [d]Values reported as a range from different repeats. NA, not available.

| | $K_D$ (nM)[a] | $K_a$ (1/Ms)[a] | $K_d$ (1/s)[a] | $t_{1/2}$ (s)[a] | $R_{max}$ (RU)[b] | Binding capacity (%)[c] | Kinetics $Chi^2$ ($RU^2$)[d] | U-value[d] |
|---|---|---|---|---|---|---|---|---|
| **JMS-064 (N = 4)** | 1.2 ± 1.3 | 6.60E+06 ± 1.3 | 7.93E-03 ± 1.2 | 87.4 ± 1.2 | 24.6 ± 2.0 | 100.0 ± 7.4 | 3.41E-02 – 9.60E-02 | 1 – 3 |
| **JMS-065 (N = 4)** | 1.1 ± 1.1 | 8.08E+06 ± 1.5 | 8.78E-03 ± 1.4 | 79.0 ± 1.4 | 25.3 ± 2.0 | 97.9 ± 8.5 | 3.27E-02 – 2.24E-02 | 1 – 3 |
| **JMS-067 (N = 4)** | 1.9 ± 1.1 | 5.68E+06 ± 1.2 | 1.07E-02 ± 1.2 | 64.6 ± 1.2 | 26.4 ± 2.1 | 102.1 ± 7.7 | 6.54E-02 – 1.93E-02 | 1 – 2 |
| **JMS-070 (N = 4)** | 1.8 ± 1.0 | 7.24E+06 ± 1.2 | 1.29E-02 ± 1.2 | 53.8 ± 1.2 | 24.7 ± 1.7 | 90.3 ± 6.8 | 3.86E-02 – 5.34E-02 | 1 – 4 |
| **JMS-075 (N = 4)** | 1.3 ± 1.1 | 5.10E+06 ± 1.3 | 6.79E-03 ± 1.2 | 102.1 ± 1.2 | 26.5 ± 2.3 | 91.2 ± 9.0 | 3.79E-02 – 4.02E-02 | 1 – 2 |
| **JMS-076 (N = 4)** | 40.0 ± 1.1 | 1.25E+06 ± 1.2 | 5.01E-02 ± 1.1 | 13.8 ± 1.1 | 22.5 ± 0.9 | 90.5 ± 4.7 | 3.11E-01 – 3.64E-01 | 3 – 5 |
| **JMS-079 (N = 4)** | 0.815 ± 1.36 | 4.71E+06 ± 1.6 | 3.84E-03 ± 1.2 | 180.5 ± 1.2 | 30.6 ± 2.0 | 115.1 ± 7.3 | 4.78E-02 – 4.05E-01 | 1 – 2 |
| **JMS-080 (N = 4)** | 3.4 ± 1.2 | 5.10E+06 ± 1.3 | 1.73E-02 ± 1.3 | 40.0 ± 1.3 | 23.6 ± 2.8 | 89.8 ± 11.2 | 5.07E-02 – 5.45E-01 | 2 – 4 |
| **JMS-083 (N = 4)** | 3.4 ± 1.1 | 4.10E+06 ± 1.3 | 1.39E-02 ± 1.2 | 49.7 ± 1.2 | 30.9 ± 1.9 | 99.5 ± 6.1 | 3.61E-02 – 2.82E-01 | 1 – 3 |
| **SKD1057 (N = 4)** | 34.2 ± 1.3 | 1.46E+05 ± 1.3 | 5.01E-03 ± 1.0 | 138.5 ± 1.0 | 48.4 ± 2.7 | 92.9 ± 5.2 | 3.08E-01 – 6.17E-01 | 1 – 3 |
| **VH298 (N = 4)** | 72.1 ± 1.1 | 1.16E+06 ± 1.1 | 8.35E-02 ± 1.1 | 8.3 ± 1.1 | 25.9 ± 2.1 | 100.8 ± 8.5 | 1.82E-01 – 1.50E-01 | 3 – 5 |
| **XL01126 (N = 3)** | 562.3 ± 1.2 | 1.64E+04 ± 1.1 | 9.19E-03 ± 1.3 | 75.4 ± 1.3 | 48.6 ± 6.9 | 94.5 ± 13.9 | 1.45E+01 – 4.55E+00 | 12 – 15 |

### Raw Data files

#### HPLC traces

##### HPLC trace of JMS-064

SHIMADZU

**UV & MS Chromatogram Report**

Sample Information

| | | | |
|---|---|---|---|
| Acquired by: | System Administrator | Data Filename: | AJH JMS-064 BASIC QC.lcd |
| Sample Name: | AJH JMS-064 BASIC QC | Method Filename: | 5-95_basic_pos-neg_3min.lcm |
| Sample ID: | AJH JMS-064 BASIC QC | Batch Filename: | OpenSolution{6EFBD422-263A-4B33-AFA2-B8BA67AAF06D}.lcb |
| Tray#: | 101 | Report Filename: | CeTPD report1.lsr |
| Vial#: | 24 | Date Acquired: | 05/11/2026 17:10:38 |
| Inj. Volume: | 5µl | Data Processed: | 05/11/2026 17:13:22 |

PDA Chromatogram

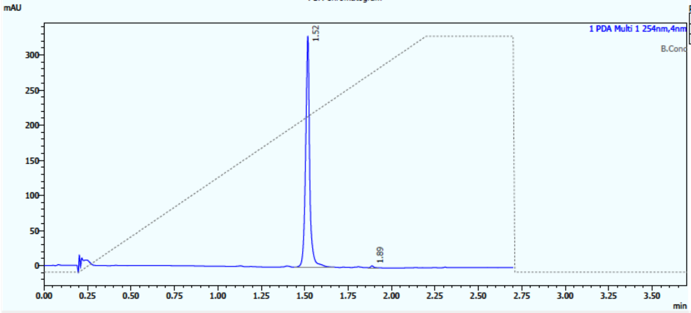



PDA Peak Table

PDA Ch1 254nm

| Pk# | R.T. | Area | Height | Area% | UV max | S/N |
|---|---|---|---|---|---|---|
| 9 | 1.52 | 541178 | 326174 | 99.4 | 198/272/344 | 38.74 |
| 12 | 1.89 | 3013 | 2687 | 0.6 | 228/259/307 | 0.32 |

TIC(1-1)

| Pk# | R.T. | Area | Bs. Pk Int. | Area% | M/z | S/N |
|---|---|---|---|---|---|---|
| 9 | 1.51 | 26146026 | 2497105 | 88.900 | 497.3 | 13.4 |
| 11 | 1.81 | 3264457 | 661164 | 11.100 | 295.1 | 2.7 |

TIC(1-2)

| Pk# | R.T. | Area | Bs. Pk Int. | Area% | M/z | S/N |
|---|---|---|---|---|---|---|
| 9 | 1.51 | 5036680 | 800378 | 100.000 | 495.3 | 10.7 |

##### HPLC trace of JMS-065

SHIMADZU

**UV & MS Chromatogram Report**

Sample Information

| | | | |
|---|---|---|---|
| Acquired by: | System Administrator | Data Filename: | AJH JMS-065 BASIC QC.lcd |
| Sample Name: | AJH JMS-065 BASIC QC | Method Filename: | 5-95_basic_pos-neg_3min.lcm |
| Sample ID: | AJH JMS-065 BASIC QC | Batch Filename: | OpenSolution{6EFBD422-263A-4B33-AFA2-B8BA67AAF06D}.lcb |
| Tray#: | 101 | Report Filename: | CeTPD report1.lsr |
| Vial#: | 25 | Date Acquired: | 05/11/2026 17:14:39 |
| Inj. Volume: | 5µl | Data Processed: | 05/11/2026 17:17:22 |

PDA Chromatogram

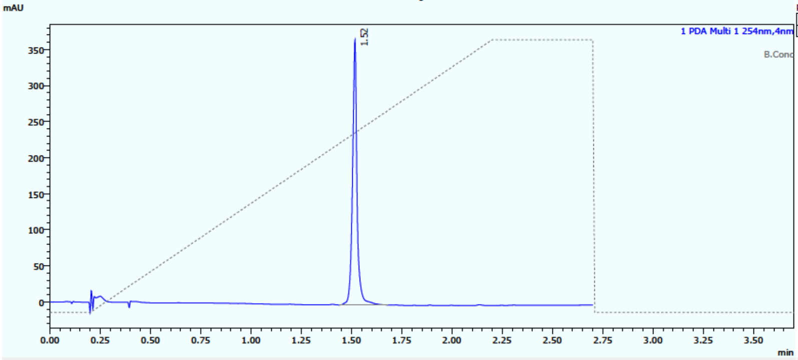



PDA Peak Table

PDA Ch1 254nm

| Pk# | R.T. | Area | Height | Area% | UV max | S/N |
|---|---|---|---|---|---|---|
| 7 | 1.52 | 578474 | 354194 | 100.0 | 199/272/344 | 43.69 |

TIC(1-1)

| Pk# | R.T. | Area | Bs. Pk Int. | Area% | M/z | S/N |
|---|---|---|---|---|---|---|
| 7 | 1.51 | 29354621 | 2618391 | 100.000 | 498.3 | 9.5 |

TIC(1-2)

| Pk# | R.T. | Area | Bs. Pk Int. | Area% | M/z | S/N |
|---|---|---|---|---|---|---|
| 7 | 1.51 | 5379133 | 666981 | 100.000 | 496.3 | 25.8 |

#### HPLC trace of JMS-067

SHIMADZU

##### UV & MS Chromatogram Report

Sample Information

| | |
|---|---|
| Acquired by: | System Administrator |
| Sample Name: | AJH JMS-067 BASIC QC |
| Sample ID: | AJH JMS-067 BASIC QC |
| Tray#: | 101 |
| Vial#: | 23 |
| Inj. Volume: | 5µl |

| | |
|---|---|
| Data Filename: | AJH JMS-067 BASIC QC.lcd |
| Method Filename: | 5-95_basic_pos-neg_3min.lcm |
| Batch Filename: | OpenSolution{4E3ACAC4-84D9-404A-B71C-96648D1E0A0B}.lcb |
| Report Filename: | CeTPD report1.lsr |
| Date Acquired: | 05/11/2026 17:27:09 |
| Data Processed: | 05/11/2026 17:29:53 |

PDA Chromatogram

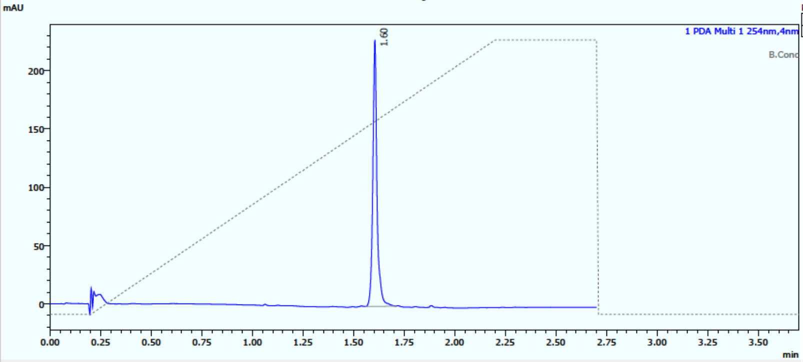


PDA Peak Table

PDA Ch1 254nm

| Pk# | R.T. | Area | Height | Area% | UV max | S/N |
|---|---|---|---|---|---|---|
| 7 | 1.60 | 326129 | 220396 | 100.0 | 196/272/344 | 34.09 |

TIC(1-1)

| Pk# | R.T. | Area | Bs. Pk Int. | Area% | M/z | S/N |
|---|---|---|---|---|---|---|
| 7 | 1.60 | 19453669 | 2664665 | 100.000 | 523.3 | 9.5 |

TIC(1-2)

| Pk# | R.T. | Area | Bs. Pk Int. | Area% | M/z | S/N |
|---|---|---|---|---|---|---|
| 7 | 1.60 | 3014393 | 612403 | 100.000 | 521.3 | 16.9 |

#### HPLC trace of JMS-070

SHIMADZU

#### UV & MS Chromatogram Report

##### Sample Information

| | | | |
|---|---|---|---|
| Acquired by: | System Administrator | Data Filename: | AJH JMS-070 BASIC QC.lcd |
| Sample Name: | AJH JMS-070 BASIC QC | Method Filename: | 5-95_basic_pos-neg_3min.lcm |
| Sample ID: | AJH JMS-070 BASIC QC | Batch Filename: | OpenSolution{4E3ACAC4-84D9-404A-B71C-96648D1E0A0B}.lcb |
| Tray#: | 101 | Report Filename: | CeTPD report1.lsr |
| Vial#: | 24 | Date Acquired: | 05/11/2026 17:31:08 |
| Inj. Volume: | 5µl | Data Processed: | 05/11/2026 17:33:53 |

PDA Chromatogram

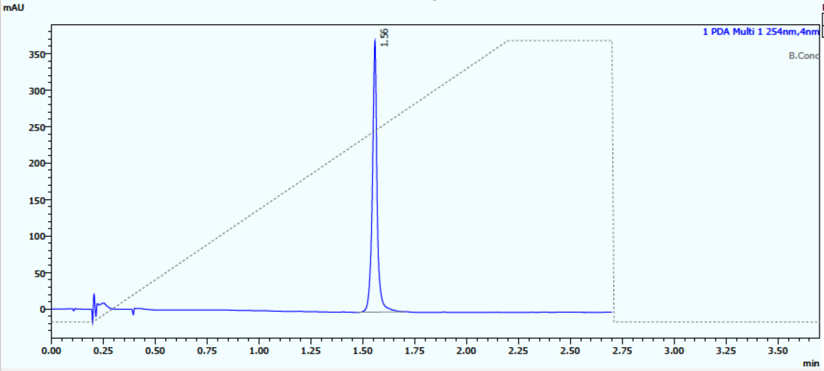


PDA Peak Table

PDA Ch1 254nm

| Pk# | R.T. | Area | Height | Area% | UV max | S/N |
|---|---|---|---|---|---|---|
| 6 | 1.56 | 594537 | 368245 | 100.0 | 202/274 | 36.64 |

TIC(1-1)

| Pk# | R.T. | Area | Bs. Pk Int. | Area% | M/z | S/N |
|---|---|---|---|---|---|---|
| 6 | 1.56 | 29736400 | 2689043 | 100.000 | 527.3 | 9.8 |

TIC(1-2)

| Pk# | R.T. | Area | Bs. Pk Int. | Area% | M/z | S/N |
|---|---|---|---|---|---|---|
| 6 | 1.55 | 4353948 | 677242 | 100.000 | 525.3 | 20.1 |

### HPLC trace of JMS-075

SHIMADZU

#### UV & MS Chromatogram Report

##### Sample Information

| | | | |
|---|---|---|---|
| Acquired by: | System Administrator | Data Filename: | AJH JMS-075 BASIC QC2.lcd |
| Sample Name: | AJH JMS-075 BASIC QC2 | Method Filename: | 5-95_basic_pos-neg_3min.lcm |
| Sample ID: | AJH JMS-075 BASIC QC2 | Batch Filename: | OpenSolution{6EFBD422-263A-4B33-AFA2-B8BA67AAF06D}.lcb |
| Tray#: | 101 | Report Filename: | CeTPD report1.lsr |
| Vial#: | 26 | Date Acquired: | 05/11/2026 17:18:38 |
| Inj. Volume: | 2µl | Data Processed: | 05/11/2026 17:21:22 |

PDA Chromatogram

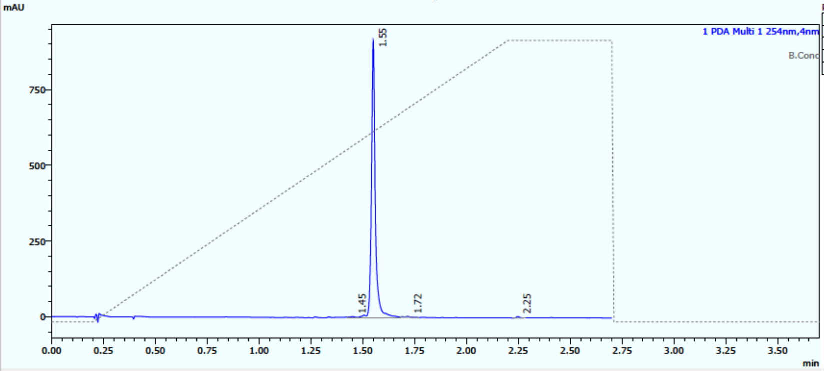


PDA Peak Table

PDA Ch1 254nm

| Pk# | R.T. | Area | Height | Area% | UV max | S/N |
|---|---|---|---|---|---|---|
| 5 | 1.45 | 2817 | 2483 | 0.2 | 269/218 | 0.17 |
| 6 | 1.55 | 1169022 | 899331 | 98.7 | 206/272/354 | 60.92 |
| 7 | 1.72 | 8002 | 3137 | 0.7 | 218/265/350 | 0.21 |
| 9 | 2.25 | 4881 | 4411 | 0.4 | 212/241/286/330/372 | 0.30 |

TIC(1-1)

| Pk# | R.T. | Area | Bs. Pk Int. | Area% | M/z | S/N |
|---|---|---|---|---|---|---|
| 4 | 1.34 | 1662642 | 369674 | 5.549 | 446.2 | 1.7 |
| 6 | 1.54 | 23045584 | 1854041 | 76.909 | 569.3 | 8.2 |
| 7 | 1.69 | 5256555 | 499261 | 17.542 | 279.1 | 4.2 |

TIC(1-2)

| Pk# | R.T. | Area | Bs. Pk Int. | Area% | M/z | S/N |
|---|---|---|---|---|---|---|
| 6 | 1.55 | 5122985 | 938853 | 100.000 | 567.3 | 17.6 |

### HPLC trace of JMS-076

SHIMADZU

#### UV & MS Chromatogram Report

##### Sample Information

| | | | |
|---|---|---|---|
| Acquired by: | System Administrator | Data Filename: | AJH JMS-076 BASIC QC.lcd |
| Sample Name: | AJH JMS-076 BASIC QC | Method Filename: | 5-95_basic_pos-neg_3min.lcm |
| Sample ID: | AJH JMS-076 BASIC QC | Batch Filename: | OpenSolution{4E3ACAC4-84D9-404A-B71C-96648D1E0A0B}.lcb |
| Tray#: | 101 | Report Filename: | CeTPD report1.lsr |
| Vial#: | 25 | Date Acquired: | 05/11/2026 17:35:09 |
| Inj. Volume: | 5µl | Data Processed: | 05/11/2026 17:37:53 |

PDA Chromatogram

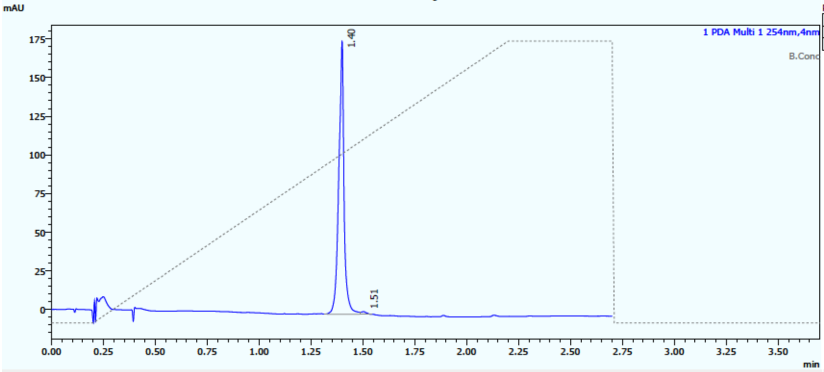


PDA Peak Table

PDA Ch1 254nm

| Pk# | R.T. | Area | Height | Area% | UV max | S/N |
|---|---|---|---|---|---|---|
| 5 | 1.40 | 312064 | 174965 | 99.0 | 200/344/319 | 35.12 |
| 6 | 1.51 | 3267 | 1655 | 1.0 | 233/321/291/344 | 0.33 |

TIC(1-1)

| Pk# | R.T. | Area | Bs. Pk Int. | Area% | M/z | S/N |
|---|---|---|---|---|---|---|
| 5 | 1.39 | 14205370 | 1967528 | 70.387 | 481.3 | 8.9 |
| 6 | 1.50 | 5976350 | 856449 | 29.613 | 539.4 | 4.7 |

TIC(1-2)

| Pk# | R.T. | Area | Bs. Pk Int. | Area% | M/z | S/N |
|---|---|---|---|---|---|---|
| 5 | 1.39 | 2190761 | 398056 | 100.000 | 479.4 | 21.4 |

### HPLC trace of JMS-079

SHIMADZU

#### UV & MS Chromatogram Report

##### Sample Information

| | | | |
|---|---|---|---|
| Acquired by: | System Administrator | Data Filename: | AJH JMS-079 BASIC QC.lcd |
| Sample Name: | AJH JMS-079 BASIC QC | Method Filename: | 5-95_basic_pos-neg_3min.lcm |
| Sample ID: | AJH JMS-079 BASIC QC | Batch Filename: | OpenSolution{E9C3D631-9057-4396-8308-902C993E3179}.lcb |
| Tray#: | 101 | Report Filename: | CeTPD report1.lsr |
| Vial#: | 26 | Date Acquired: | 05/11/2026 17:40:48 |
| Inj. Volume: | 5µl | Data Processed: | 05/11/2026 17:43:32 |

PDA Chromatogram

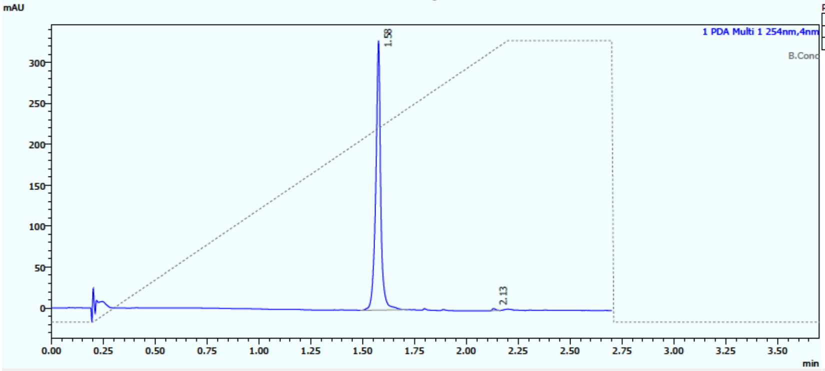


PDA Peak Table

PDA Ch1 254nm

| Pk# | R.T. | Area | Height | Area% | UV max | S/N |
|---|---|---|---|---|---|---|
| 4 | 1.58 | 548621 | 322142 | 99.5 | 198/272/345 | 22.25 |
| 8 | 2.13 | 3005 | 2556 | 0.5 | 230/329/376 | 0.18 |

TIC(1-1)

| Pk# | R.T. | Area | Bs. Pk Int. | Area% | M/z | S/N |
|---|---|---|---|---|---|---|
| 2 | 1.37 | 3708324 | 848515 | 9.236 | 366.3 | 2.4 |
| 4 | 1.57 | 31928288 | 2756374 | 79.523 | 511.3 | 8.0 |
| 5 | 1.79 | 2179335 | 211598 | 5.428 | 566.4 | 1.4 |
| 9 | 2.19 | 2333631 | 821447 | 5.812 | 321.2 | 1.5 |

TIC(1-2)

| Pk# | R.T. | Area | Bs. Pk Int. | Area% | M/z | S/N |
|---|---|---|---|---|---|---|
| 4 | 1.57 | 4609337 | 959971 | 100.000 | 509.3 | 11.0 |

### HPLC trace of JMS-080

SHIMADZU

#### UV & MS Chromatogram Report

##### Sample Information

| | | | |
|---|---|---|---|
| Acquired by: | System Administrator | Data Filename: | AJH JMS-080 BASIC QC.lcd |
| Sample Name: | AJH JMS-080 BASIC QC | Method Filename: | 5-95_basic_pos-neg_3min.lcm |
| Sample ID: | AJH JMS-080 BASIC QC | Batch Filename: | OpenSolution{E9C3D631-9057-4396-8308-902C993E3179}.lcb |
| Tray#: | 101 | Report Filename: | CeTPD report1.lsr |
| Vial#: | 27 | Date Acquired: | 05/11/2026 17:44:48 |
| Inj. Volume: | 5µl | Data Processed: | 05/11/2026 17:47:31 |

PDA Chromatogram

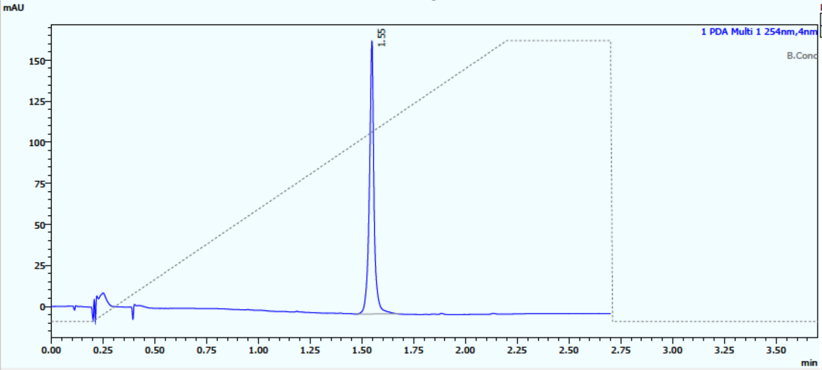


PDA Peak Table

PDA Ch1 254nm

| Pk# | R.T. | Area | Height | Area% | UV max | S/N |
|---|---|---|---|---|---|---|
| 7 | 1.55 | 260878 | 163748 | 100.0 | 198/272/353 | 34.14 |

TIC(1-1)

| Pk# | R.T. | Area | Bs. Pk Int. | Area% | M/z | S/N |
|---|---|---|---|---|---|---|
| 7 | 1.54 | 20004147 | 2565482 | 100.000 | 515.3 | 9.4 |

TIC(1-2)

| Pk# | R.T. | Area | Bs. Pk Int. | Area% | M/z | S/N |
|---|---|---|---|---|---|---|
| 7 | 1.54 | 3013461 | 737752 | 100.000 | 513.3 | 15.2 |

### HPLC trace of JMS-083

SHIMADZU

#### UV & MS Chromatogram Report

##### Sample Information

| | | | |
|---|---|---|---|
| Acquired by: | System Administrator | Data Filename: | AJH JMS-083 BASIC QC.lcd |
| Sample Name: | AJH JMS-083 BASIC QC | Method Filename: | 5-95_basic_pos-neg_3min.lcm |
| Sample ID: | AJH JMS-083 BASIC QC | Batch Filename: | OpenSolution{E9C3D631-9057-4396-8308-902C993E3179}.lcb |
| Tray#: | 101 | Report Filename: | CeTPD report1.lsr |
| Vial#: | 28 | Date Acquired: | 05/11/2026 17:48:48 |
| Inj. Volume: | 5µl | Data Processed: | 05/11/2026 17:51:33 |

PDA Chromatogram

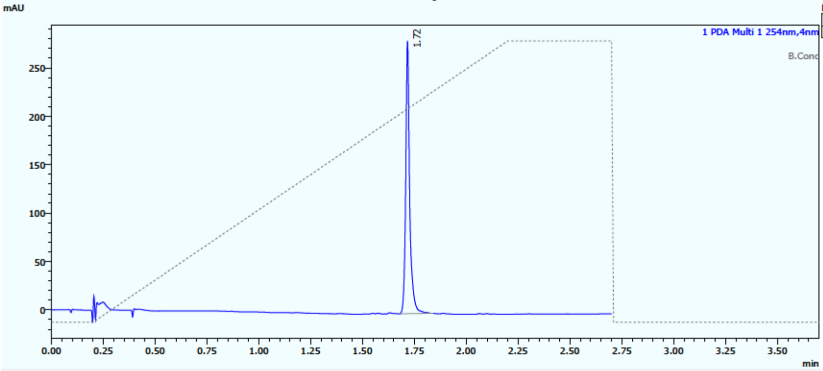


PDA Peak Table

PDA Ch1 254nm

| Pk# | R.T. | Area | Height | Area% | UV max | S/N |
|---|---|---|---|---|---|---|
| 7 | 1.72 | 379283 | 269972 | 100.0 | 198/272 | 37.13 |

TIC(1-1)

| Pk# | R.T. | Area | Bs. Pk Int. | Area% | M/z | S/N |
|---|---|---|---|---|---|---|
| 6 | 1.63 | 1524870 | 259997 | 7.501 | 561.3 | 1.3 |
| 7 | 1.71 | 18804599 | 2708475 | 92.499 | 597.3 | 9.3 |

TIC(1-2)

| Pk# | R.T. | Area | Bs. Pk Int. | Area% | M/z | S/N |
|---|---|---|---|---|---|---|
| 7 | 1.71 | 3392145 | 741239 | 100.000 | 595.4 | 19.8 |

### HPLC trace of SKD1057

SHIMADZU

#### UV & MS Chromatogram Report

##### Sample Information

| | | | |
|---|---|---|---|
| Acquired by: | System Administrator | Data Filename: | SKD1057 BASIC QC.lcd |
| Sample Name: | SKD1057 BASIC QC | Method Filename: | 5-95_basic_pos-neg_3min.lcm |
| Sample ID: | SKD1057 BASIC QC | Batch Filename: | OpenSolution{EF7B300D-5D88-40A1-B2D7-B4B40333C561}.lcb |
| Tray#: | 101 | Report Filename: | CeTPD report1.lsr |
| Vial#: | 33 | Date Acquired: | 05/11/2026 18:09:22 |
| Inj. Volume: | 5µl | Data Processed: | 05/11/2026 18:12:07 |

PDA Chromatogram

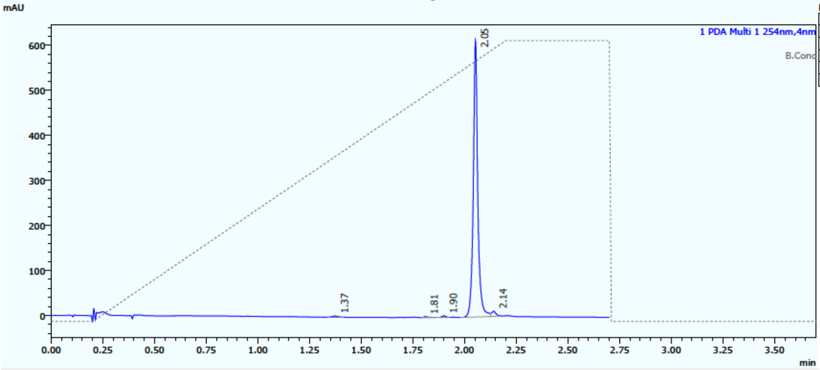


PDA Peak Table

PDA Ch1 254nm

| Pk# | R.T. | Area | Height | Area% | UV max | S/N |
|---|---|---|---|---|---|---|
| 3 | 1.37 | 3928 | 2460 | 0.4 | 269/232/344/319 | 0.24 |
| 6 | 1.81 | 3099 | 1750 | 0.3 | 222/275/312/349 | 0.17 |
| 7 | 1.90 | 4084 | 3284 | 0.4 | 229/312/275/392 | 0.32 |
| 9 | 2.05 | 923331 | 593915 | 96.9 | 204/275/311/392 | 57.53 |
| 10 | 2.14 | 17954 | 11076 | 1.9 | 228/275/311/375/392 | 1.07 |

TIC(1-1)

| Pk# | R.T. | Area | Bs. Pk Int. | Area% | M/z | S/N |
|---|---|---|---|---|---|---|
| 3 | 1.37 | 2718701 | 561644 | 10.996 | 481.2 | 1.5 |
| 7 | 1.89 | 1874712 | 281867 | 7.583 | 903.5 | 1.3 |
| 9 | 2.02 | 6797337 | 446678 | 27.493 | 500.3 | 3.3 |
| 10 | 2.10 | 13332698 | 249324 | 53.927 | 500.4 | 3.5 |

TIC(1-2)

| Pk# | R.T. | Area | Bs. Pk Int. | Area% | M/z | S/N |
|---|---|---|---|---|---|---|
| 9 | 2.05 | 2036709 | 169812 | 100.000 | 997.5 | 10.1 |

### HPLC trace of XL01126

SHIMADZU

#### UV & MS Chromatogram Report

##### Sample Information

| | | | |
|---|---|---|---|
| Acquired by: | System Administrator | Data Filename: | XL01126 BASIC QC.lcd |
| Sample Name: | XL01126 BASIC QC | Method Filename: | 5-95_basic_pos-neg_3min.lcm |
| Sample ID: | XL01126 BASIC QC | Batch Filename: | OpenSolution{EF7B300D-5D88-40A1-B2D7-B4B40333C561}.lcb |
| Tray#: | 101 | Report Filename: | CeTPD report1.lsr |
| Vial#: | 32 | Date Acquired: | 05/11/2026 18:05:22 |
| Inj. Volume: | 5µl | Data Processed: | 05/11/2026 18:08:06 |

PDA Chromatogram

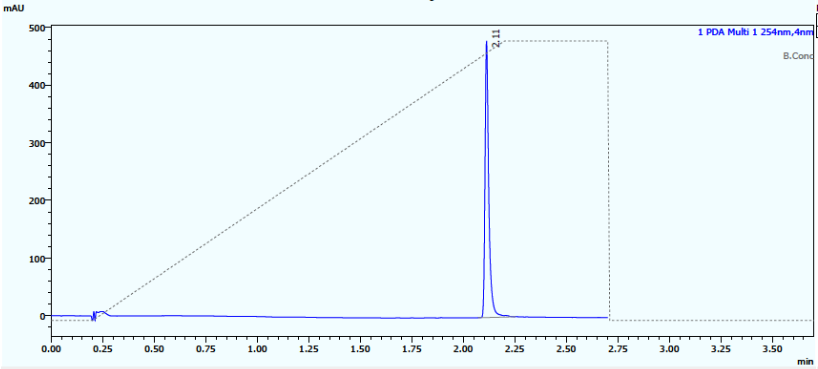


PDA Peak Table

PDA Ch1 254nm

| Pk# | R.T. | Area | Height | Area% | UV max | S/N |
|---|---|---|---|---|---|---|
| 6 | 2.11 | 609949 | 468418 | 100.0 | 201/275/311 | 105.27 |

TIC(1-1)

| Pk# | R.T. | Area | Bs. Pk Int. | Area% | M/z | S/N |
|---|---|---|---|---|---|---|
| 6 | 2.08 | 1590023 | 212740 | 14.512 | 510.4 | 1.8 |
| 7 | 2.17 | 9366471 | 399842 | 85.488 | 511.2 | 3.1 |

### $^{1}H$ and $^{13}C$ NMR Spectra

#### $^{1}H$ and $^{13}C$ NMR Spectra of JMS-064

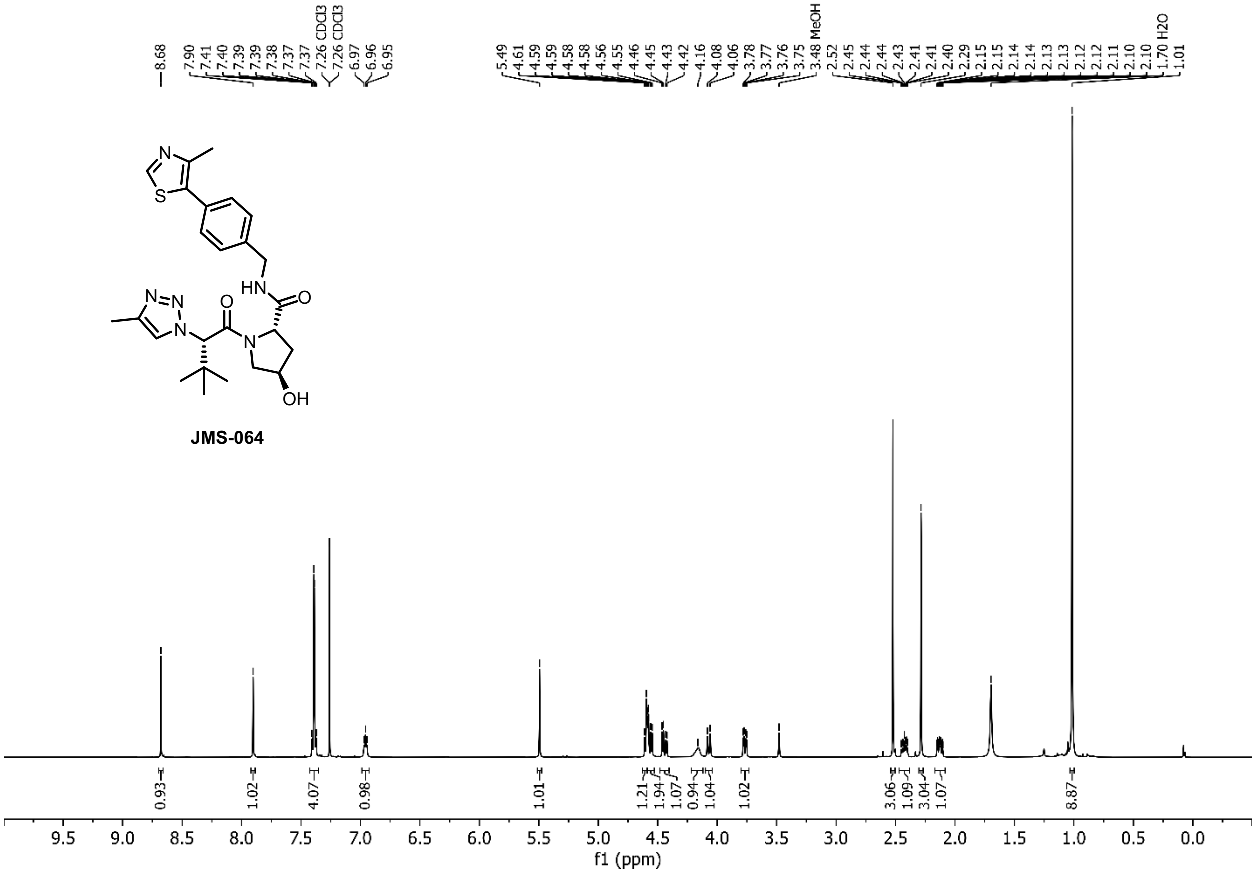


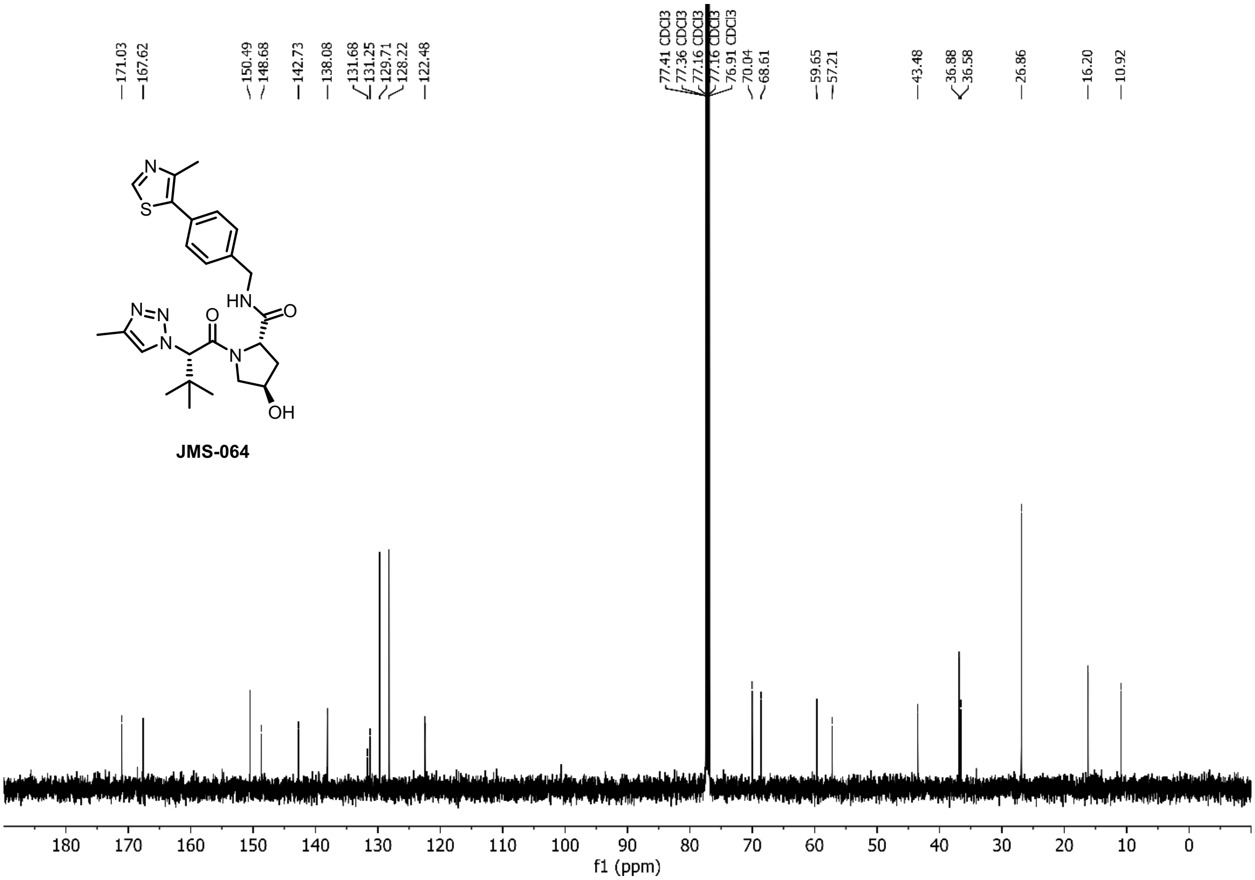

### $^{1}H$ and $^{13}C$ NMR Spectra of JMS-065

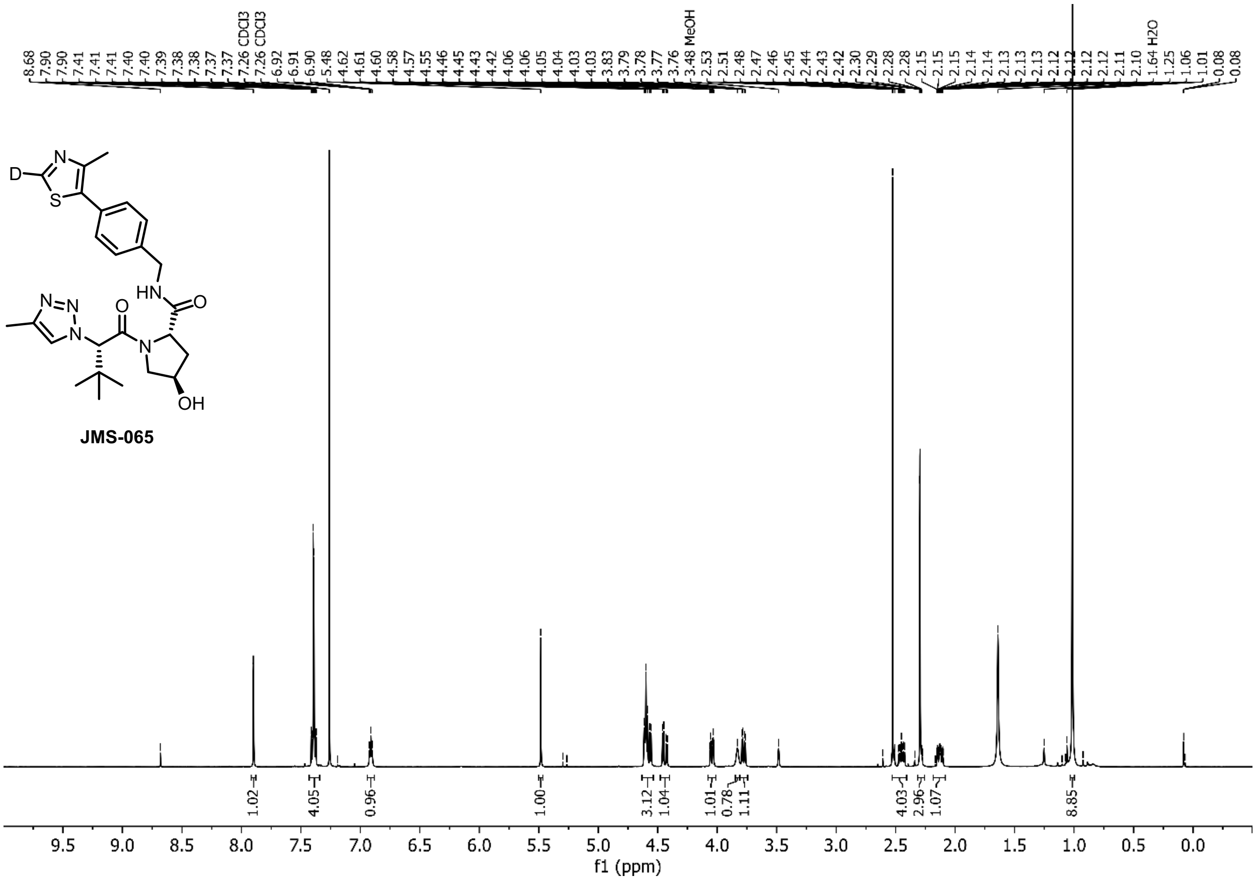


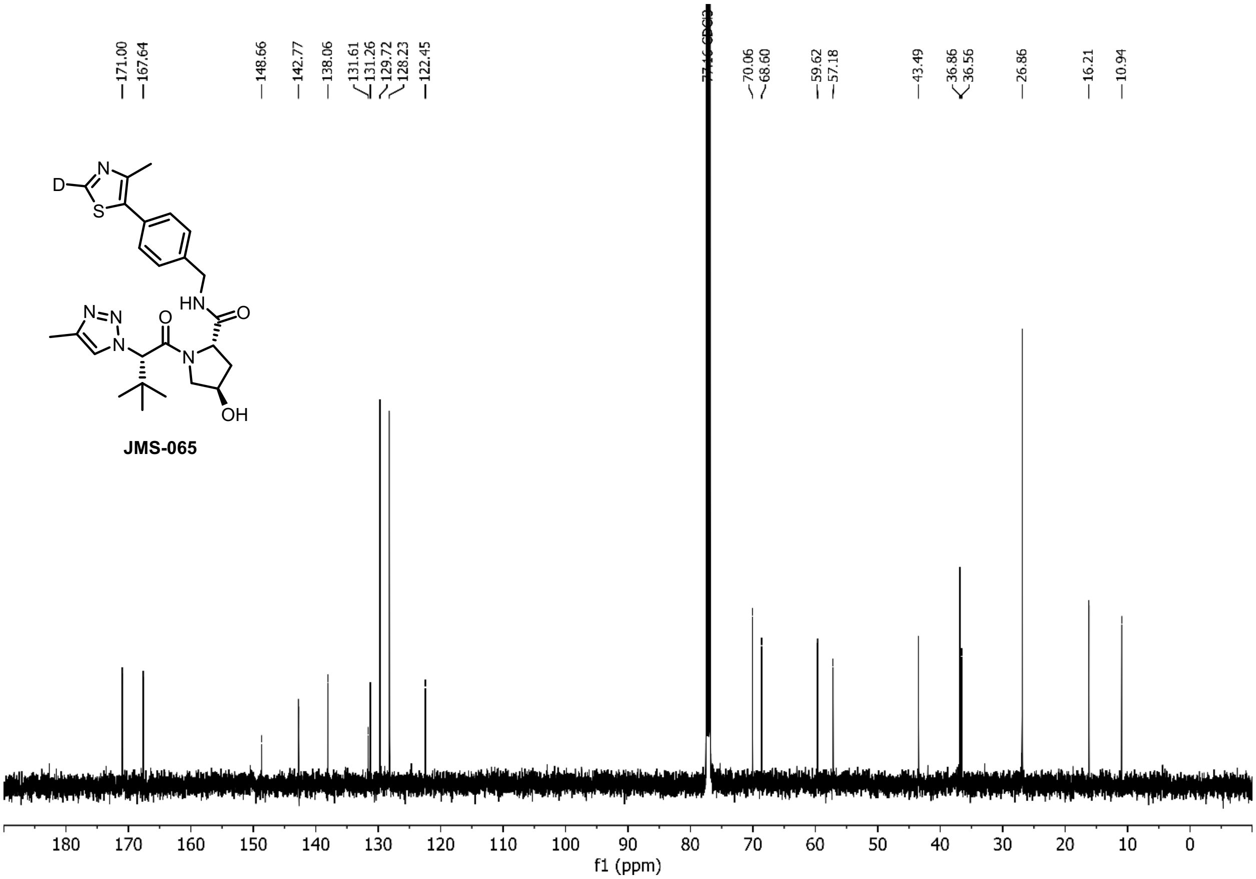

### $^{1}H$ and $^{13}C$ NMR Spectra of JMS-067

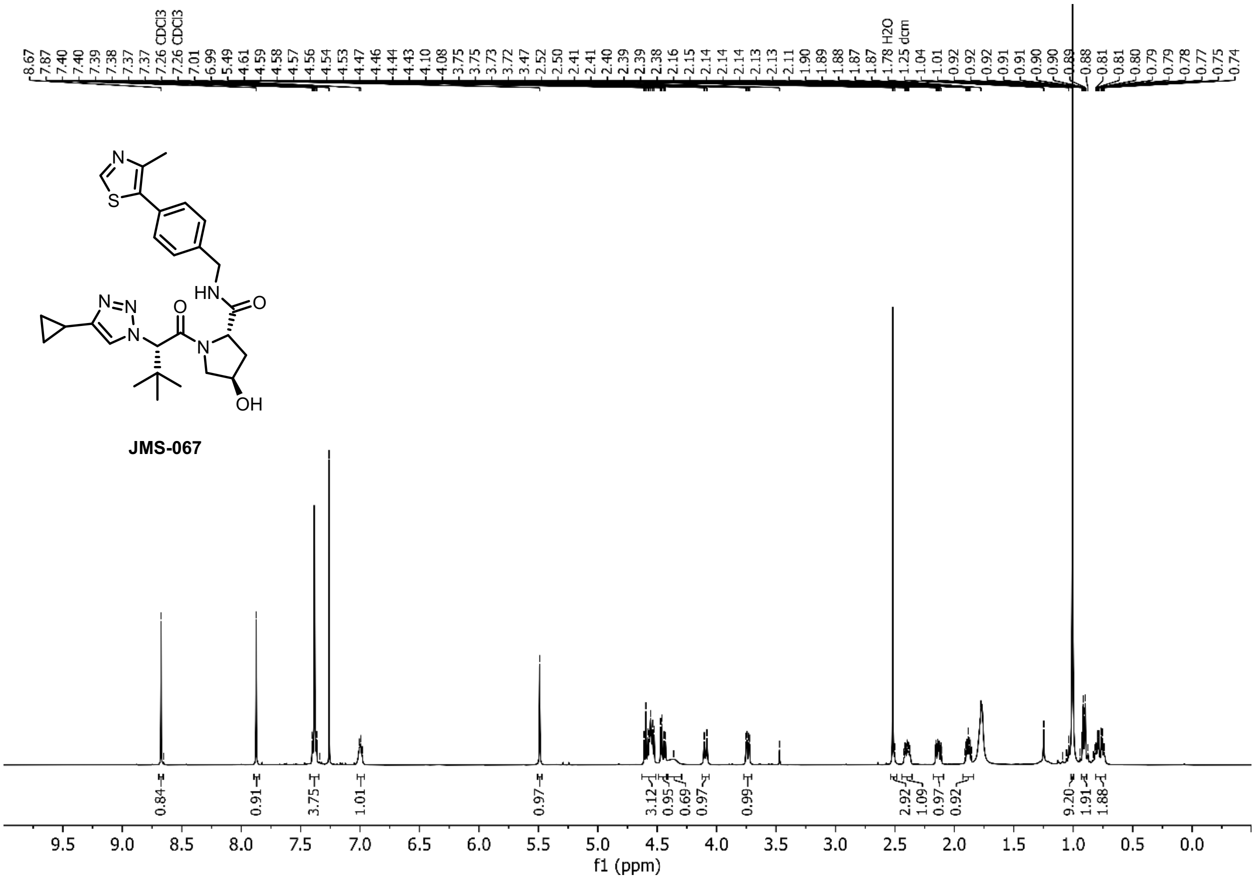



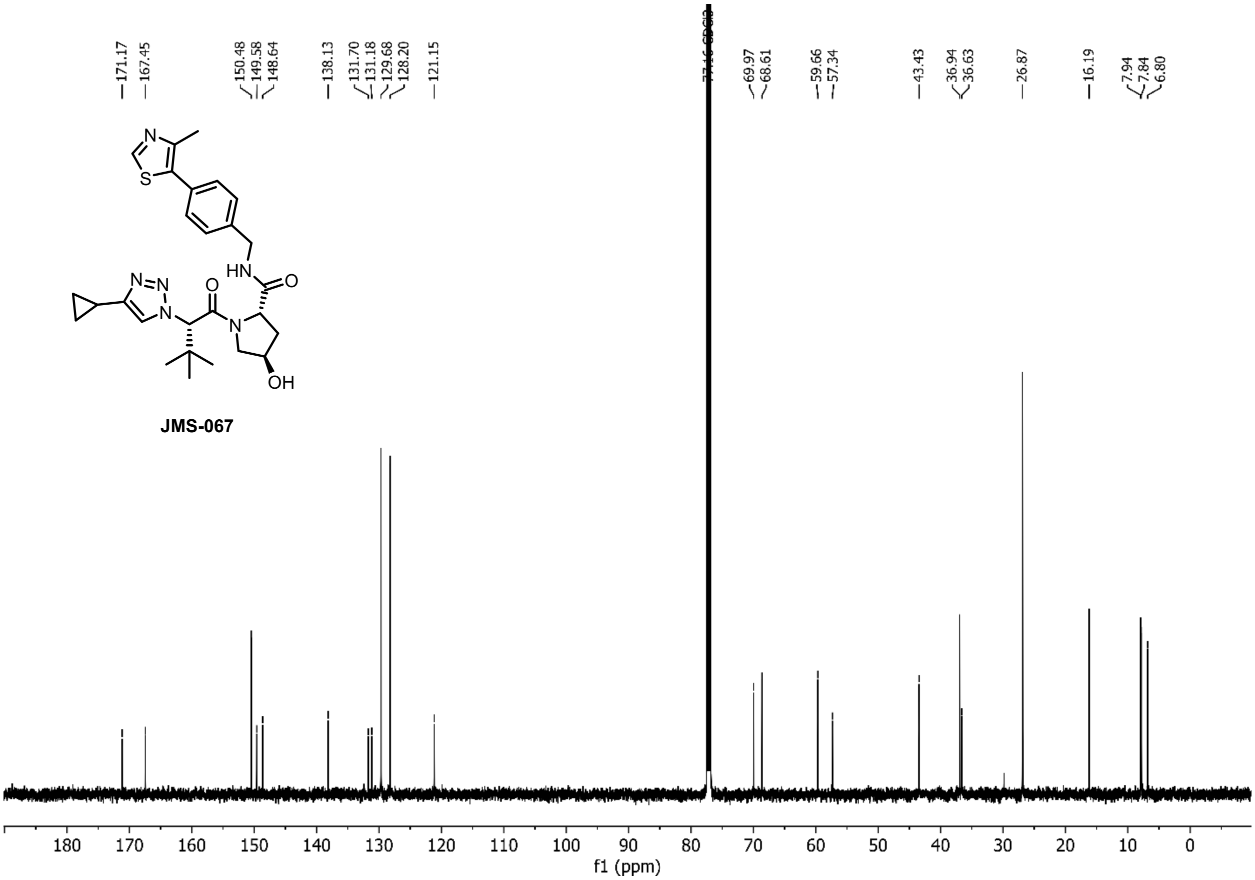

### $^{1}H$ and $^{13}C$ NMR Spectra of JMS-070

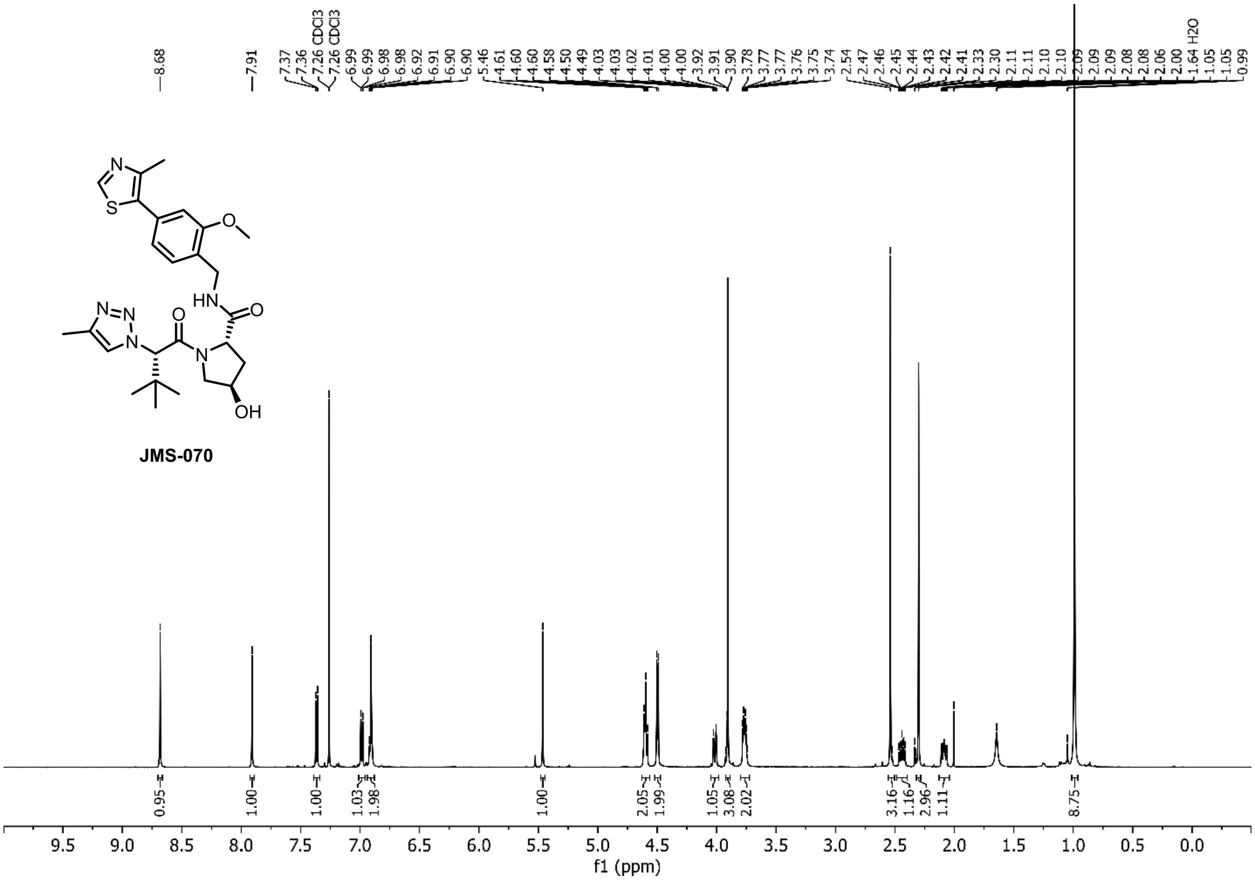


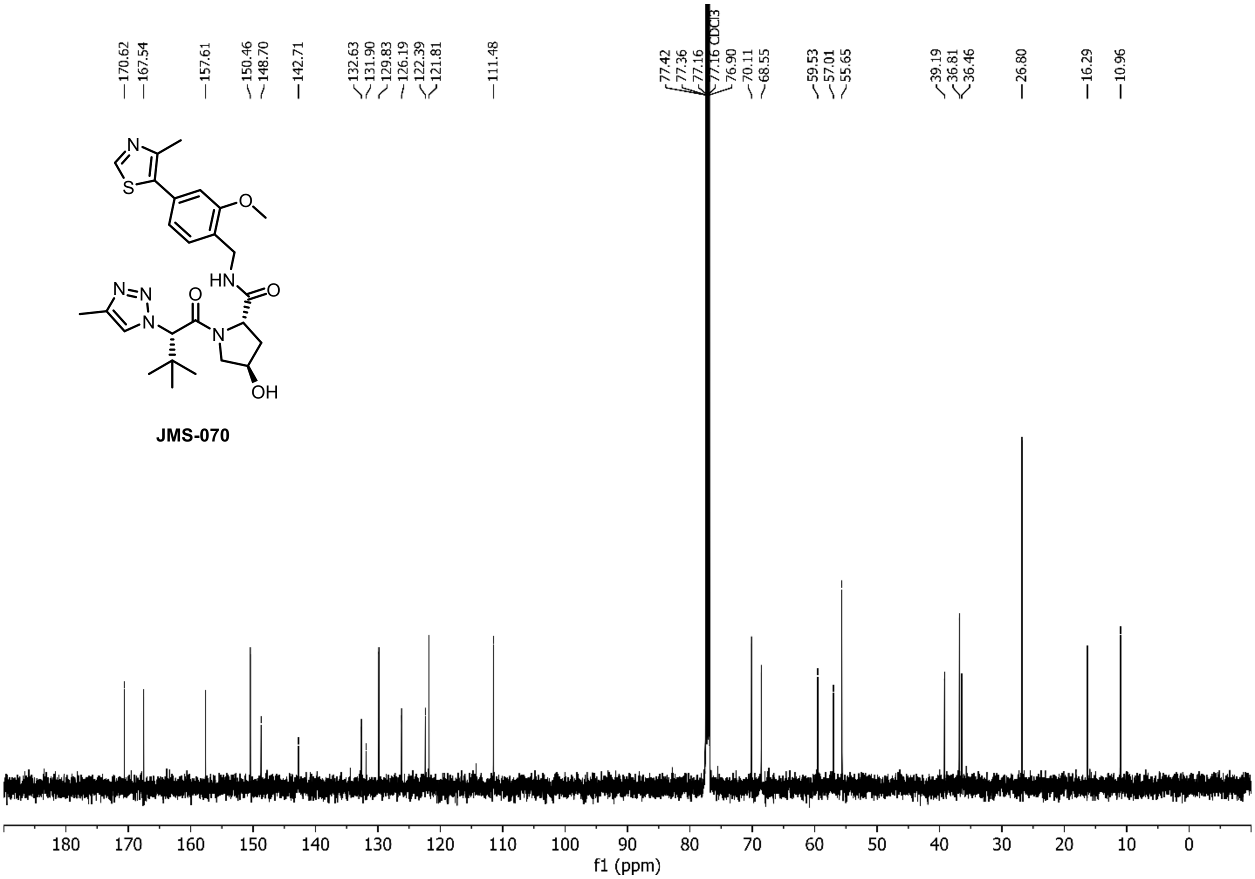

### $^{1}H$ and $^{13}C$ NMR Spectra of JMS-075

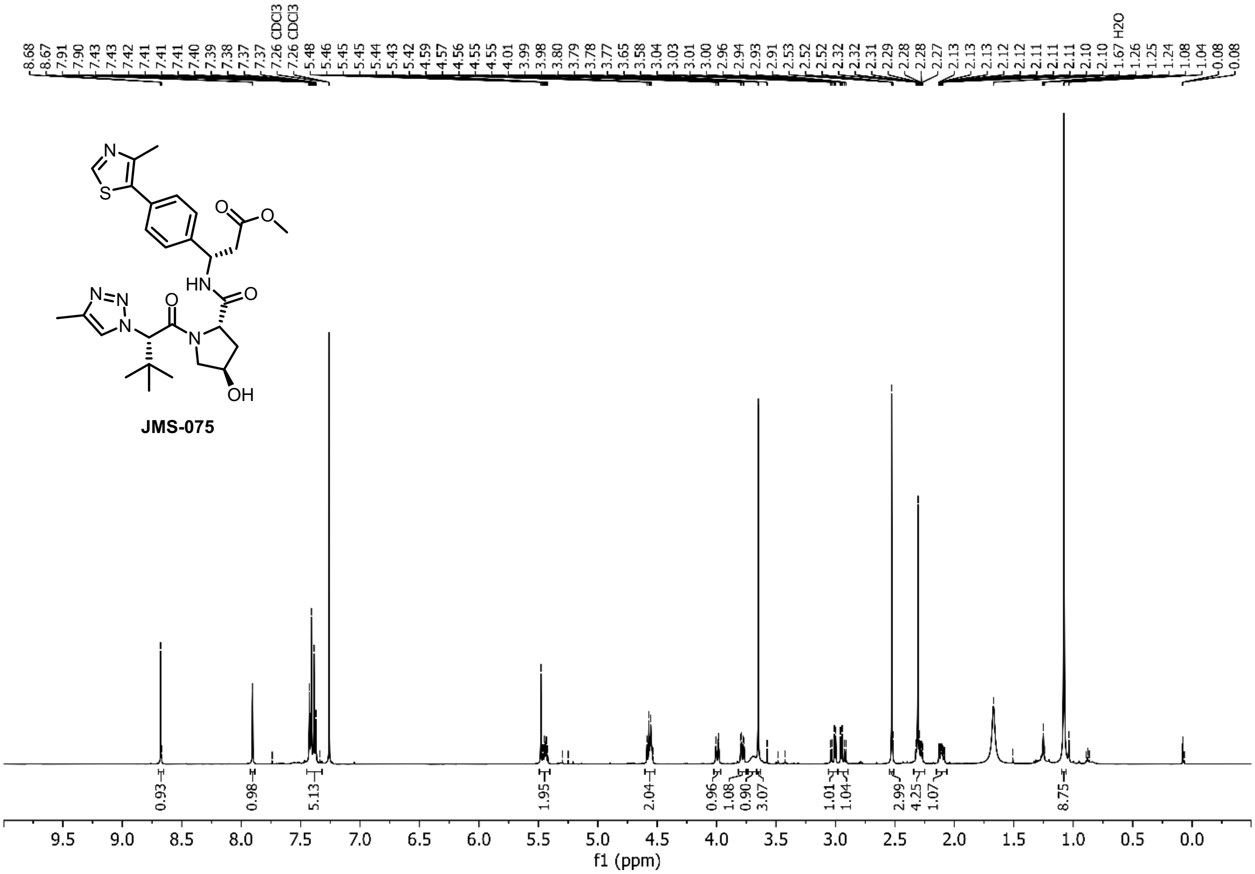


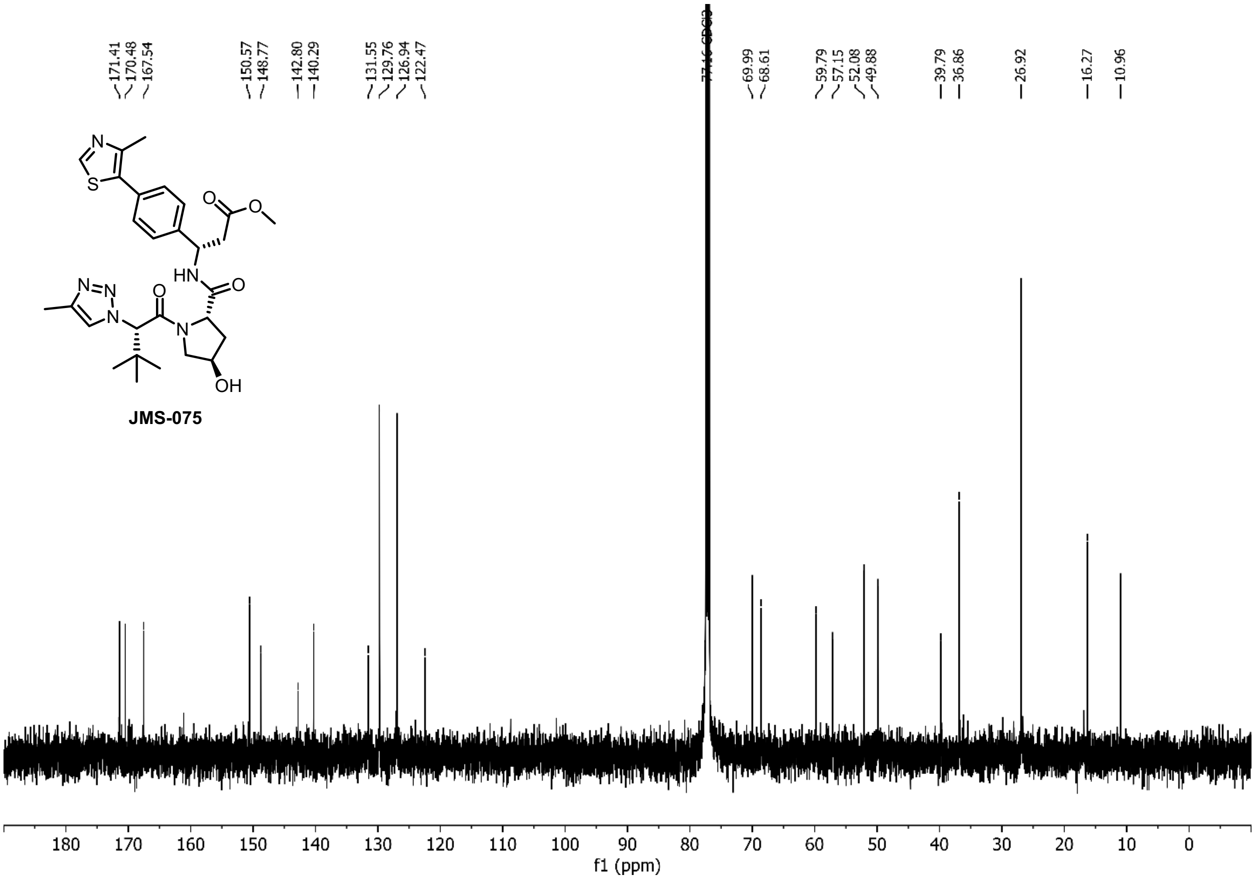

### $^{1}H$ and $^{13}C$ NMR Spectra of JMS-076

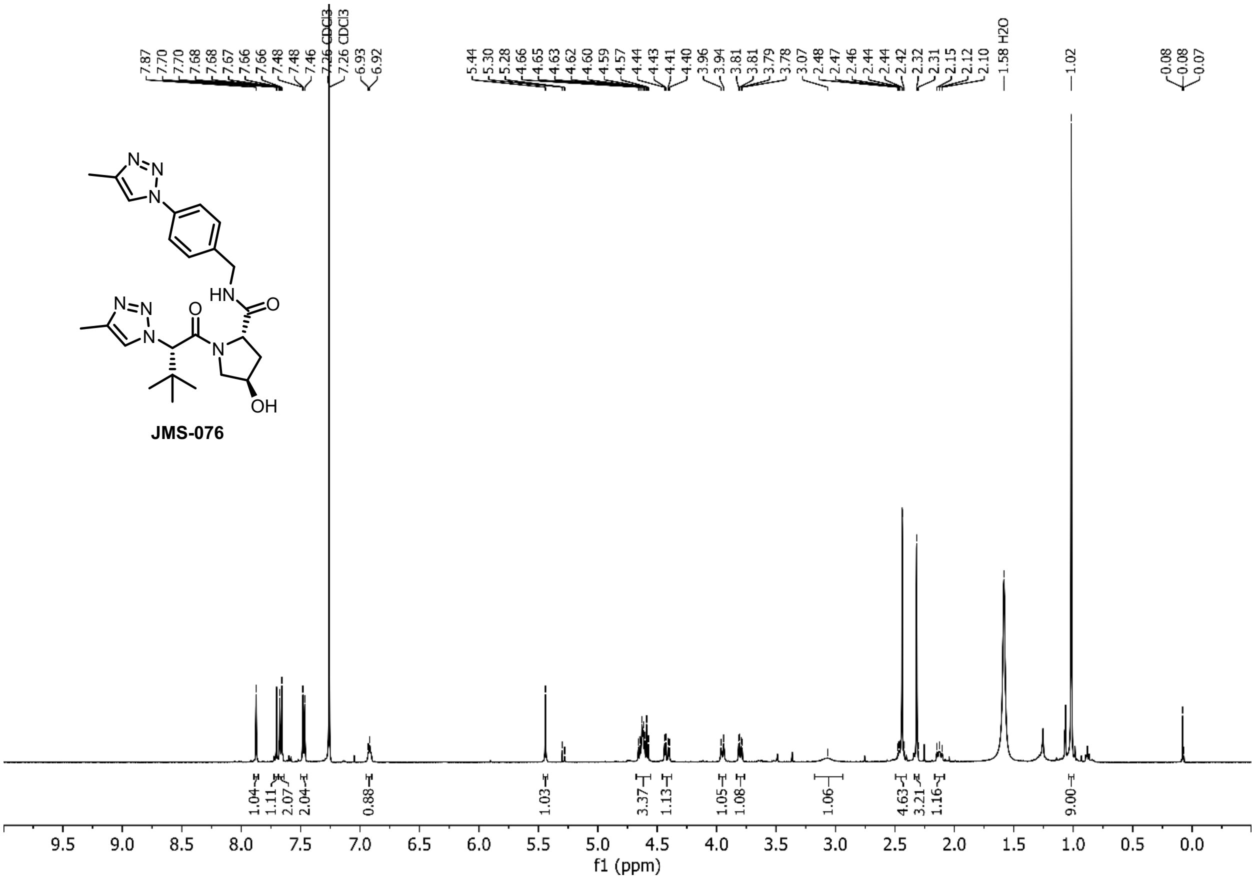


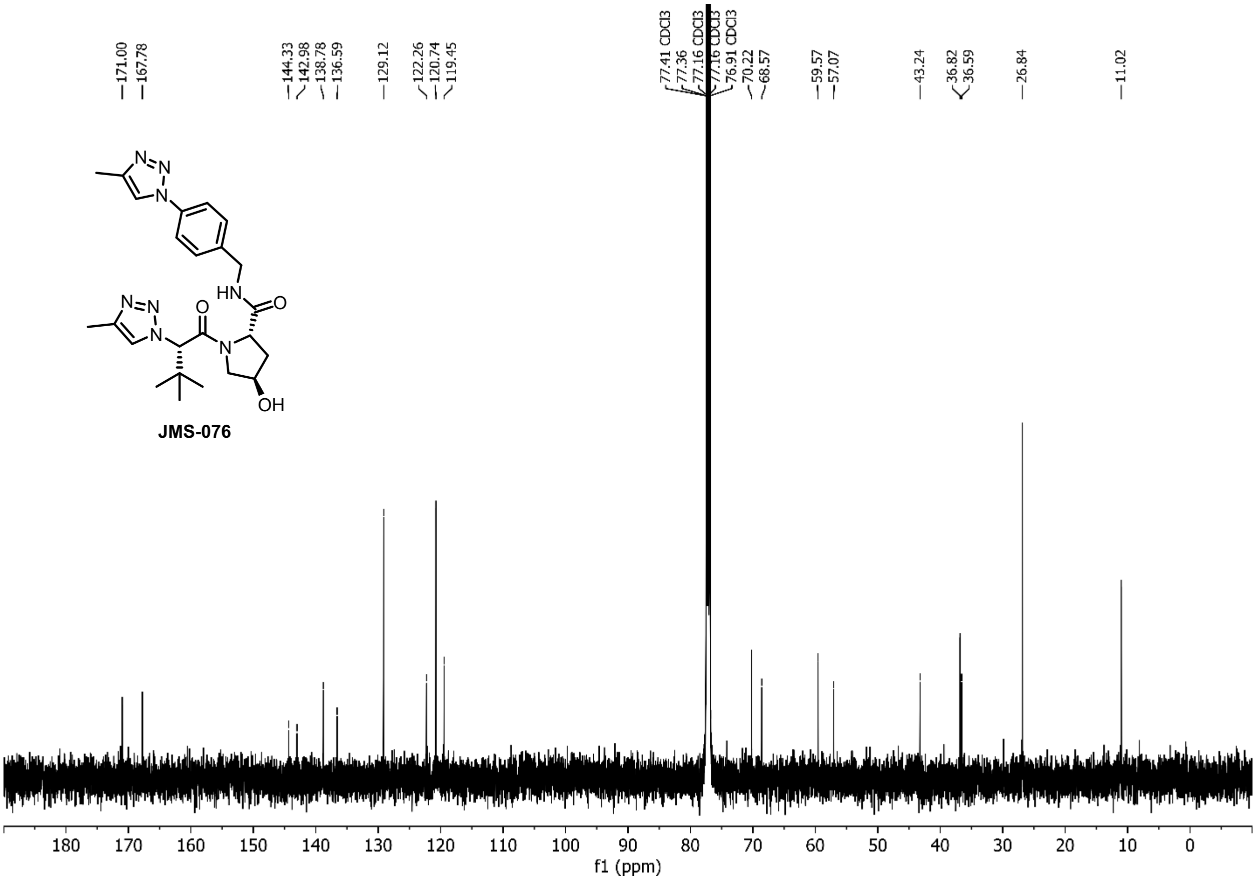

### $^{1}H$ and $^{13}C$ NMR Spectra of JMS-079

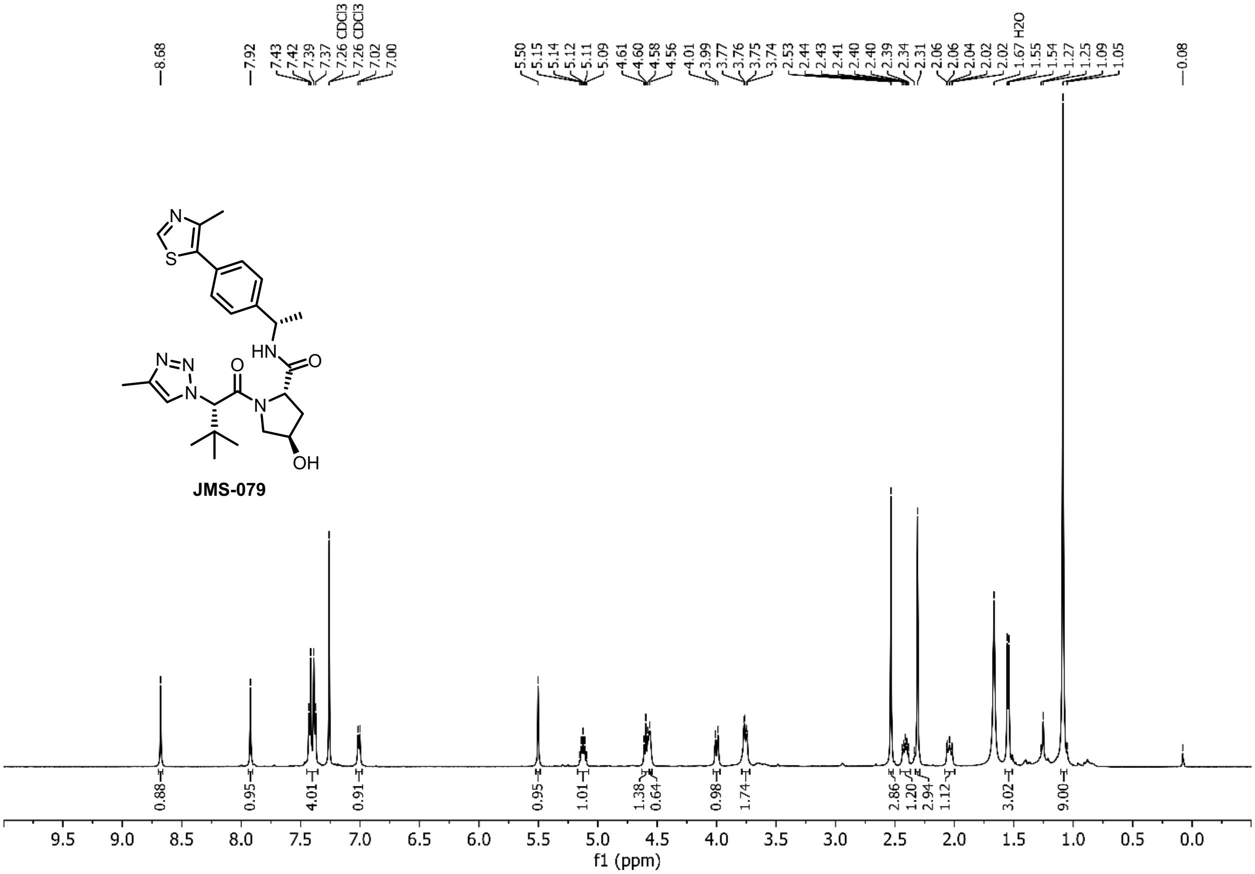


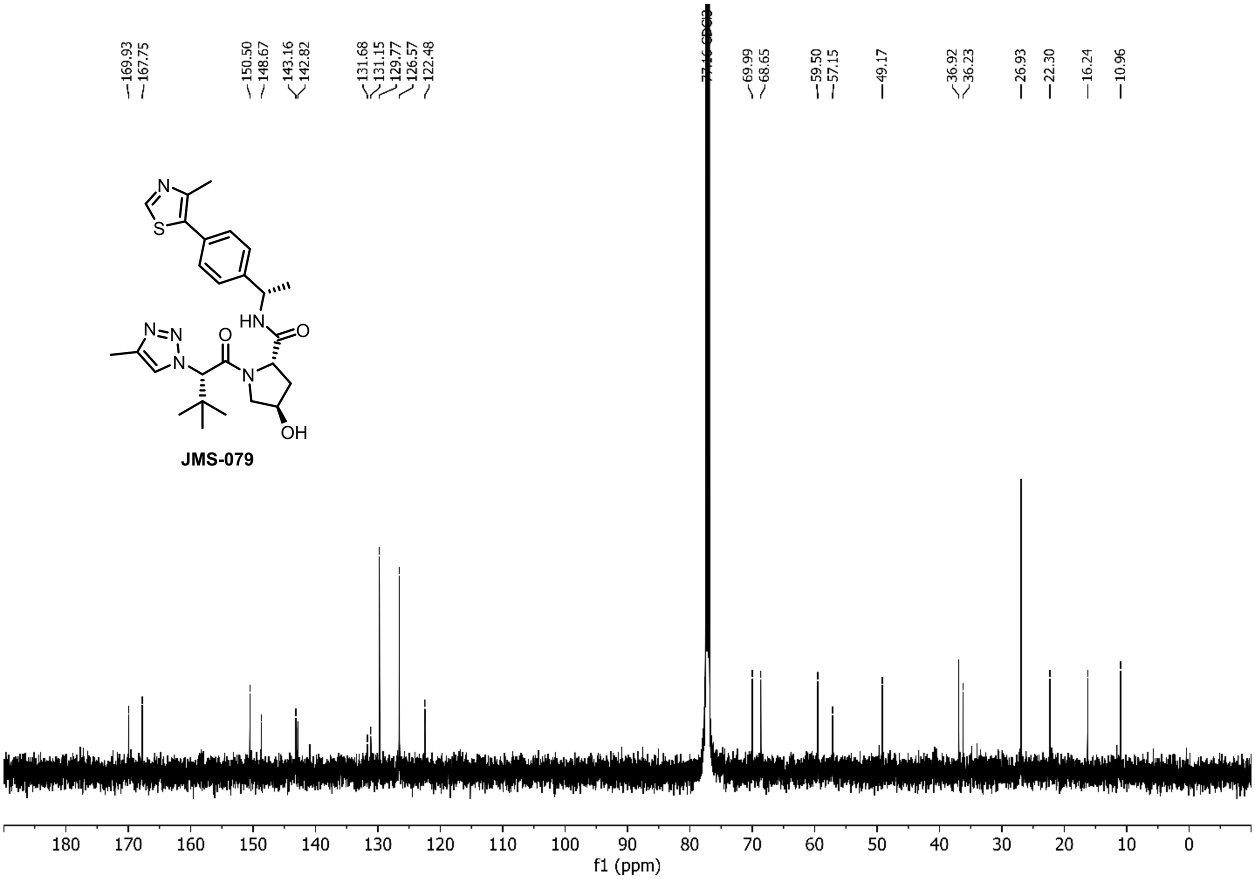

### $^{1}H$ and $^{13}C$ NMR Spectra of JMS-080

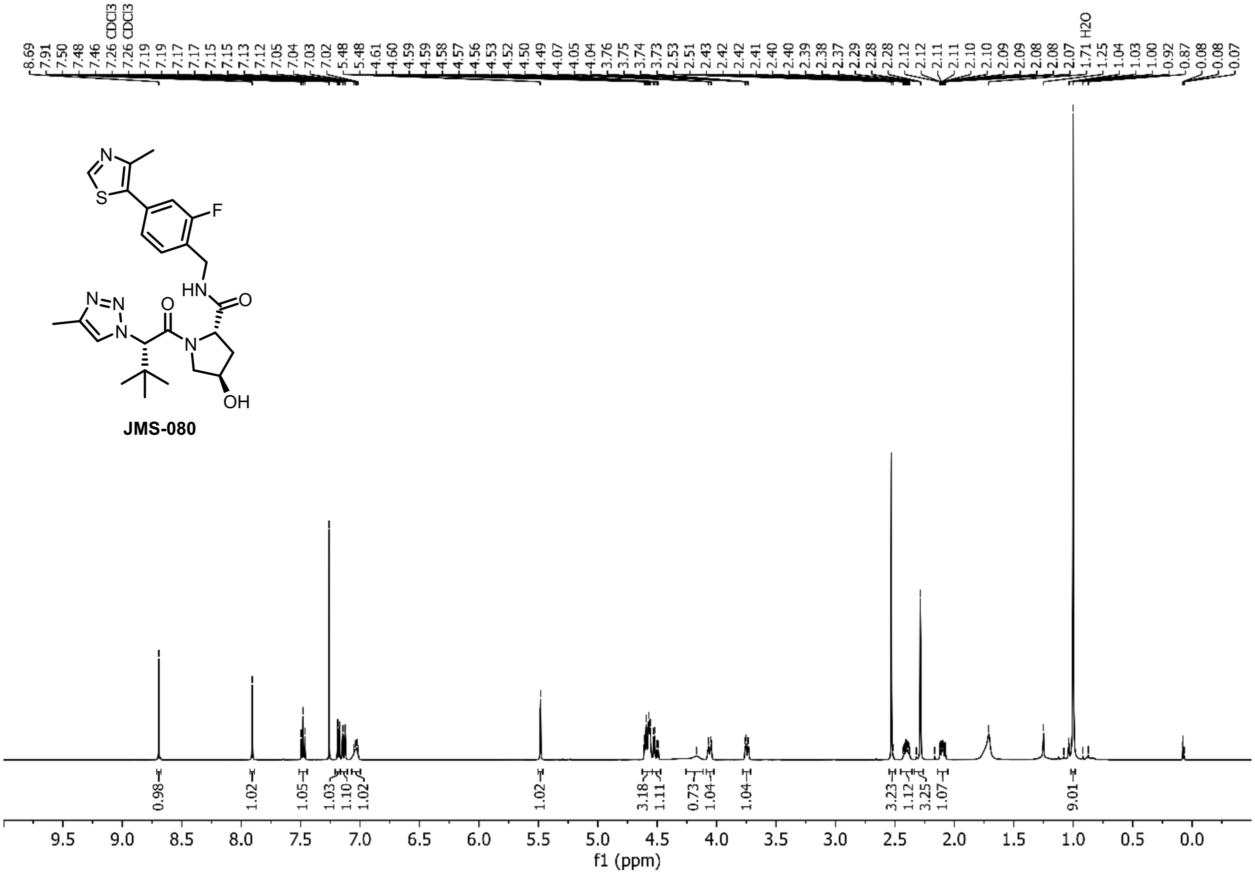


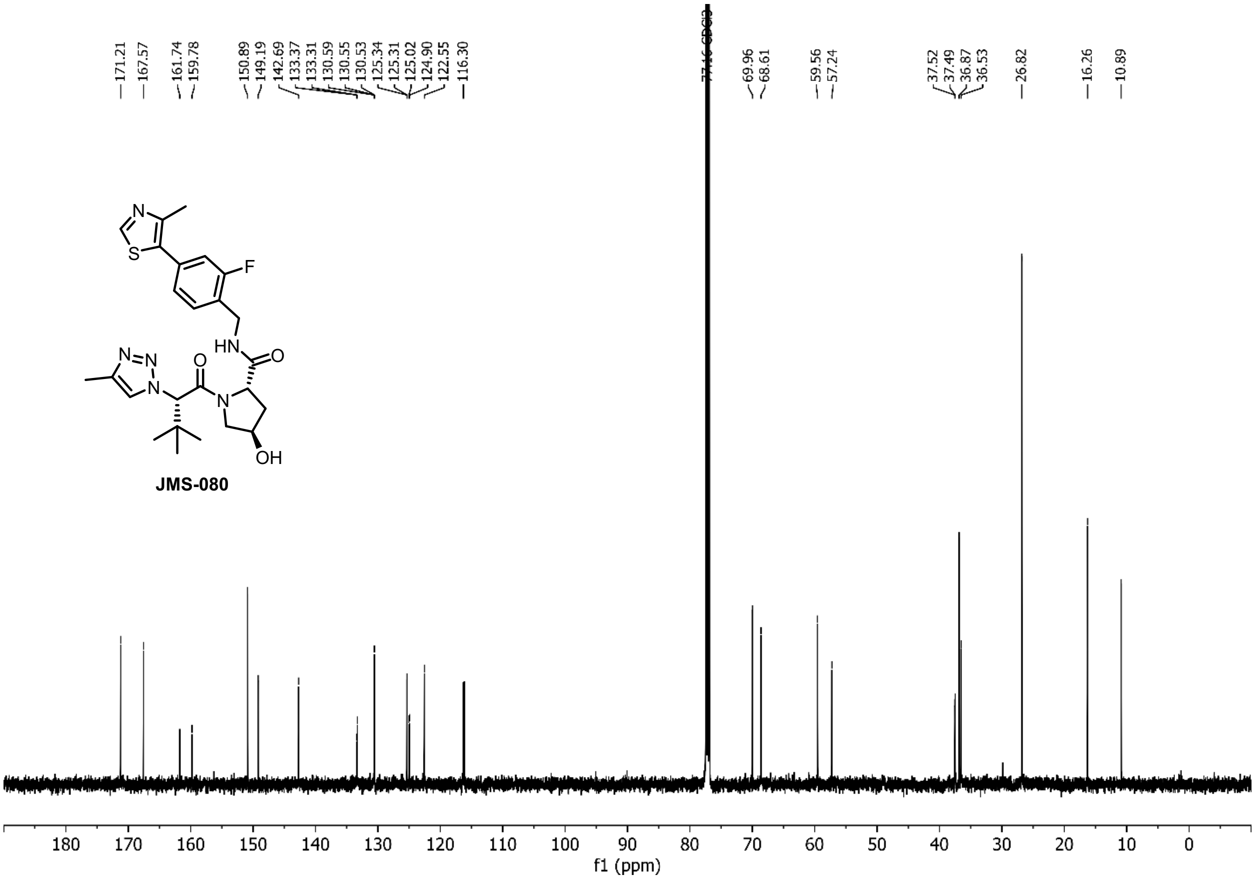

### $^{1}H$ and $^{13}C$ NMR Spectra of JMS-083

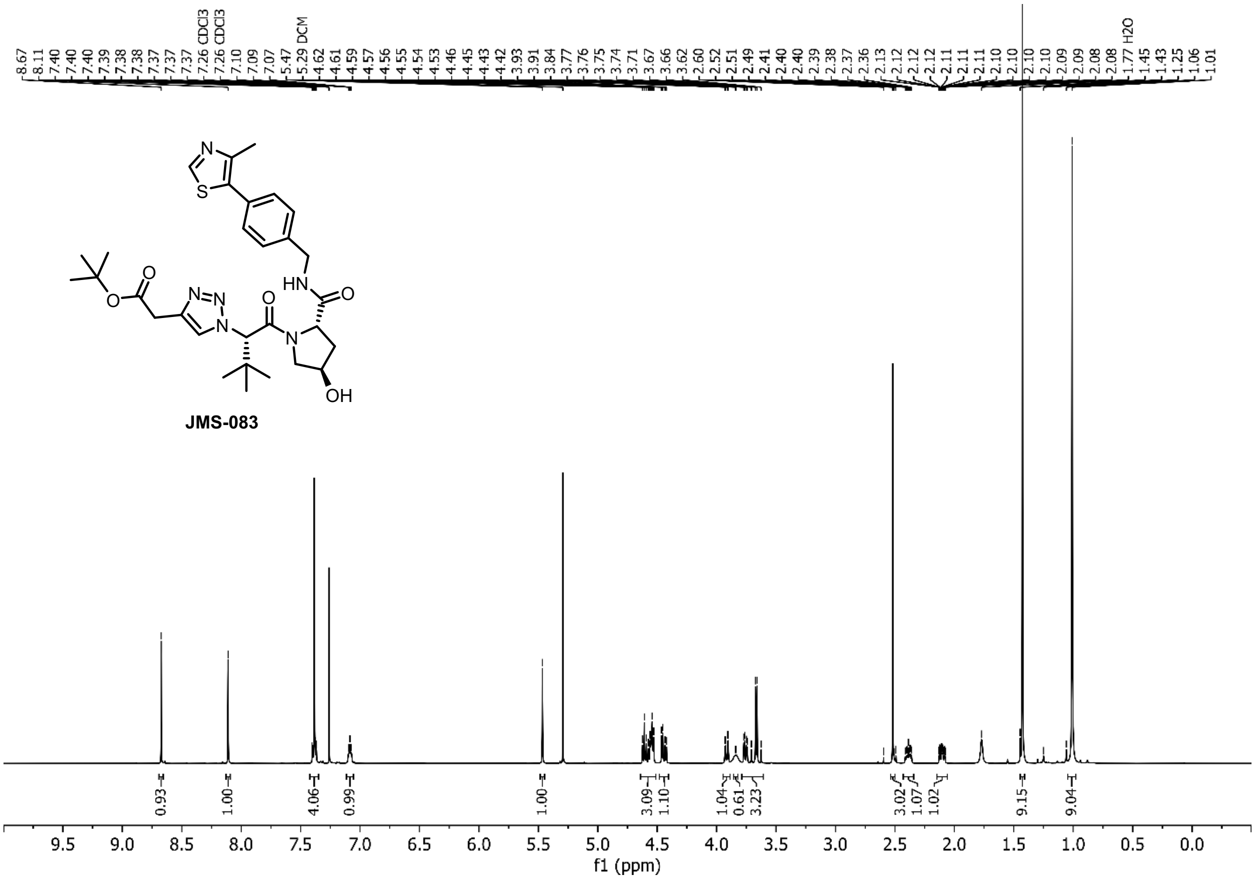


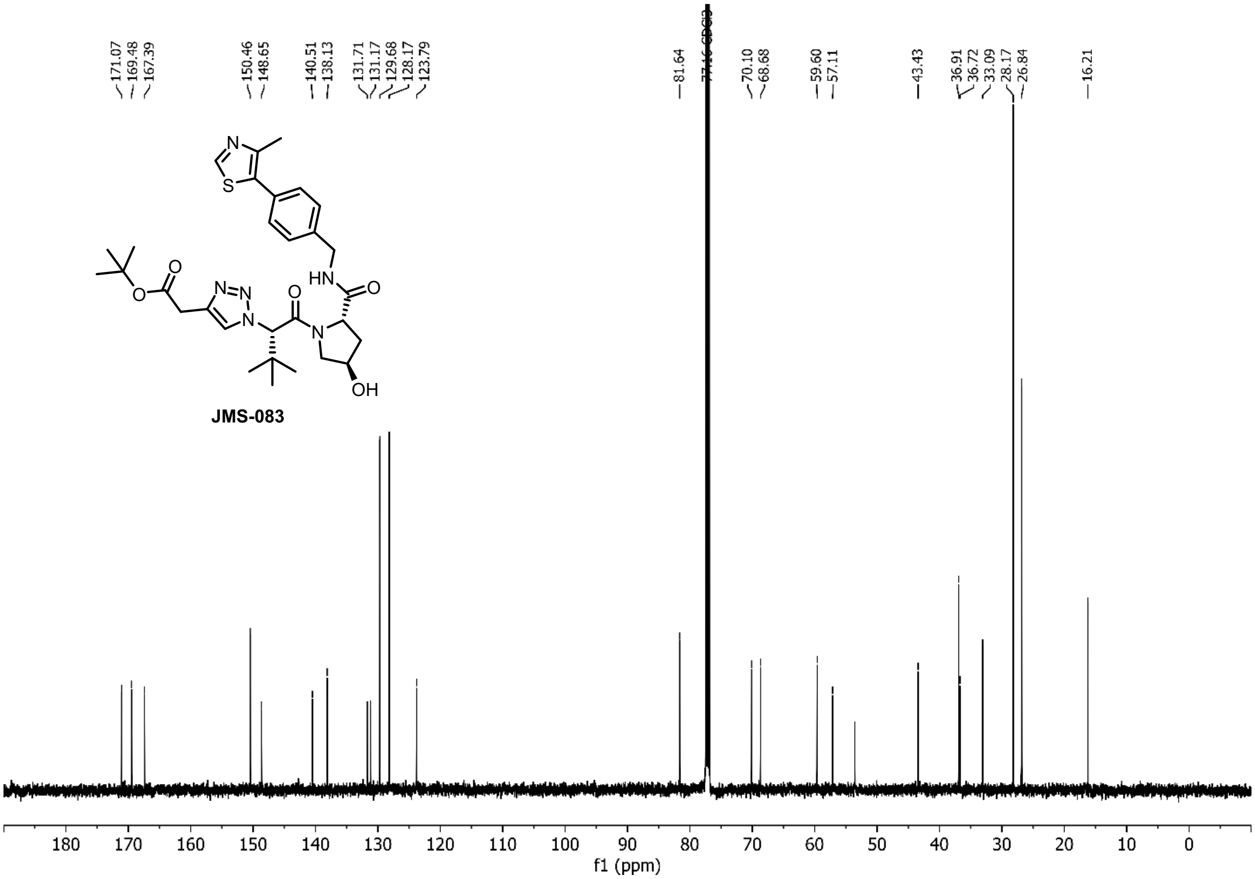

### $^{1}H$ and $^{13}C$ NMR Spectra of XL01126

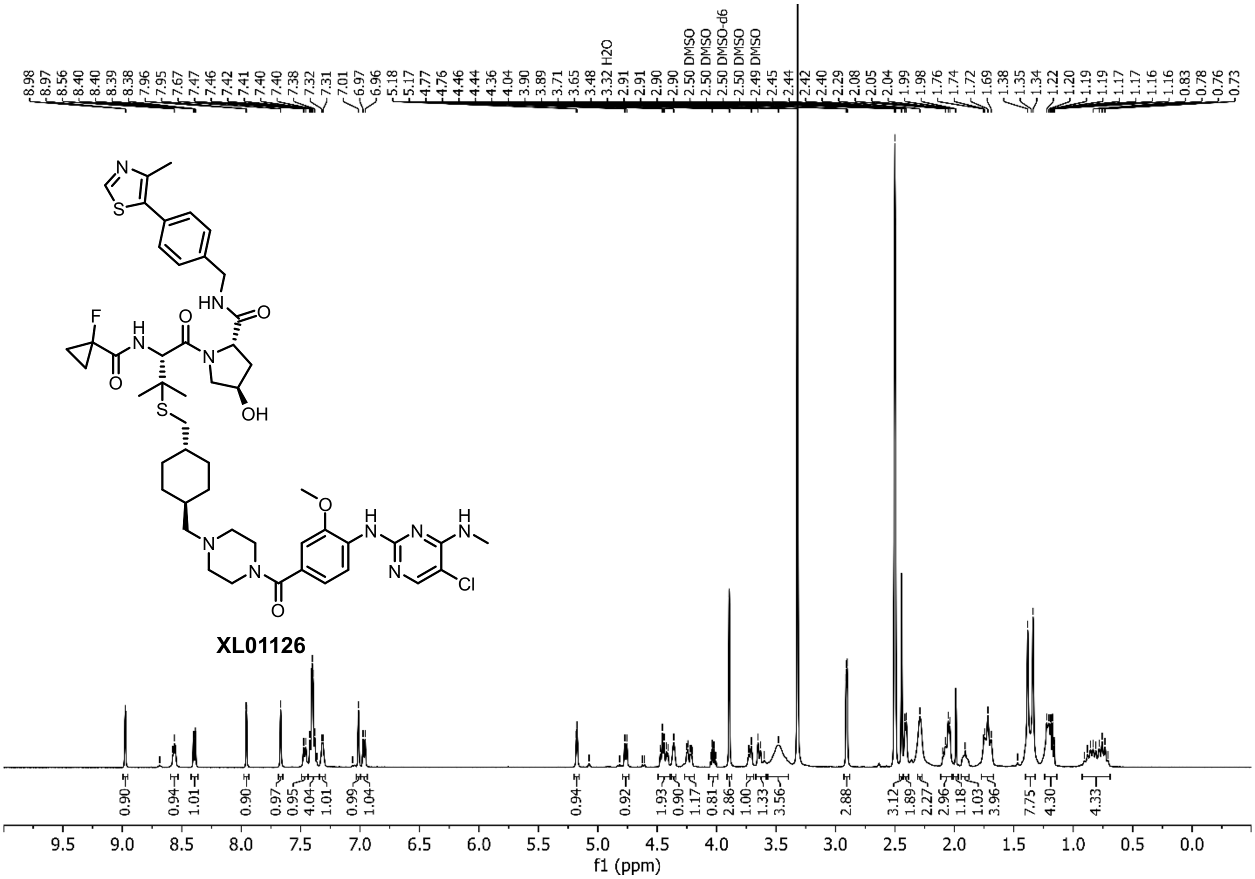

### $^{1}H$ and $^{13}C$ NMR Spectra of SKD1057

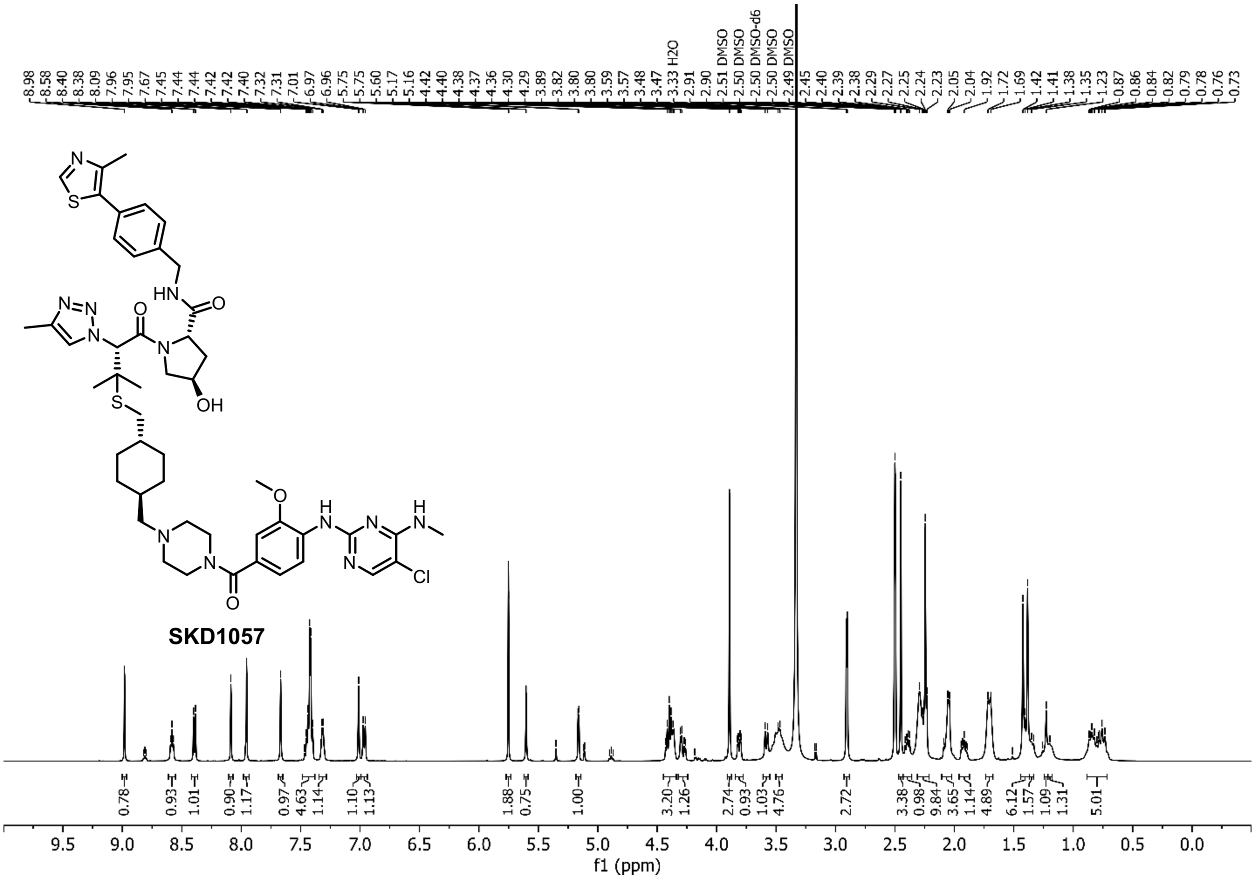


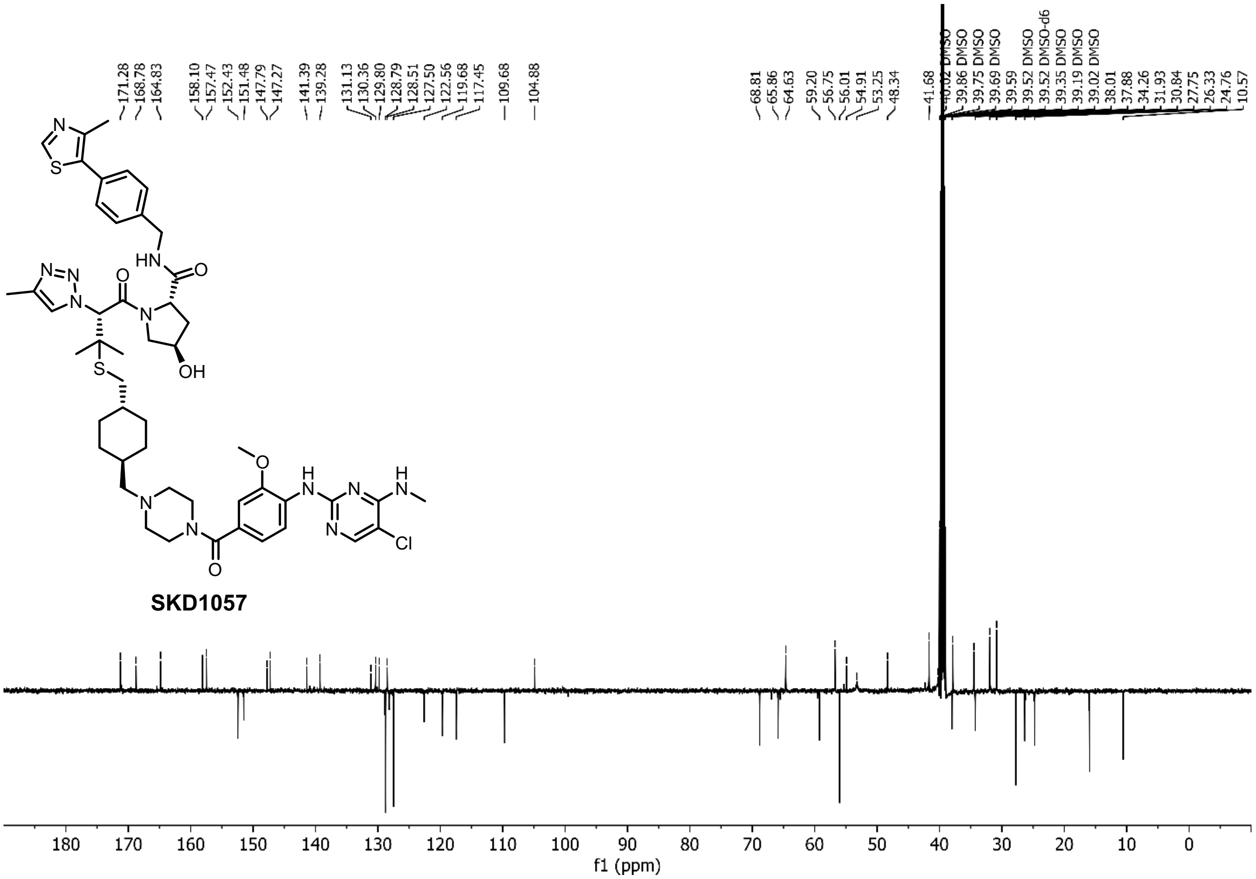
